# Structured Compression of Narrative Memory through Extractive Selection and Heterogeneous Chunking

**DOI:** 10.64898/2026.12.09.772721

**Authors:** Eden Zhu

## Abstract

Human memory of naturalistic narratives reflects how language and memory interact during real-world experiences and communications. Typically, humans do not remember narratives perfectly and omit many details when asked to recall them. However, the parts that are preserved still can communicate the original story, reflecting semantic compression in which meaning is retained while surface structure is transformed. In this study, we investigate how narrative information is transformed and compressed in human memory. We analyzed a dataset of 12 naturalistic narratives with approximately 100 written human recalls per narrative to characterize the population-level patterns of narrative memory. We first established the narrative compression phenomenon through novel geometric structures of semantic embedding space. We then investigated two sequential and bifurcating transformations associated with the observed compression patterns: extractive selection and chunking. Extractive selection characterized the content of compressed recalls, revealing preferential preservation of salient information across four linguistic scales. Chunking characterized how preserved content was organized into compact units, showing that only a subset of preserved content was chunked and the rest was recalled in the original extracted form. Among the chunked content, chunk structure varied substantially across participants, varying degrees of disagreement observed across chunk scales and different structural and semantic properties. Finally, we integrated extractive selection and chunking into a dual-tier theoretical framework that jointly captured the preferential preservation of salient content and its organization into compact chunks. Our results highlight a unified behavioral account of the structured transformations that characterize compression in human narrative memory and provide a foundation for future investigations of its neural and cognitive mechanisms.

## Introduction

In daily life, humans remember experiences, conversations, and events in structured and meaningful contexts. Studies with isolated components of language, such as word lists, enable studying of specific memory processes ***(Ebbinghaus, 1913; A. Baddeley et al., 2015)*** but cannot capture how language operates in the real world. Recent work has therefore shifted toward naturalistic stimuli, with materials preserving coherence across characters, events, and temporal structure in everyday discourse ***(Yarkoni et al., 2008)***. The naturalistic paradigms engage multiple cognitive systems simultaneously, including memory, attention, social cognition, and other mental processes, thereby providing an opportunity to study memory of narratives. Although narrative tasks do not fully capture the multimodal and first-person experiential dimensions of episodic memory ***(Durocher et al., 2026)***, they provide a controlled experimental model for understanding fundamental processes of how humans memorize complex experiences.

A robust finding in studies of naturalistic memory is that humans tend to compress narratives during recall, a phenomenon first observed in early psychological work by ***Bartlett (1932)*** and ***Gomulicki (1956)***. In this study, we sought to understand the phenomenon of narrative memory compression by addressing a central question: how does human memory compress narratives into fewer representational units while preserving their essential meaning? The previous study quantified the memory compression behavior by text annotation and comparisons ***(Gomulicki, 1956)***, but a consistent quantification of compression remains insufficient. Therefore, we first aimed to quantitatively characterize narrative memory compression and identify its general patterns before investigating what may explain this phenomenon.

Recent studies in behavioral ***(Lee & Chen, 2022; Georgiou et al., 2025)***, neural ***(Lee & Chen, 2022)***, and computational studies ***(Frank et al., 2003; Nagy et al., 2020)*** can potentially explain the narrative compression phenomenon. ***Lee and Chen (2022)*** show that event centrality is associated with higher recall probability and stronger hippocampal activation during memory encoding and retrieval. Similarly, ***Georgiou et al. (2025)*** show that central clauses of higher semantic similarity with the whole narrative reliably correlates with recall probability. These findings suggest that narrative recall involves structured transformations and compression that preferentially preserve salient information rather than reproducing experience verbatim.

A separate line of research has investigated chunking as a cognitive process underlying the organization and compression of naturalistic information in human memory. Early work by ***Miller (1956)*** demonstrated that grouping individual items into meaningful chunks can effectively expand working memory capacity beyond its nominal limit ***(Cowan, 1999)***. Subsequent research on expert cognition further shows that chunking enables superior recall and task performance in experts compared with novices ***(Reitman, 1976; Burns & Ward, 1978; McKeithen et al., 1981)***. Empirical evidence shows that these chunks of knowledge or memory are arranged in a hierarchical structure ***(Mandler & Johnson, 1977)***, with recent work proposing a tree-structure hierarchical organization of chunks in human narrative memory ***(Zhong et al., 2025)*** that can recover the statistical properties of human recalls. These findings suggest that hierarchical chunking may contribute to the organization of narrative representations to a more compact form in memory.

The previous work of centrality-based selection ***(Lee & Chen, 2022; Georgiou et al., 2025)*** and hierarchical chunking ***(Zhong et al., 2025)*** capture distinct aspects of how narrative compression happens, but their joint contributions remain unclear. Selecting salient content explains what is retained, but does not fully capture the extent of compression observed in recalls. The chunking model ***(Zhong et al., 2025)*** provides a coarse-grained and abstract account of narrative organization in memory, but does not specify how individual narrative clauses are organized into chunks or the fine-grained patterns of narrative element omissions. Together, these limitations leave open the question of how human narrative memory preserves essential meaning using fewer representational units in recalls.

Our study addresses this gap by further investigating extractive selection and chunking as distinct transformations that explain narrative compression. We propose there might be more salient elements preserved in human memory. Narratives are coherent linguistic structures that require linguistic knowledge for comprehension ***(Kintsch & van Dijk, 1978)*** and human language is known to be organized hierarchically, with meaningful regularities emerging from individual words, grammatical relations within clauses, and pragmatic relations across clauses to provide context ***(Patel, 2008; Huth et al., 2016)***. Therefore, we investigate whether compression in narrative memory occurs through the extractive preservation of certain linguistically salient structures across multiple linguistic scales (***Figure 1E***).

**Figure 1:**
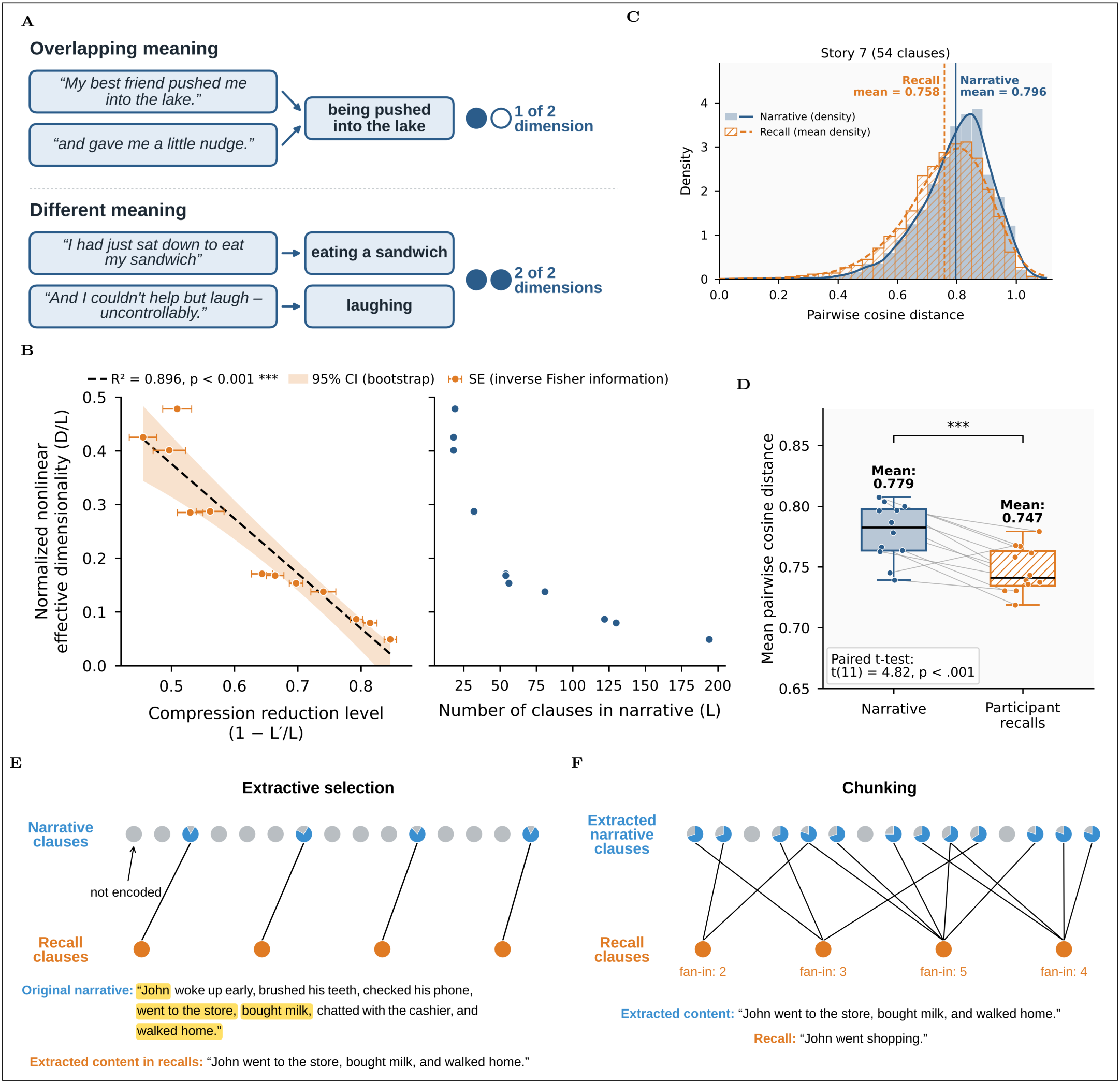
Establish the compression phenomenon that can explained by hypothesized complementary transformations of extractive selection and chunking in narrative memory. **(A)** An example illustrates the meaning of effective dimensionality among semantic embeddings: the number of independent directions needed to describe the full semantic representations of a narrative. The dimensionality value can be a fractional number, not necessary an integer. **(B)** Normalized effective dimensionality (D/L), as the proportion of independent semantic directions (D) over all clauses of a narrative (L), was strongly correlated with the compression level in participant recalls (1 - L’/L), where L’ is the mean number of clauses in recalls. The linear relation was not observed between dimensionality and narrative L, which instead followed a power law. **(C)** An example from Narrative 7 showing the distribution of semantic distances between all unique pairs of clauses in the original narrative (blue) and the mean recalls across participants (orange). Compared with the original narrative, participant recalls contained a higher proportion of clause pairs with similar meanings (smaller semantic distances), suggesting that recalled information was more semantically concentrated. **(D)** Mean semantic distance in recalls was smaller than that of the narrative. **(E)** A model showing that extractive compression selects certain narrative elements to preserve in memory and discards others, which can produce a shorter and semantically more compact recall. We examined in this study whether narrative compression originates from certain clauses and their constitutes memorized (blue parts) and other content discarded (grey parts). The example text illustrates how extractive selection retains certain clauses from the original narrative to produce a recall that preserves its key meaning. **(F)** A model showing that chunking can sequentially group the extracted narrative clauses into a single recall clause, which was hypothesized to further compress the narratives in this study. The example text illustrates how chunking further compresses the content retained by the extractive selection model while preserving the key meaning of the original narrative.

***Zhong et al. (2025)*** suggest that chunking could be a structure supporting narrative compression, but this finding requires further neural mechanism investigations in experiments. Moreover, the studies have not directly characterized the chunks from narrative recalls, but provide a holistic chunking on all the retained narrative clauses as indistinguishable units. Therefore, from human recall behavior datasets, we characterized chunks ***(Chiang & Rich, 2026)*** and identified their proportions in human recall clauses to explicitly show their contributions to narrative compression (***Figure 1F***). Additionally, the hierarchical chunking model provides a statistical account of narrative organization ***(Zhong et al., 2025)***, but the random branching process does not provide an account of any principles of chunk formation. We therefore investigated whether chunk formation follows shared principles across participants, but found substantial heterogeneity in chunks containing similar narrative content. We subsequently examined the extent of this heterogeneity at different scales of chunk organization and with different narrative lengths to provide a more comprehensive account of chunks in narrative memory.

Finally, we integrated the two transformations together into a unified theory to explain the structure of compression in narrative memory, with empirical parameters identified in the human behavioral dataset. We therefore provide a foundation for further insights into human narrative memory, which can be converted to a cognition-inspired computational model to test hypotheses about the cognitive computations ***(A. D. Baddeley & Hitch, 1974; A. D. Baddeley, 2000; Brainerd & Reyna, 2002; Chien & Honey, 2020)***. This study also offers a broader implication for potential applications in the development of clinical markers to support memory rehabilitation ***(Peretz, 1989; Speer et al., 2007; Zacks & Swallow, 2007)***.

Our study is organized into four parts. First, we characterize the phenomenon of narrative memory compression, establishing the central question that motivates our investigation. Second, we examine extractive selection as one transformation that may contribute to narrative compression. Third, we investigate chunking as another transformation underlying this phenomenon. Finally, we integrate these two transformations into a sequential and bifurcating dual-tier framework to empirically illustrate how they contribute complementarily to human narrative memory behaviors.

## Methods

### Dataset

The 12 oral narratives analyzed in the study were sourced from ***Labov (2013)*** on oral narratives of life experiences, and share similar genres, styles, and relatively linear structures. The participants’ recall dataset was collected by ***Georgiou et al. (2025)***, with approximately 100 participants per narrative, 1142 participants in total and each participant recalling only one narrative from the dataset (***Appendix 1; Supplementary Materials 4***). The narrative length ranged from 18 to 194 linguistic clauses (***Appendix 3.1***), extending beyond the length range over which variations in memory compression were previously observed ***(Gomulicki, 1956)***. During the experiment conducted online through Prolific, participants were instructed to read one narrative as a scrolling marquee on a website and were required to recall the story in writing immediately afterwards with as much details as they could. False memories were relatively infrequent in the dataset, with false memory rates generally in the very low single-digit percentages for most participants and across narratives on average.

### Population-Level Estimation and Statistical Precision

The primary measures in this study were defined at the population-average behavior level. Approximately 100 participants per narrative provide relatively precise estimates of each narrative’s population-average recall behavior ***(Cochran, 1977)***, with the standard error (SE) estimated with the inverse Fisher information, assuming population behaviors are independent and follow a Gaussian distribution ***(Rao, 1945)***:

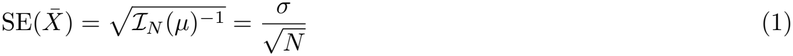

where *SE* is the standard error of estimating the mean value of a measurement *X̅* from the independent observation of *N* participants. *I_N_* is the total Fisher information ***(Dayan & Abbott, 2001)*** about the population mean *µ* from *N* independent participants’ recalls, and *σ* denotes the standard deviation of the measurement across *N* participants. Due to substantial inter-participant variability in the dataset ***(Georgiou et al., 2025)***, we focused our major statistical comparisons on the population-level patterns of memory behavior rather than within-group individual differences.

### Language Model-Based Representation and Analysis

We represented narrative and recall text with vector embeddings derived from a pretrained transformer-based semantic sentence-embedding model that facilitate quantitative analysis on the behavior dataset ***(Reimers & Gurevych, 2019)***. In this study, narratives and recalls were segmented into linguistic clauses ***(Georgiou et al., 2025, Appendix 3.1)***, and each clause was embedded using the “all-MiniLM-L6-v2” model ***(Wang et al., 2020)***. This representation enables measurement of semantic matching, clustering, and geometric structure of both narrative and recall data, providing the foundation for analyses of memory compression in this study. The selected MiniLM-based sentence-embedding model provides a good efficiency–performance tradeoff, enabling scalable analysis across narratives and participant recalls while maintaining high-quality semantic representations ***(Reimers & Gurevych, 2019; Wang et al., 2020)***. Additionally, we employed a GPT API-based, prompt-guided annotation method, using carefully designed prompts ***(Georgiou et al., 2025; Zhong et al., 2025)*** validated with human annotations in this study and other studies ***(Georgiou et al., 2025; Arekar et al., 2026; X. Li et al., 2026)***, to refine the matching between narrative and recall clauses in chunks and categorize clauses by their pragmatic functions.

### Semantic Geometry of High-dimensional Embeddings and Narrative Compression

We first established the compression phenomenon observed from human narrative recall behaviors by novel geometric quantities of the semantic embedding space.

#### Effective Dimensionality of Narratives

We used effective dimensionality to estimate the number of independent directions needed to describe the full semantic representations of a narrative, which could relate to the level of compression in participant memory behaviors. We measured the effective dimensionality of the nonlinear embedding space using the Grassberger-Procaccia method ***(Grassberger, 1983)***. We chose a nonlinear rather than a linear method because semantic representations of narratives may exhibit nonlinear structure ***(J. Li & Jurafsky, 2015; Saxe et al., 2019; Shain & Schuler, 2024)***. By treating the semantic embedding space as a curved manifold and estimating its dimensionality locally, nonlinear methods may better capture its intrinsic geometric structure than linear methods ***(Altan et al., 2021; Recanatesi et al., 2022)***. We also assessed the robustness of the nonlinear dimensionality results using a maximum-likelihood estimator method designed for small samples ***(Levina & Bickel, 2004)***. The semantic effective dimensionality structure of narratives is captured by (***Appendix 3.2***):

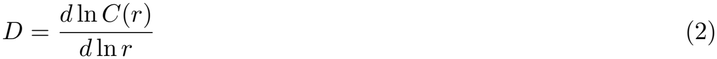

where *D* is the effective nonlinear dimensionality value and *C*(*r*) is the number of clause pairs within the distance of *r* in the embedding space. Following the scaling principles of fractal geometry, *D* is estimated from the slope of the linear region in the log-log plot of *C*(*r*) versus *r*, where *C*(*r*) ∝ *r^D^* ***(Grassberger, 1983)***. The nonlinear dimensionality was then normalized with the total number of clauses *L* to facilitate comparisons across narratives of different lengths. The normalized dimensionality *D/L* represents the estimated effective semantic dimensionality relative to the number of clauses in a narrative (***Figure 1A***). The normalized dimensionality was analyzed for its correlation with the compression behavior of human recalls:

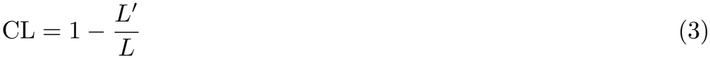

where CL represents the level of narrative compression from human recalls, *L^′^* is the mean number of clauses in participant recalls, and a higher CL indicates a greater degree of narrative compression. The analysis assessed whether the narrative semantic structure quantified by effective nonlinear dimensionality can inform compressibility of narratives, and established memory compression as a structured phenomenon.

#### Pairwise Distance of Clauses in Narrative and Recalls

To investigate the semantic transformation of recall clauses from narrative compression, we measured the semantic distance between any clause pairs in narrative or recalls ***(Newman, 2018; Knickerbocker, 2023)*** by cosine distance ***(Reimers & Gurevych, 2019; Lee & Chen, 2022; Georgiou et al., 2025)***:

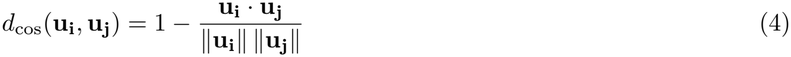

where **u_i_** and **u_j_** are embeddings of two different clauses within the same text. For each narrative, the distribution density of pairwise clause distances in the original narrative and its recalls were visualized using histograms, with the density of recalls averaged across participants. We then compared the mean pairwise clause distances between the original narratives and their corresponding recalls to establish the compression phenomenon.

### Measuring Extractive Selection

We used the following methods to study extractive selection of narrative content across linguistic dimensions of lexicon, syntax, pragmatics and semantics.

#### Lexical-level Salience from High-frequency Words within Narratives

We analyzed the relation between word frequency (the number of occurrences of each word within a given narrative) and the recall rate (***Figure 2A***). We hypothesized that high-frequency content words in narratives would be more likely to be recalled, reflecting extractive selection of certain words to cause compression in narrative recalls. The content words were extracted from narratives and subsequently stemmed to the root form using standard natural language processing (NLP) techniques before their frequencies were counted within each narrative ***(Porter, 1980; Manning et al., 2008; Appendix 3.1)***. We therefore calculated the recall rate of each word, which is the percentage of participants whose recalls contained the word, identified using a cosine similarity threshold corresponding to 60° that is consistent with the matching criterion used throughout this study (***Appendix 3.3***). This threshold was selected based on its highest correlation with human and GPT-based annotations (***Appendix 3.1***) and has also been verified by human annotations in another study ***(Arekar et al., 2026)***. We examined the relationship between word frequency and recall rate by pooling all content words across narratives to capture a broader range of word frequencies.

**Figure 2:**
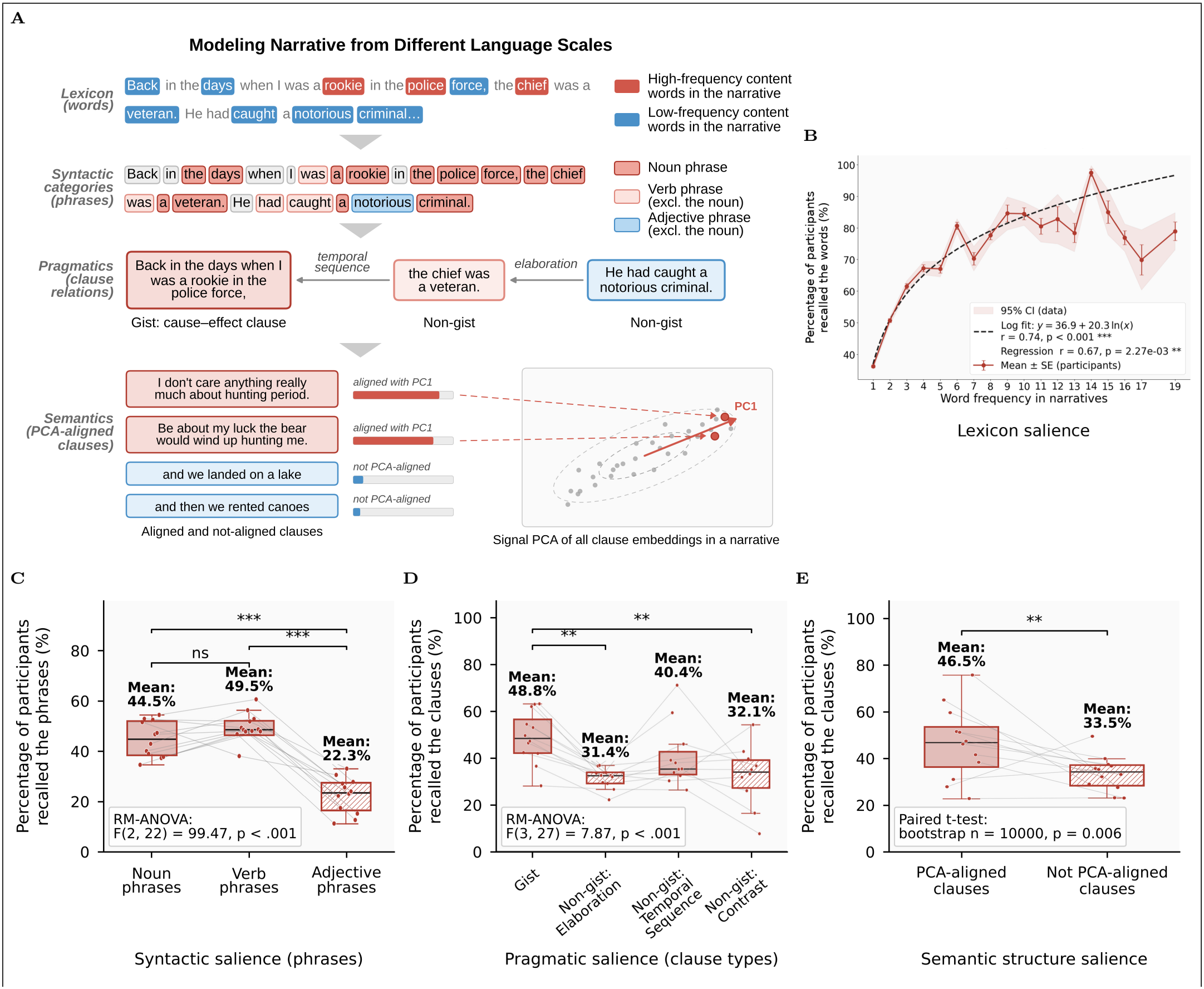
Language dimensions analyzed for extractive selection, and salient content selected at each level. **(A)** We modeled narratives and their recalls at multiple linguistic scales, spanning lexical (words), syntactic (phrases), pragmatic (clause types), and semantic (PCA-aligned clauses) levels of analysis. At the lexical level, we examined the relationship between content-word frequency in narratives and recall rates. At the syntactic level, we compared recall rates across noun, verb, and adjective phrases. At the pragmatic level, we compared recall rates across different pragmatic categories. Gist clauses were identified as those essential to the causal progression of the plot within the context of the entire narrative. Non-gist clauses were classified into four pragmatic categories based on their relationships to other clauses: parallel, contrast, elaboration, and temporal sequence. At the semantic level, we compared recall rates between clauses aligned with signal principal components in the embedding space and those not aligned with these components. **(B)** High-frequency words within narratives were recalled at higher rates in narratives. **(C)** Noun and verb phrases were recalled at substantially higher rates than adjective phrases. **(D)** Gist clauses were recalled better than elaboration and contrast clause types, not statistically different from the temporal sequence types of a higher recall rate (∼ 40.4%) and variability than other non-gist clauses. **(E)** Principal component analysis (PCA) identifies the major directions in high-dimensional semantic embedding space that capture the greatest variations of narrative clauses. Signal PCA directions were identified as principal components capturing more variation than a random noise baseline. Clauses aligned with these signal PCA directions were recalled at approximately 13% higher rates than non-PCA-aligned clauses.

#### Syntax-level Salience from Grammatical Components

We analyzed how recall rates vary across grammatical phrase types (***Figure 2A***). We hypothesized that noun and verb phrases would be recalled at higher rates than adjective phrases, reflecting extractive selection of certain phrase content to cause compression in narrative recalls. Grammatical components (e.g., noun phrases, verb phrases, adjective phrases, etc.) were extracted using standard natural language processing (NLP) techniques based on part-of-speech (POS) tagging and syntactic pattern matching ***(Brill, 1995; Ramshaw and Marcus, 1995; Bird et al., 2009; Appendix 3.4)***. Nouns were excluded from verb and adjective syntactic patterns to avoid double-counting and inflation of their recall rates. The proportions of participants recalling each phrase type were then compared.

#### Pragmatic-level Salience from Clause Types

We studied how recall rates vary across clauses, and hypothesized that recall rates would differ by pragmatic clause types (***Figure 2A***). We hypothesized that different clause types would be recalled at different rates, leading to extractive selection of narrative information and contributing to memory compression. We defined a gist clause type as one that causally drive narrative progression, whose absence would leave a logical gap in the following narrative ***(Trabasso & Van den Broek, 1985, Appendix 3.5)***. We used GPT API-based prompt-guided method ***(Georgiou et al., 2025)*** to identify the gist clauses, which was validated by human annotations (***Appendix 3.5***) and another study ***(X. Li et al., 2026)***. We classified gist clauses as cause–effect clauses within linguistic pragmatic types, representing the causal structure of a narrative. We then employed another GPT API-based prompt-guided classification method to assign the rest non-gist clauses into four additional pragmatic types: elaboration, temporal sequence, contrast and parallelism ***(Patel, 2008, Figure S5C)***. We compared participant recall rates across these pragmatic clause types to assess their relative salience in narrative memory, excluding parallelism clauses whose recall rates were closely associated with the corresponding clauses they parallel with.

#### Semantic-level Salience from Clauses aligned with Principal Component Analysis (PCA) Directions in Embedding Space

PCA directions reflect orthogonal vector axes capturing most variance from all semantic embeddings of a narrative in high-dimensional space. Intuitively, the whole data cloud would distribute along the dominant eigenvector directions in an elongated and spindle-like shape ***Figure 2A***, so the projection of all data points to the PCA direction can retain larger amplitudes with minimal information loss ***(Jolliffe & Cadima, 2016)***. Therefore, we investigated whether PCA-aligned narrative clauses capture semantic salience that guides extractive selection and contributes to narrative memory compression. Other nonlinear dimensionality analysis methods may identify additional semantically prominent clauses in the embedding space that are not captured by linear PCA. However, applying these methods would require method-specific matching thresholds and additional validations. The following equation defines the complete set of principal component vectors derived from the embedding matrix of all clauses in a narrative:

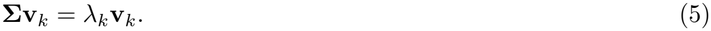

where **Σ** is the covariance matrix of all clause embeddings in a narrative, **v***_k_* denotes the *k*-th principal component direction, and *λ_k_* is its corresponding eigenvalue, quantifying the variance along that direction. For each narrative, we generated twenty Gaussian noise data matrices with *N* rows and *d* columns, matching the number of narrative clauses and embedding features. Each column was sampled with zero mean and a standard deviation matching the corresponding embedding coordinate. We computed a *d* × *d* covariance matrix from each noise data matrix using the same procedure as for the narrative embeddings. The mean of the twenty largest covariance eigenvalues defined the reference threshold *λ*_noise_. Narrative principal components with eigenvalues exceeding this threshold were retained as signal PCA directions. We then identified clauses aligned with these directions by cosine similarity with a threshold of 60° (***Appendix 3.1***) to interpret the semantic content associated with these directions ***(Winner et al., 2023)***. We then evaluated whether these PCA-aligned clauses were recalled with higher probability.

### Measuring Chunking

We then used the following methods to characterize chunking in narrative recalls with the preserved content, and measure consistency of how chunks are formed across participants.

#### Quantifying Chunk Size and Their Compositions in Narrative Memory

To quantify the chunks in narrative memory that lead to narrative compression, we constructed bipartite graphs consisting of two layers of nodes representing narrative clauses and recall clauses, respectively, and the edges indicate matching between a recall clause and a narrative clause (***Figure 1F***). The edges were identified by a GPT API-based prompt-guided method (***Appendix 3.8***), which is more refined than the prompt used in ***Georgiou et al. (2025) and Zhong et al. (2025)*** and also more accurate than cosine similarity matching on embeddings. Chunking is observed as many-to-one mappings, reflecting grouping multiple narrative clauses into one recall clause (***Appendix 3.7***). From the bipartite mapping, we calculated *the number of chunks* (*N*) as the number of recall clauses with at least two narrative clause matches, and *chunk size* as the mean number of narrative clauses mapped to such recall clauses (fan-in *F_in_*) ***(Zhong et al., 2025)***:

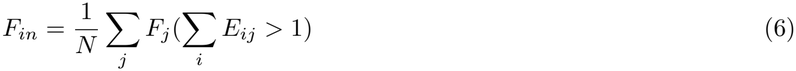

where *F_j_* denotes the fan-in value of one recall clause with at least two matches, given by the number of narrative clauses *i* connected to the recall clause *j* through matching edges (*E_ij_* = 1;***Figure 1F***).

The proportion of individual fan-in values (*F_j_*) among all recall clauses per narrative was analyzed. Fan-in value of zero indicates an ineffective recall clause. Fan-in value of one indicates a single-clause extraction in recall, without chunking. Fan-in value larger than one indicates chunking. Furthermore, the relationship between chunk size (*F_in_*) and narrative length (*L*) was analyzed to assess the extent to which chunking, relative to extractive selection, contributes to narrative compression.

#### Measuring the Heterogeneity Level of Chunks

To further characterize the organization of chunks in narrative recalls, we first measured the heterogeneity of the chunks at the large-scale whole-chunk level by the Jaccard dissimilarity to calculate the mapping relation between sets of whole chunks from different participants ***(Levandowsky & Winter, 1971, Appendix 3.9)***:

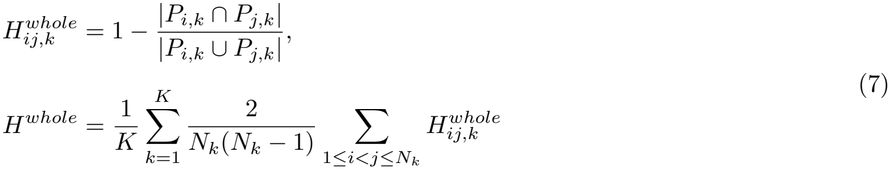

where the quantity 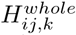 captures the proportion of non-overlapping clauses over all unique clauses within two chunks (*P_i_* and *P_j_*) that both include the anchor clause *n_k_* and from two different participants (*i* and *j*). Each clause in the original narrative was sequentially assigned as an anchor clause *n_k_*. For each anchor clause, we identified all whole-chunks from participants that contain the anchor clause, and each participant pair was measured for the proportion of non-overlapping clauses in the corresponding chunks. When a participant had multiple recall clauses containing the same anchor, 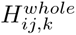 was defined as the mean Jaccard dissimilarity across all pairwise comparisons between the corresponding whole chunks of participants *i* and *j*. The final Jaccard dissimilarity (*H^whole^*) was averaged over all participant pairs (*N_k_* in total) for each anchor clause, and over all anchor clauses in the narrative (*K* clauses in total). We normalized the Jaccard heterogeneity with a random baseline controlling the number of participants involved with each anchor clause and their respect chunk sizes (***Appendix 3.9***).

We then measured the heterogeneity at the smallest scale about how consistently participants assigned a clause pair to the same or different chunks ***(Hastie et al., 2009, Appendix 3.9)***:

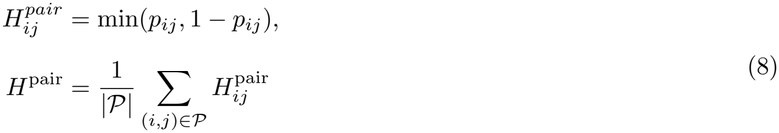

where *P* is the set of narrative clause pairs assigned to at least two participants and at least one participate chunked the pair together. For each eligible pair, *p_ij_* is the proportion of participants recalling both clauses who assigned them to the same recall clause, and 1 − *p_ij_* is the probability of a pair of clauses to appear in two different chunks among those participants. Pairwise heterogeneity is the binary probability 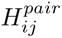 quantifies disagreement within population minority as the minimum of these two proportions.

The final pairwise heterogeneity (*H^pair^*) was averaged over all clause pairs in narrative and participants recalled both clauses (*K* clauses in total). We normalized the pairwise heterogeneity with a random baseline controlling the number of participants involved with each clause pair (***Appendix 3.9***). Normalization expresses each measure relative to its own reference baseline. Because the measures differ in their definitions and reference baselines, we interpret them separately and do not use their numerical difference to compare the amount of heterogeneity across organizational scales. Future studies could extend the pairwise heterogeneity measure to groups of three, four, or more clauses, using quantitatively comparable measurement principle and controls in their reference baselines. Examining how heterogeneity changes with the number of clauses would provide further insight into the scale dependence of chunking heterogeneity and help validate the heterogeneity findings in this study.

We examined the association of each normalized heterogeneity measure with narrative length separately. We further identified the semantic and positional factors associated with chunking heterogeneity. First, we analyzed how pairwise heterogeneity 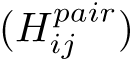 varied with semantic similarity between clause *n_i_* and *n_j_*. Second, we examined how the whole-chunk heterogeneity values 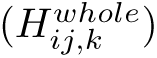 averaged over all participant pairs {*i, j*}, varied with the relative position of the anchor clause (*n_k_*) within the narrative (***Appendix 3.9***). Together, the heterogeneity analyses provided a complementary perspective on chunk organization in narrative memory by characterizing its variability across participants.

## Results

### Semantic Geometric Structure Characterizes Narrative Compression

We first established the compression phenomenon of narrative memory in humans. Since naturalistic narratives can be accurately represented as high-dimensional semantic embeddings with pretrained transformer-based embedding models ***(Mikolov et al., 2013)***, we employed this representation and identified two complementary quantitative geometric properties that can reliably capture the phenomenon of narrative compression. We first examined how the compression of narratives is based on clause count in recalls and overall semantic meaning of a narrative using effective dimensionality. We then studied the clause-level semantic compression by comparing pairwise semantic distances between original narratives and their recalls.

Nonlinear effective dimensionality describes the unique semantic dimensions of the narrative among all clauses in a nonlinear embedding space ***Figure 1A***. ***Figure 1B*** demonstrates that the normalized effective dimensionality in the narratives was strongly correlated with the compression level 1 - L’/L (*R*^2^ = .90, 95% bootstrap CI [.81, .98], mean Pearson r = −.95, 95% CI [−.99, −.90], p < .001, 10,000 bootstrap resamples). The association was reproduced using an alternative pretrained sentence-embedding model and nonlinear dimensionality estimator, and *D/L* was also strongly associated with unnormalized recall length *L^′^* (***Supplementary Result 2.1***). However, subsampling demonstrated substantial sample-size dependence of the dimensionality estimate. Adding *D* improved the fit relative to a linear length-only model, but this comparison does not exclude nonlinear length dependence as an explanation (***Supplementary Result 2.1***). We therefore report the geometric relationship as a descriptive association; dimensionality’s generalizable contribution beyond narrative length remains uncertain.

Narrative compression was not only observed with shorter recalls on the surface structure of linguistic text, but was also reflected in smaller pairwise distances between recall-clause embeddings. ***Figure 1C*** shows that the distribution of semantic distance between all pairs of recall clauses tended to shift to lower values than those of the narrative. The mean pairwise cosine distance of recalls was significantly smaller than that of the original narratives (paired-samples *t*-test, mean difference = 0.03, 95% CI [0.02, 0.05], p < .001, Cohen’s *d_z_* = 1.39). Therefore, narrative compression was reflected as semantically closer clause pairs in recalls. The two complementary characterizations on narrative compression phenomenon motivated our two following hypotheses (***Figures 1E* *-* *1F***) to explain it by extractive selection to preserve key meaning and remove redundancies, and chunking multiple clauses to a more condensed form.

### Memory Preferentially Preserves Meaningful Information

Narrative compression in memory was not uniform and certain content in narratives could be recalled more frequently. Therefore, we examined the preserved information across four linguistic scales: lexicon, syntax, pragmatics and semantics.

On the lexicon level, Figure 2B shows that words appearing more times in the narrative were recalled at a higher rate (log fit p < .001, r = .74; linear regression p = .002, Cohen’s *f*^2^ = .91, r = .67, 95% CI [.33, .87]), and the curve tended to plateau with very high-frequency words with occurrences above nine. Sensitivity analyses using different matching thresholds reproduced this trend in ***Appendix 3.1***. This pattern may arise because frequently occurring words are more likely to represent central narrative elements, such as key actions (i.e. “dash”, “push”, “pray”, “hunt”), and key nouns (i.e. “pool”, “cousin”, “manner”, “patrol”). This result shows extractive selection with high-frequency words of narratives in memory.

On the syntactic level, Figure 2C shows that the recall rates for noun and verb phrases were significantly higher (44.5% and 49.5%) than the adjective phrase (22.3%; repeated-measures ANOVA, FDR-corrected *p* < .001). The noun- and verb-phrase recall rates did not differ significantly (FDR-corrected *p* > .05), which agrees with a previous study ***(Raeburn, 1979)***. The estimation standard errors of mean recall rate of noun phrases ranged from 1.26% to 2.20%, 1.26% to 2.52% for verb phrases, and 1.04% to 2.85% for adjective phrases. In ***Supplementary results 2.2***, we showed that the sub-types of noun phrases (i.e. subject noun, passive subject noun, object noun, etc) did not differ significantly from each other in recall rates, and the recall rate of noun phrases also showed no significant association with their relative distance to the beginning of the clause. Recall rates of other phrase types (i.e. adverbial phrases, prepositional phrases, infinite phrases, etc) were similar to or lower than those of adjective phrases. This trend indicates extractive selection in narrative memory may be based on grammatical phrase types to prioritize noun and verb phrases over other grammatical phrase types in narratives.

On the pragmatic level, ***Supplementary Figure S5B*** shows that gist clauses were recalled at a higher rate than non-gist clauses (Paired t-test, p < .001, Cohen’s d = 1.57), consistent with previous findings ***(Trabasso & Van den Broek, 1985; Lee & Chen, 2022)***. We further organized the non-gist clauses by pragmatic categories into elaboration, temporal sequence, and contrast clauses (***Supplementary Figure S5C***). A repeated-measures ANOVA test showed that recall rates of the gist clauses (mean = 48.8%) did not differ significantly from that of the temporal-sequence clauses (p > .05). The temporal-sequence clause had a higher recall rate (mean = 40.4%) than the other non-gist clause types (mean = 31.4% for elaboration clauses, mean = 32.1% for contrast clauses). The nonsignificant difference between gist and temporal clauses may reflect substantial variability in temporal-clause recall rates, or potentially the importance of certain temporal-sequence clauses related to the cognitive theory of event boundaries and temporal progression in narratives ***(Speer et al., 2007; Lerner et al., 2011)***. Additionally, the gist clauses were recalled more frequently than the non-gist types of elaborative clauses (FDR-corrected p = .0013, Hedges’ g = 1.88) and the contrast clauses (FDR-corrected p = .0013, Hedges’ g = 1.17). The estimation standard errors of the recall rate ranged from 1.25% to 3.36% for elaboration clauses, 1.39% to 4.32% for temporal sequence clauses, and 1.09% to 6.79% for contrast clauses. This result suggests that extractive selection in memory favors gist clauses and potentially non-gist clauses that contribute to the temporal sequence of the narrative.

On the semantic level, we introduced another geometric feature from the semantic embedding space that reflects effective preservation of most variance of all narrative clauses. We examined whether clauses aligned with the signal PCA directions were more likely to be recalled. Across all twelve narratives, mean recall rates were 46.5% for PCA-aligned clauses and 33.5% for non-PCA-aligned clauses (***Figure 2E***; paired-samples t-test, *p* = .006; 10,000 bootstrap resamples). In the nine-narrative sensitivity analysis retaining one narrative per shared template, the estimated difference remained similar (44.5% versus 33.0%), although evidence was less conclusive in the reduced sample (*p* = .062; Supplementary Section 4.1, ***Figure S30B***).***Supplementary Figure S6B*** demonstrates that short narratives had a higher proportion of signal PCA components over the total clauses (Power law fit, p < .001, r = −.90), and ***Supplementary Figure S6A*** shows that the aligned clauses were more prominent to indicate salience in long narratives. We further analyzed the aligned clauses in ***Supplementary results 2.4***, and found that gist clauses accounted for only 23.2% the PCA-aligned clauses. The PCA vectors captured key topics or important individual clauses in ten out of twelve narratives (***Supplementary results 2.4***). The preferential alignment between recall clauses and signal PCA may suggest that the semantic variance distribution contribute to extractive selection of semantically important narrative clauses in human narrative memory, in addition to salience of gist.

In summary, the joint results across lexicon, syntactic, pragmatic and semantic linguistic dimensions show that certain information was selectively prioritized in narrative memory at different linguistic scales. Preferential retention of such linguistic components conveying more narrative information contributed to shorter and compact recalls as observed in human compression behaviors.

### Preserved Information is Compressed into Fewer Units of Heterogeneous Chunks

Extractive selection characterizes which narrative content is preserved. We further examined and characterized chunking in narrative recalls that combines the preserved content into more compact representations, which contributes to the extent of compression observed.

We quantified chunk sizes and their proportions in the participant narrative recalls. Across all recall clauses, the mean number of corresponding narrative clauses covered by each recall clause was 1.70 (***Figure 3A***). We observed a considerable proportion of recall clause mapping to a single narrative clause, without chunking. ***Figure 3B*** shows that the mean proportion of recall clauses mapping to only one narrative clause was 56.6%, and the proportion of multi-clause chunks containing at least two narrative clauses was 42.9%. We also analyzed the mean number of corresponding narrative clauses in these multi-clause chunks, which shows a mean chunk size of 2.5 (***Figure 3A***). We detected no significant association between mean chunk size and narrative length (linear regression; p > .05), which stabilizes around two to three clauses for all narratives (***Figure 3A***). The estimation standard errors of the proportions ranged from 2–3 percentage points for extraction-only recalls, and 2–3 percentage points for multi-clause chunks. These estimates may vary with better GPT prompts used to identify clause mappings (***Appendix 3.7***). The standard errors of the chunk size ranged from 0.05 to 0.20 for all recall clauses (including empty recalls that are errors), 0.05 to 0.20 for non-empty chunks (at least one mapping narrative clause), and 0.20 to 0.35 for multi-clause chunks. The results together provide statistics of chunking and single-clause extraction in narrative memory.

**Figure 3:**
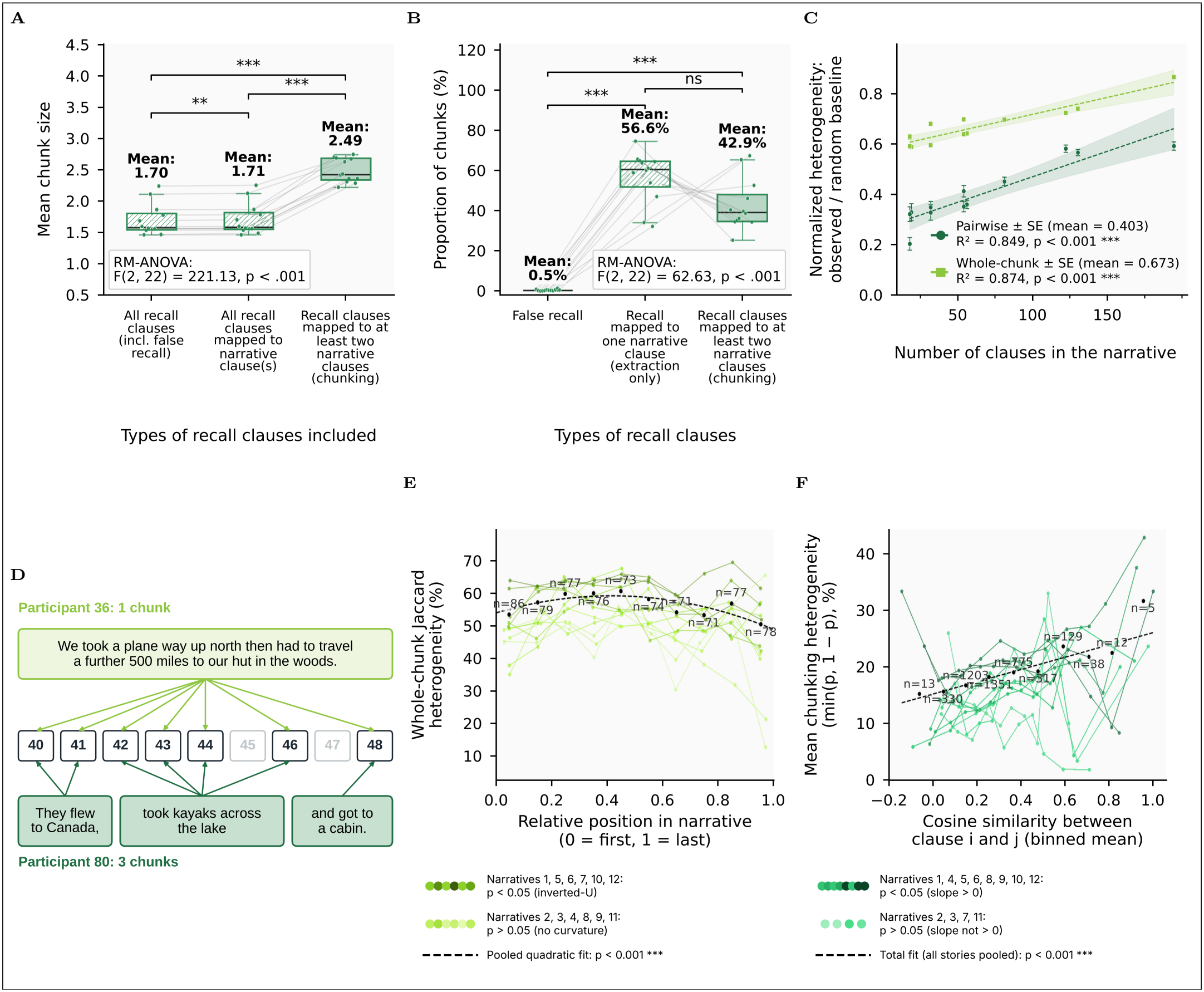
Chunk size and composition in recalls, and heterogeneity of chunking. **(A)** Recall clauses mapped to two or more narrative clauses were classified as chunks, whereas recall clauses mapped to a single narrative clause were classified as extraction only. Each chunk contained an average of 2.5 narrative clauses. **(B)** The proportions of extraction-only recall clauses (56.6%) and chunking recall clauses (42.9%) were similar in participant recalls. **(C)** Whole-chunk heterogeneity measured the proportion of non-overlapping narrative clauses among chunks that contain the same anchor clause from the narrative. Pairwise heterogeneity measured the proportion of disagreement across participants in whether pairs of narrative clauses were grouped into the same or different chunks. Each heterogeneity measure was normalized by its corresponding random baseline, and both increased with narrative length. The indices have different definitions and reference baselines; their numerical ordering does not establish a difference in underlying heterogeneity between organizational scales. The standard errors of the whole-chunk heterogeneity were too small to be discernible in the figure. **(D)** Examples of two participants’ recalls on the same narrative content segments of clauses 40 - 48 in narrative 10. One participant used one chunk to cover the content, and another participant used three chunks. Such heterogeneity of chunking is widely observed in recalls. **(E)** The whole-chunk heterogeneity was higher with the anchor clause in the middle of the narrative (59.25%), and lower at the beginning (54.01%) or the end (48.95%). The effect was significant in six of the twelve narratives and in the pooled data. Darker dots in the legend indicate higher levels of statistical significance. **(F)** The pairwise heterogeneity in chunking increased for more similar clause pairs. The effect was significant in eight of the twelve narratives and in the pooled data. Darker dots in the legend indicate higher levels of statistical significance.

We also classified the observed multi-clause chunks into three descriptive types - redundancy removal, integration and abstraction chunks (***Supplementary Results 2.5***), and analyzed their proportions in recall text. The first chunk type (”redundancy removal” chunk) is defined as when participants recall one clause among several nearly identical clauses (***Figure S7A***). Such mappings do not necessarily require combining distinct content across clauses. In the second chunk type (”integration” chunk), content from multiple narrative clauses is broken down and recombined into a single recall clause, yielding a synthesized recall clause (***Figure S7A***). The third chunk type (”abstraction” chunk) expresses the content from multiple clauses at a higher level of abstraction, potentially introducing more general, abstract terms that did not appear in the original narrative (***Figure S7A***). Integration chunks accounted for approximately 60% of multi-clause chunks, followed by abstraction chunks at approximately 35% (***Supplementary Results 2.5***). In summary, we demonstrated the presence and distinct forms of chunks in narrative memory, which organize multiple extracted narrative clauses into a single recall clause and provide a further explanation of narrative compression phenomenon.

To further understand chunking in narrative memory, we examined whether chunk organization reflected the topical structure of narratives and how consistent this organization was across participants. We compared the random chunking tree model (***Zhong et al. (2025)***) with a topic-centered chunking tree model, and found that the random chunking tree more closely approximated the empirical chunk-size distribution (***Supplementary result 2.6***). This provides implications that participants’ chunks to the same narrative might be various. However, distinct participant subgroups could share certain chunking patterns, such that pooling across participants produces an overall heterogeneous pattern. This motivated our direct quantification on heterogeneity of chunks across participants at two scales - pairwise clause assignments and whole-chunk composition, using mathematical measures to map sets and analyze their dissimilarity.

***Figure 3D*** illustrates an example of how two participants grouped the same narrative content into different chunks. Similar variations were frequently observed across participants’ recalls. ***Figure 3C*** summarizes whole-chunk composition and pairwise co-chunking assignments using their respective heterogeneity measures. Mean whole-chunk heterogeneity was 67.3% and the mean pairwise heterogeneity was 40.3%. Because these indices have different definitions and reference baselines, their numerical difference does not establish greater heterogeneity at one organizational scale. Both heterogeneity values increased with narrative length (Linear regression; p < .001), with normalized whole-chunk heterogeneity ranging from approximately 60% to 80%, and normalized pairwise heterogeneity ranging from approximately 30% to 55%. These results describe variation in inferred chunk organization across participants. Some of this variation, including its association with narrative length, may reflect uncertainty in clause mapping: human–GPT mapping disagreement varied across the three validation narratives and was largest in the longest narrative (***Appendix 3.7***).

In addition to heterogeneity changing with narrative length, we also examined factors that influence the heterogeneity levels within a narrative. We investigated how the distribution of heterogeneity varied with clause-pair semantic similarity and anchor-clause position. ***Figure 3F*** shows that participants more consistently assigned semantically dissimilar clauses to different chunks (mean 15.20% disagreement). Assignments of semantically similar clause pairs were significantly more heterogeneous with a mean 31.67% disagreement, which might be explained by flexible chunk boundaries (Linear regression; p < .05 for eight narratives out of twelve; the analysis pooling all narratives showed p < .001, bins = 10, slope 10.84, SE 1.50, 95% CI [7.91, 13.78]). Furthermore, ***Figure 3E*** shows that the whole-chunk heterogeneity was higher when the anchor clause occurred near the middle of the narrative (59.25% mean normalized disagreement, peak at relative position 0.416, quadratic coefficient −30.24, SE 5.90, 95% CI [−41.81, −18.67]; pooling all narratives, p < .001). Participants showed lower heterogeneity of whole chunks with the anchor clauses near the beginning and end in six of the twelve narratives (mean disagreement at the beginning of the narrative was 54.01%, at the end of the narrative was 48.95%, bins = 10). In summary, we displayed that the pairwise heterogeneity potentially originates more from the semantically similar clause pairs, and whole-chunk composition was possibly more heterogeneous across participants for content anchored near the middle of narratives. Sensitivity analyses using different binning choices supported both heterogeneity patterns (***Appendix 3.9***).

Overall, we characterized chunk organization in narrative memory and revealed substantial chunking heterogeneity across participants.

### A Dual-tier Framework for Narrative Compression with Extractive Selection and Chunking

Collectively, we extended the findings of extractive selection on central events from ***Lee and Chen (2022)*** and chunking structure in narrative compression from ***Zhong et al. (2025)***. By integrating them into a unified, descriptive and empirically parameterized dual-tier framework, we provide a more comprehensive account of the potential computations underlying observed compression phenomenon.

***Figure 4*** presents the the proposed dual-tier framework for narrative memory compression. The first tier in the framework describes the extractive selection of content preserved from the narrative in memory. The second tier in the framework describes the organization of the preserved content by chunking to the final recall clauses. Regarding the first tier, the dots represent clauses in the original narrative. The semi-colored dots represent salient clauses retained in memory, including clauses of different pragmatic types and semantically important clauses identified through PCA alignment. The grey areas represent content omitted during extractive selection, either at the whole-clause or within-clause level. The within-clause extractive selection exhibits preferential retention of high-frequency words and certain phrase types. Regarding the second tier of the framework, it conceptually organizes the retained content from extractive selection into two bifurcating pathways: direct preservation and chunking organization. Approximately 34.54% of the extracted narrative clauses in the first tier were recalled as a single clause without chunking, with possibly paraphrasing. Approximately 65.46% of the selected narrative clauses in the first tier were chunked together into one recall clause by a mean ratio of 2.5. The resulting proportions of extraction-only and chunked recall clauses in the final recalls can be estimated as:

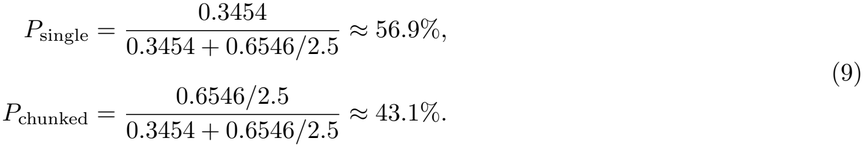

**Figure 4:**
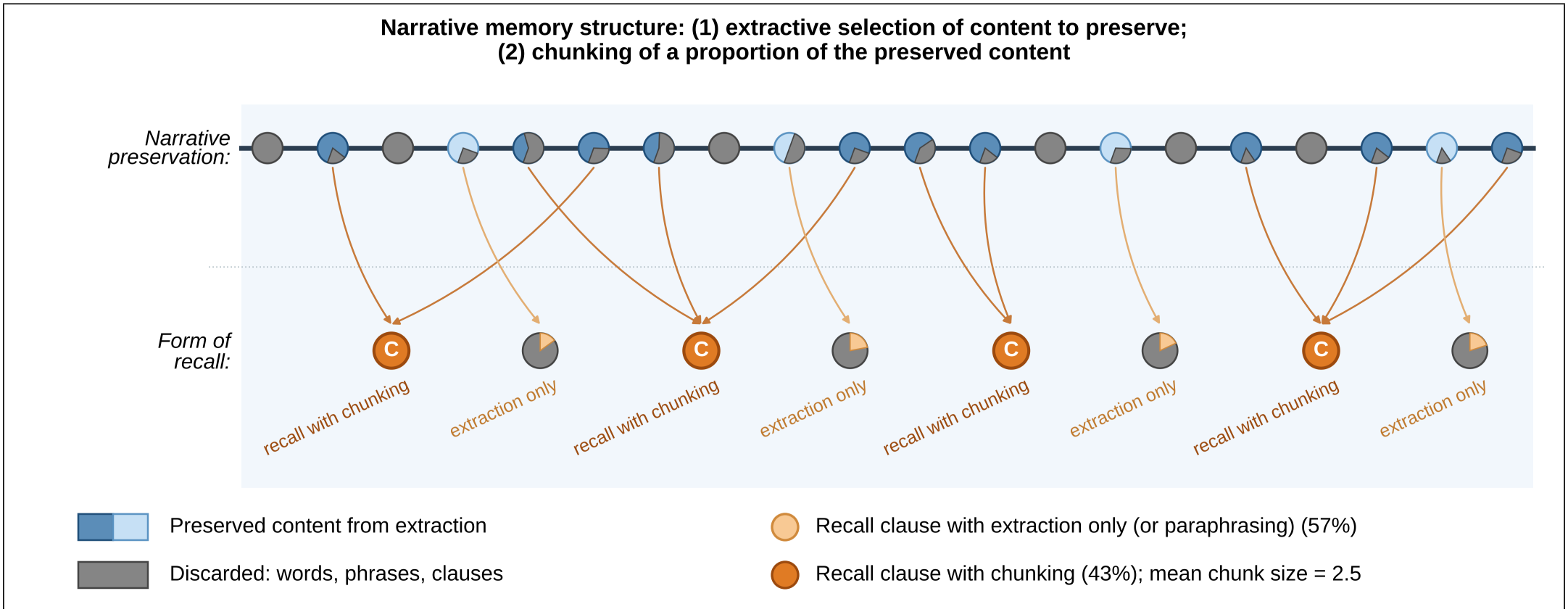
Structure of narrative memory from the two complementary transformations - extractive selection and chunking. Tier 1 shows that the extractive selection transformation describes the content preserved from narratives at the levels of clauses, phrases, and words. In this conceptual framework, extractive selection is followed by a bifurcation into two pathways in tier 2: chunking and direct preservation. The chunking transformation further combines approximately two-thirds of the extracted elements into chunked recall clauses, each containing an average of 2.5 extracted clauses. Approximately one-third of the extracted elements were not chunked, which was directly preserved from the extraction-only transformation.

where the resulting proportions match with parameters characterized in ***Figure 3B***. Due to the stable chunk size between 2 and 3 clauses with narrative length (***Figure 3A***) and comparable proportions of chunked and unchunked content in the resulting recalls (***Figure 3B***), the extractive selection transformation may contribute substantially to the observed shortened recalls in longer narratives (***Figure 1B***), while chunking provides a consistent organization of preserved content into more condensed recalls.

In summary, the dual-tier framework provides a conceptual and theoretical of the narrative compression in human memory ***(A. D. Baddeley & Hitch, 1974; A. D. Baddeley, 2000; Brainerd & Reyna, 2002)***. The model explains the narrative compression phenomenon and whether it can generate good predictions matching human recall behaviors can be examined in the future ***(Brainerd & Reyna, 2002)***.

## Discussion

### Geometric Structure Establishes the Phenomenon of Narrative Memory Compression

Semantic embeddings of text built from pretrained transformer-based language models can accurately capture the semantic feature of the linguistic content ***(Mikolov et al., 2013)***. However, the embedding space is high-dimensional, whose properties have not been fully understood. A previous study ***(Yamagiwa et al., 2023)*** with independent component analysis (ICA) identified directions ***(Comon, 1994; Hyvärinen & Oja, 2000)*** in the embedding space corresponding to specific word themes (i.e. film, cars). In this study, we introduced additional geometric measures to characterize narrative memory compression at two levels: the reduction in the number of clauses and the reduced semantic distances among clauses in recalls.

Normalized effective dimensionality was strongly associated with clause-count compression across the narratives. Semantic overlap among clauses could, in principle, support compact representations of shared topics, events, or meanings. However, the present association does not establish that this semantic structure contributes to recall compression independently of narrative length. The subsampling results demonstrate substantial sample-size dependence, and the regression comparison evaluates an additional dimensionality term relative to a linear length-only model. The geometric finding therefore provides a descriptive characterization and motivates further investigation of whether narrative-specific semantic structure contributes information beyond length.

Beyond compression measured by clause counts, we also examined compression in terms of changes in the semantic content represented by individual clauses. We found that the mean pairwise distances of the clause cloud in a text ***(Newman, 2018; Knickerbocker, 2023)*** can capture the compression phenomenon in recalls from narratives. Memory compression involves not only a reduction in the number of clauses, but also a transformation of their semantic relationships. These observations quantified the narrative compression phenomenon and motivated our subsequent investigations into two transformations of narrative information: extractive selection and chunking. Additionally, these geometric properties of semantic representations may motivate further investigations into cognitively relevant quantities in high-dimensional embedding spaces, while also advancing our understanding of the structure and significance of these spaces.

### Narrative Compression through Complementary Transformations of Information

Narrative compression involves both extractive selection and chunking transformation of the narrative. We analyzed the linguistic features better extracted from narratives to preserve in human narrative memory across four linguistic dimensions: lexicon, syntax, pragmatics, and semantics, extending previous findings on memory salience of central events ***(Lee & Chen, 2022; Georgiou et al., 2025)*** and gist ***(Trabasso & Van den Broek, 1985; Lee & Chen, 2022)***. We empirically characterized chunk structures in narrative memory, giving concrete form to the abstract tree-based model of chunking ***(Zhong et al., 2025)***. We clarified the complementary roles of extractive selection and chunking within a sequential, bifurcating dual-tier model ***(A. D. Baddeley & Hitch, 1974; A. D. Baddeley, 2000; Brainerd & Reyna, 2002)***.

We showed that high-frequency words within narratives were better retained in human narrative memory. Word frequency is a simple statistical property that reflects aspects of linguistic function and contextual salience across text types ***(Brysbaert & New, 2009)***. Unlike word frequencies measured across large corpora, the high-frequency words of a text often reflect context and linguistic functions (meaning, organization, intent, etc.). Studies also show that high-frequency words were recognized faster for human participants in experiments, who can produce better free recalls of these words ***(Forster & Chambers, 1973; Brysbaert & New, 2009)***. Therefore, we provide converging evidence that high-frequency words within narratives may support effective narrative recall.

Syntax describes how words are organized in a sentence or a linguistic clause ***(Patel, 2008)***. This organization gives rise to syntactic constituents with distinct semantic roles, which may differ in their relevance to narrative comprehension and salience in memory ***(Biber, 1988)***. For example, noun and verb phrases encode entities and actions, whereas modifiers often provide elaborative and affective information ***(Biber & Gray, 2011)***. We examined a broader range of phrase types and show that noun and verb phrases were recalled at a rate higher than many other phrase types. Many high-frequency words at the lexical level carrying main themes of the narratives also appear in the noun and verb phrases, so these findings are mutually consistent ***(Brainerd & Reyna, 2002)***. The results suggests extractive selection in human narrative memory with high salience for noun and verb phrases.

Pragmatic clause types help humans infer meaning from relationships between clauses across narrative paragraphs ***(Patel, 2008)***. These relationships provide contextual information that supports narrative comprehension and interpretation ***(Patel, 2008)***. Consequently, different clause types may contribute differently to narrative progression and salience of narrative memory. We showed that the recall rate of gist and temporal sequence clauses were not significantly different, and temporal sequence clauses were recalled more than other two non-gist clause types. This might be explained by the temporal sequence theory of narrative memory that temporal progress and event boundaries are important for memorizing narratives, though discrepancies were observed within the temporal sequence clause type ***(Hasson et al., 2008; Honey et al., 2012; Mu et al., 2025)***. This result confirms and extends previous findings on gist salience in narrative memory ***(Trabasso & Van den Broek, 1985; Lee & Chen, 2022)*** to full clause pragmatic types, showing potential salience of an additional non-gist clause type related to temporal progression.

Narrative content conveys diverse semantic meanings, which may differ in their relevance to the overall narrative. Therefore, different semantic content may vary in salience during memory encoding and recall. We showed that semantic embeddings of narrative clauses in high-dimensional space yielded salient structures that do not overlap much with gist from pragmatic types. The signal PCA-aligned clauses capture most variance of semantic directions of all clauses in a narrative, which were found to be preferentially recalled by participants. This finding may reflect that the signal PCA-aligned clauses can effectively preserve and compress semantic content of most other clauses ***(Jolliffe & Cadima, 2016)***. The aligned clauses could provide semantic anchors around which other narrative content is better represented. The neural correlations with the PCA-aligned clauses and how PCA directions function as effective compression axes could be studied in the future. Additionally, in our study, some of the PCA-aligned clauses were observed to be experience-centered clauses rather than logic-centered gist clauses. This might indicate a different pattern of memorizing narratives by experience. Therefore, we showed the semantic salience of clauses based on their embedding distribution in high-dimensional space. Overall, we demonstrated narrative extraction across four linguistic dimensions, and future directions could include examining how phonological elements ***(Patel, 2008)*** are selectively retained in memory in datasets involving audio materials.

Extractive selection differentiates preserved from omitted narrative content. Chunking further combined 65.46% of the extracted clauses into a more compact recall representation. Participants do not just repeat or paraphrase the original narrative, but also actively organize narrative content into chunks that lead to more concise recalls ***(Zhong et al., 2025)***. Chunking has been substantially studied in expertise knowledge ***(Reitman, 1976; Mandler & Johnson, 1977; McKeithen et al., 1981)*** and working memory ***(Miller, 1956; Cowan, 1999)***, but has not been studied in depth about its role in narrative memory. We characterized the features of chunks observed in narrative recalls, and showed that they form a substantial component of human narrative recalls alongside extractive selection. We observed that the chunk size and proportion of chunked versus extraction-only recall clauses did not increase with narrative length, suggesting that chunking may not be driven solely by increasing memory demands. This interpretation is compatible with previous observations of spontaneous chunking in visuospatial memory tasks in monkeys ***(Chiang & Rich, 2026)***.

Together, we propose a new sequential and bifurcating theoretical framework with the extractive selection and chunking transformations to describe potential cognitive computations underlying narrative compression observed from human recalls. Narrative content was extracted on different scales of the linguistic units, as the first tier of the framework. In the second tier of the framework, the retained content is conceptually organized into two pathways: chunking into a more condensed form or direct preservation as a single recall clause. The resulting output reflected the compressed recalls we observed from human participants. This cognitive science model provides a compositional view of human narrative recall behaviors ***(Fodor & Pylyshyn, 1988; Dehaene et al., 2022)***, where compositionality refers to how complex human narrative recalls were constructed from simpler representations of the components from extracted content and their organization structure of chunking.

### Heterogeneity of Narrative Chunking at Global and Local Scales

We find that the chunks were highly heterogeneous and they probably were not formed around shared narrative topics among all participants. Although event segmentation with cognitive boundary cues is important for narrative memory ***(Peretz, 1989; Speer et al., 2007; Zacks & Swallow, 2007)***, our oral narratives may induce variable segmentation strategies due to unclear event boundaries ***(Patel, 2008)***, and individual memory capacity and segmentation ability might differ among participants ***(Sargent et al., 2013; Flores et al., 2017)***. Our naturalistic materials may also introduce chunking variability because participants focused on different perceptual and experiential cues ***(Kim et al., 2026)*** to process the narrators’ first-person experiences, as observed in our recall datasets that individuals covered details in different events disproportionally. These factors contribute to the substantially high heterogeneity in whole chunks formed in participant recalls, as individuals can divide chunks differently with fluid boundaries of the narrative segments ***(Patel, 2008)*** and cover different event details disproportionally so chunk sizes vary. The increase in heterogeneity with narrative length could suggest greater variability in chunk boundaries or more than a single way to combine the information into chunks in longer narratives with more complex information.

The distribution of heterogeneity of whole chunks also demonstrated lower heterogeneity at the beginning and ending of the narrative, probably indicating a clearer way of grouping information at such locations. The higher consistency of chunk organization might relate to better retention, and the primacy and recency effects of narrative memory ***(A. Baddeley et al., 2015; Angne et al., 2025; Georgiou et al., 2025)***. At the pairwise level, semantically dissimilar clauses were more consistently assigned to different chunks than semantically similar clauses. This result might agree with the finding that narrative recalls preserve traces of fine-grained events as well as higher-level events ***(Angne et al., 2025)***. This result could indicate the human sensitivity of local structures in narratives ***(Angne et al., 2025)***. Whole-chunk composition and pairwise co-chunking assignments provide complementary descriptions of recalled organization. Their differently normalized values do not establish that heterogeneity is greater at one scale than at the other.

In summary, chunking and event segmentation may be two overlapping but different cognitive processes. Automatic and consistent neural responses at event boundaries have been observed among participants in previous studies ***(Zacks et al., 2001; Speer et al., 2007; Baldassano et al., 2017; Ben-Yakov & Henson, 2018)***, but we show great heterogeneity of recalled chunks from narrative recalls, consistent with previous findings that monkeys adopted different chunking strategies even when presented with identical visuospatial stimuli ***(Chiang & Rich, 2026)***. Further study could clarify their differences.

### Limitations

An important limitation of the present study is that the narrative dataset ***(Georgiou et al., 2025)*** showed great variability in participant recall behaviors, and our results were based on precise estimation of the real-world population-level memory behaviors from large populations. Therefore, our results provided general narrative memory principles from healthy participants, but might not be consistent for each participant. The inference drawn from population-level behavioral data might also be sensitive to the sample size of 12 narratives.

Another limitation of the present study is that the recall text from participant memory behaviors might not be identical with the narrative information stored in their mental space ***(Slotnick, 2025; Starr et al., 2026)***. Narrative memory involves complicated cognitive or neural processes, such as memory encoding ***(Horner & Doeller, 2017; Slotnick, 2025)***, post-encoding plasticity ***(Horner & Doeller, 2017; Slotnick, 2025)*** and consolidation ***(Slotnick, 2025)***, retrieval and reconstruction ***(Horner et al., 2015; Slotnick, 2025)***, etc. Our findings are based on the recall behaviors as an approximation of information stored in the brain. Our dual-tier theoretical framework is a behavior model that could present a foundation for incorporating additional cognitive and neural mechanisms to develop a more comprehensive understanding of narrative memory.

Beyond this limitation in the level of explanation, the underlying mechanisms of the extractive selection and chunking transformations might be more complicated than represented in our dual-tier framework. In this study, we aimed to distinguish these transformations analytically to characterize their respective contributions to narrative memory compression, and proposed the compositional model of the components and organization of narrative memory to account for the compressed recall behavior of humans ***(Fodor & Pylyshyn, 1988; Dehaene et al., 2022)***. In particular, extractive selection and chunking were modeled as sequential and bifurcating transformations, in which extractive selection precedes chunking conceptually in the compositional view. However, these transformations may overlap in practice, as chunking can also involve selecting salient information when integrating multiple non-overlapping narrative clauses into a single recall clause ***(Filippova, 2010)***. This requires future studies to differentiate extractive selection and chunking with time-resolved measurements to clarify their time sequence ***(Brainerd & Reyna, 2002; Baldassano et al., 2017)***.

### Outlook and Future Directions

The behavioral transformations of extractive selection and chunking proposed in our study could be studied further with regard to the brain regions in which they occur and their corresponding neural processes. Previous modeling of the hippocampus structure and behavioral data suggests that hippocampal circuits support both individual feature encoding and the statistical learning of regularities ***(Schapiro et al., 2016)***, providing potential neural substrates for feature selection and chunking based on semantic combinations or pattern completion in narrative memory ***(Horner et al., 2015)***. Future neuroscience or cognition studies could try to differentiate the two transformations and investigate whether the behavioral transformations map onto distinct neural processes in the hippocampus.

Beyond these potential hippocampal mechanisms, distributed cortical systems may support selection across different scales of narrative information. A neuroimaging study shows that linguistic processing relies on distributed cortical regions selectively responding to different conceptual domains and narrative semantic features ***(Huth et al., 2016)***. Also, studies on cortical processing of narrative information show that neural networks were organized hierarchically that respond at different timescales for different scales of linguistic information, from words and clauses to paragraphs ***(Baldassano et al., 2017)***. This suggests that extractive selection of linguistic elements may emerge at different levels of information processing at different cortical regions. Additionally, chunking has established neural correlates in working-memory tasks ***(Miller, 1956; Cowan, 1999)***, with the brain region mostly studied as the prefrontal cortex ***(Bor et al., 2003; Chiang & Rich, 2026)***, though it can involve a wider network related to the cognitive process ***(Slotnick, 2025)***. However, chunking in narrative memory involves processing larger amounts of information and retaining it over longer periods before recall, suggesting that it may extend beyond the organization of information in working memory. Therefore, further research is needed to clarify the similarities and differences between chunking in narrative memory and working memory, and to determine whether they involve similar brain regions and mechanisms. Overall, the roles of different brain regions in narrative memory compression within the broader memory system and their interactions remain unclear.

Beyond understanding the neural mechanisms of narrative memory compression, characterizing these behavioral transformations may also have future implications for understanding experience memory impairments and developing rehabilitation interventions. Memory impairments can substantially affect individuals’ ability to remember everyday experiences and navigate daily activities and social interactions, which is a condition that influences a large group of individuals with psychiatric disorders (e.g., schizophrenia, post-traumatic stress disorder, anxiety disorders, alcohol use disorder, and depression), neurodevelopmental disorders (e.g., autism spectrum disorder), neurological disorders (e.g., Parkinson’s disease, and Huntington’s disease) ***(Zalla et al., 2002; Kandel, 2006; Kandel et al., 2021)***, and age-related cognitive changes ***(D. C. Park & Schwarz, 2000; Craik & Salthouse, 2008)***. The narrative memory behaviors characterized from healthy participants in our work could function as a baseline of effective memory to compare with memory performance of older adults and individuals with memory impairments. Inspired by the therapy to improve narrative memory with sharper and cued event boundaries ***(Peretz, 1989; Speer et al., 2007; Zacks & Swallow, 2007)***, this work could possibly inform the design of future memory-support interventions by cuing the salient features to improve narrative memory. Prioritizing salient elements within complex experiences may facilitate efficient chunking and retention of important information, potentially improving memory for everyday experiences and supporting independent living and quality of life among individuals with memory impairments. Further research and a better understanding of the underlying neural mechanisms will facilitate the translation of these findings into clinical applications.

## Conclusion

In conclusion, we studied how narrative memory is represented in a compressed form in human recalls, which contained fewer units but still preserved the key meaning to retell the narrative. We established the narrative compression phenomenon using nonlinear dimensionality and semantic distance of clause pairs in the embedding space. We further explained the narrative compression behavior by two complementary transformations of information: extractive selection and chunking. We showed that extractive selection occurs at lexical, syntactic, pragmatic and semantic linguistic levels. This transformation differentiates retained from omitted narrative content, which functions to preserve central narrative content. With the extracted content, chunking further compressed a substantial portion of them into a more compact form. This many-to-one chunking varied substantially across participants, but agreement is observed among participants at fine-grained scales. Finally, we proposed a new theoretical framework to unify the two narrative memory compression transformations in a sequential and bifurcating way, which can guide future research of narrative memory.

## Acknowledgments

We thank Dr. Tankut Can for the research project, scientific inputs and methodology guidance. We thank Dr. Gordon Berman, Dr. Shella Keilholtz and Dr. Anya Ivanova for their valuable discussions on this study and constructive feedback on the manuscript. We also thank Megan Bishop for helpful feedback on the manuscript, and Matt Day, Dr. Kanishk Jain, and Roberto Avalos for their thoughtful comments on the presentation of this work.

## Code and Data Availability Statement

The analysis codes used to reproduce the main figures, and the dataset of narratives and recalls ***(Georgiou et al., 2025)***, are available at: https://github.com/research-code-boop/structured-compression-in-narrative-memory/tree/main

## AI Disclosure

ChatGPT was used to provide editing lists regarding the language accuracy, fluency, terminology precision and formatting of the manuscript. ChatGPT API model 5.0 was used in prompt-guided methods of the manuscript. Claude was used to refractor and organize most codes written by the author. The code for the heterogeneity analysis was developed with assistance from Claude and subsequently reviewed and verified by the author. Claude was also used to generate conceptual illustration figures in the manuscript based on research ideas of the author.

