## Supplementary Material for "Structured Compression of Narrative Memory through Extractive Selection and Heterogeneous Chunking"

### Appendix

### 1 Narrative Examples

**Narrative 4 - Triplett_v1: Rookie**

Back in the days when I was a rookie in the police force, the Chief was a veteran. He had caught a notorious criminal – or had been awarded for bravery. But he had – a young daughter. And in those days I was a fitness enthusiast. And it seemed she was trying to impress me. I never observed it. Truth is I wasn't very fond of her because she was – She was a charming girl until she opened her mouth. She was a chatterbox. Goodness, she could talk. Then she left a message one day saying she was going to run away because he was always scolding her about me. He arrived at my apartment. Big intimidating look on his face. I managed to calm him down. and proposed “Well we'll search for her and if we can't locate her well you can – do whatever you think is right.” I was strategizing. So he accepted my offer. And we went to where they found her scarf – near a park. and we traced down a little more and we couldn't locate her. And returned – it was a police station – she was sitting on a chair with a book in her hands. She hadn't run away. But – nevertheless – that resolved the issue for that day. But that evening the deputy, Frank Mitchell, said “You better transfer and leave because that old man never forgets anything once he gets it into his mind.” And I did. I transferred. and left. That was the end of my rookie year.

**Narrative 6 - Panic**

Well, I was at work one day and I was doing my usual job - working on the warehouse floor, stocking boxes and organizing merchandise. I had been working for a few hours and it was getting late. I had been feeling a bit strange, a bit lightheaded, but chalked it up to hunger and not having eaten yet that day. But then, as I was walking around the warehouse returning items to their proper places, I started to feel a strange tightness and pressure in my chest. I stopped what I was doing and leaned against a nearby wall for a bit, but the pressure only got stronger. And I could feel my heart pounding in my chest. Next thing I know, I started seeing spots and I could feel sweat dripping down my forehead and my arms. I tried to take some deep breaths, but I just couldn't catch my breath. I was really scared and didn't know what to do. Suddenly I heard a voice coming from across the warehouse. It was the manager, who had seen me and called out to me - it seems someone had noticed me and was checking to see if I was alright. I tried to yell back that something was wrong, but I couldn't find my voice. The manager started walking towards me and I could feel my world going dark. I started to drop to the ground, but luckily the manager got to me in time and caught me just before my legs gave out. He took me to the staff room and sat me down in a chair. He asked me questions about what was wrong and what happened. He got me a glass of cold water and told me to rest for a bit. After a few minutes, the pressure in my chest slowly eased up and I started to feel better. It turned out I had been having a panic attack, but I escaped from the situation with the help of the quick action of the manager. It was never a fun experience, but it really could have been much worse, and it taught me to check in with myself and make sure to properly rest and eat to avoid further episodes.

The remaining ten narratives are provided in ***Supplementary Materials 4***.

### 2 Supplementary Results

#### 2.1 Geometry of High-dimensional Embeddings and Compression Behavior: Finite-Sample Effects and Predictive Value of Effective Dimensionality

The normalized effective dimensionality does not follow a linear relation with the narrative length (***Figure 1B-2***). We further examined whether a nonlinear relation exists with the narrative text, and plotted them in a log-log scale (***Figure S1A-1***). The narrative text from five different datasets ***(Georgiou et al., 2025; Lukin et al., 2017; Nastase et al., 2021; Saldias & Roy, 2020)*** all follow a log-log relation (power law) with the story length, segmented by GPT prompt as in 3.1. Other text types, such as argumentative articles, technical articles and wikipedia pages (from open source datasets), show a lower effective dimensionality than narratives at the same text length (***Figure S1A-2***). The second type of text requires logically connecting neighboring clauses and writing around central ideas, so their effective dimensionality might be lower than narratives telling stories. However, we observed strong finite-sample effect in the

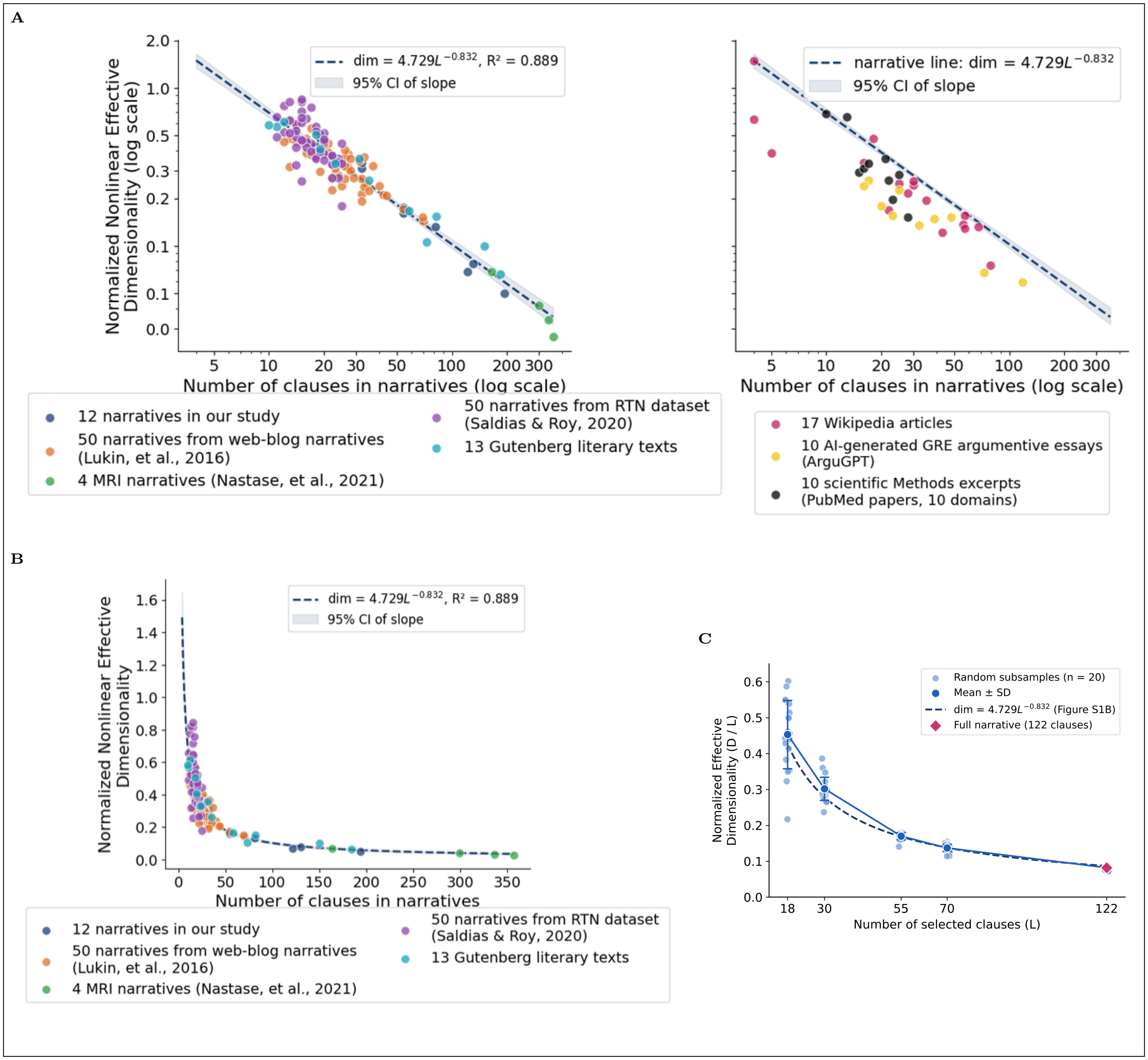


**Figure S1: Description of the effective dimensionality with narrative length.** The dimensionality follows a power law with the narrative length, which decreases rapidly for narratives of 0-30 clauses and approaches zero slowly for longer narratives.

power relation between effective dimensionality and narrative length (***Figure S1C***). We randomly chose a subset of $\{18, 30, 55, 70\}$ clauses from narrative ten with totally 122 clauses. For each target subset length, 20 random subsamples were drawn. The mean effective dimensionality at each subsample closely matches with the power law curve from ***Figure S1B***. Although we observed variations from different text (***Figures S1B-S1C***), and differences of the power law in story text and technical text (***Figure S1A***), the power-relation of D with text length L was strongly influenced by the finite-sample effect.

We next examined whether adding dimensionality $D$ improved the fit to mean recall length $L'$ relative to a model containing a linear effect of narrative length $L$. We compared two nested linear regression models fitted to the twelve narrative means:

$$
\begin{aligned}
\text{Model 1:} \quad & L' = \beta_0 + \beta_1 L + \varepsilon, \\
\text{Model 2:} \quad & L' = \beta_0 + \beta_1 L + \beta_2 D + \varepsilon.
\end{aligned}
\tag{1}
$$

where model 1 explained 88.79% of the variance (adjusted) in mean recall length L', and model 2 explained 92.12% of the variance (adjusted). The residual sum of squares ($RSS$) measures the total squared difference between the observed values and the fitted values of a regression model. $RSS_1$ of model 1 is 49.41, and the $RSS_2$ of model 2 is 31.29, with 36.67% reduction. A nested-model F-test assessed whether adding $D$ improved the fit to $L'$:

$$
F = \frac{(RSS_1 - RSS_2)/q}{RSS_2/(n - k_2 - 1)} \tag{2}
$$

where q is the number of predictor added ($q = 1$), n is the number of narratives, $k_2$ is the number of predictors in model 2, and $n - k_2 - 1$ is the residual degrees of freedom in model 2. The statistical test indicated that including dimensionality significantly improved the model fit ($F(1, 9) = 5.21$, $p = .048$). This comparison evaluates the additional contribution of $D$ relative to a linear dependence on $L$; it does not exclude nonlinear length dependence as an explanation for the improvement. Leave-one-out analysis showed a trend of improved predictive performance after including $D$ in eight of the twelve narratives, although only two improvements were statistically significant. This suggests that dimensionality's additional predictive value beyond narrative length was limited and varied across narratives.

We also examined the association using a different normalization, dimensionality estimator, and pretrained sentence-embedding model. To illustrate the possible effect of a shared denominator, the covariance between $D/L$ and $L'/L$ can be written as:

$$
\operatorname{Cov}\left(\frac{D}{L}, \frac{L'}{L}\right) = \mathbb{E}\left[\frac{DL'}{L^2}\right] - \mathbb{E}\left[\frac{D}{L}\right] \mathbb{E}\left[\frac{L'}{L}\right] \tag{3}
$$

As an illustrative null, suppose that $D$, $L'$, and $L$ are mutually independent and positive, that $L$ is nonconstant, and that the relevant moments are finite. Under these assumptions, the shared denominator induces positive covariance:

$$
\operatorname{Cov}\left(\frac{D}{L}, \frac{L'}{L}\right) = \mathbb{E}[D]\mathbb{E}[L'] \operatorname{Var}\left(\frac{1}{L}\right) > 0 \tag{4}
$$

These independence assumptions are illustrative; in the present data, both dimensionality and recall length covary with narrative length. We also examined the association between $D/L$ and unnormalized recall length $L'$. This association remained strong (***Figure S2***; ; $R^2 = .91$, 95% CI [.83, .97]; mean Pearson $r = -.96$, 95% CI [-.98, -.91]; $p < .001$; 10,000 bootstrap resamples). The result shows that the association is not restricted to the comparison of two normalized quantities, but it does not rule out their common dependence on $L$.

Regarding the validation using maximal likelihood estimator (MLE) dimensionality method, the method helped account for potential inaccuracies in the GP method arising from small sample sizes. The correlation is robust and presented in ***Technical Detail 3.2; Figure S15***, allowing direct comparison with the GP method. Lastly, the validation using an alternative pretrained transformer-based sentence-embedding model shows that the correlation is robust, presented in ***Technical Detail 3.1; Figure S12B***.

In summary, the association between normalized dimensionality and behavioral compression was robust to the alternative embedding model and dimensionality estimator examined. Its independent predictive contribution beyond narrative length remains uncertain.

#### 2.2 Extractive Selection: Recall Rate of Other Grammatical Phrases, Different Noun Phrase Types, and the Relation with Parsing Tree Distance to the Root

Some other grammatically phrase types were extracted with regular expressions in ***Appendix 3.4***. ***Figure S3*** shows that the prepositional, adverb, adjective, and adverbial phrases were recalled at rates of 25.36%, 25.88%, 22.27% and

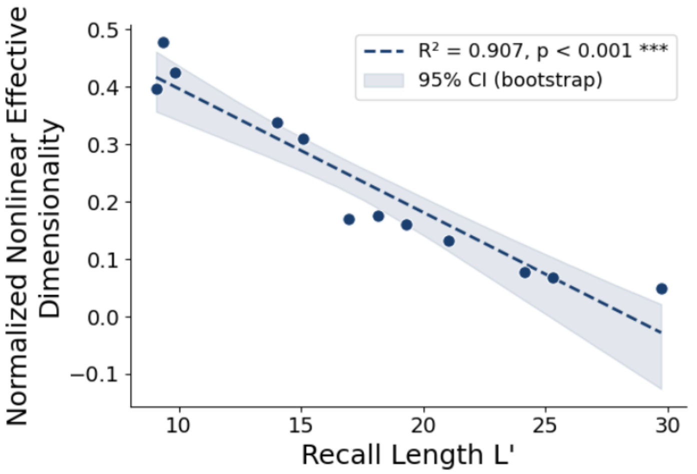


**Figure S2: Correlation between dimensionality and recall length**. The shared denominator L was removed from data in the x axis, and the correlation between normalized dimensionality and recall L' was still strong.

17.63%, which were higher than the verb-noun phrases (repeated-measures ANOVA, FDR-corrected $p < .001$). They were not significantly different from each other (FDR-corrected $p > .05$), but the prepositional and adverb phrases showed greater variation in recall rate among narratives, with a 95% confidence interval for the slope overlapping the range observed for noun and verb recall level. Verb-noun and infinitive phrases were recalled with a rate 2.44%, suggesting that these structures are frequently omitted, producing more compact clauses. In these extra phrase types, some of their regular expressions have to include nouns or verbs to differentiate them from a single preposition or infinitive. Therefore, their recall rate might be inflated. Additionally, calculating recall rates within grammatical categories does not capture transformations from one grammatical type to another grammatical type. Thus, a lower recall rate could partly reflect changes in phrase types rather than omission of the content. For example, “the angry man left” may be recalled as “the man left in anger,” where the adjective “angry” is replaced by the noun “anger”. However, such cross-category transformations did not appear to be prevalent in the human recall dataset.

Additionally, we used dependency parsing to identify the grammatical functions of noun phrases within each clause. Noun phrases were classified according to their grammatical functions as subjects, direct objects, passive subjects, objects of prepositions, or predicate attributes. Examples include the passive subject in “the cat is chased,” the object of a preposition in “on the table,” and the predicate attribute in “he is a teacher.” ***Figure S4*** shows the recall rates of these noun-phrase subtypes.

Recall rates for the noun-phrase subtypes were not significantly associated with narrative length (linear regression, $p > .05$). These results suggest that noun-phrase retention may depend more strongly on contextual importance than on grammatical subtype. A repeated-measures ANOVA found no statistically significant difference in recall rate among noun-phrase subtypes ($p > .05$, generalized $\eta_g^2 = .31$).

Additionally, we measured the dependency distance of each noun phrase to the root of the parsing tree of the clause. Longer distance to the root of the clause tree might demand higher cognitive load to process the phrase ***(Gibson, 2000)***. However, we did not observe higher rate of recall for noun phrases close to the tree root (***Figure S4B***).

#### 2.3 Extractive Selection: Gist Clauses

Figure 2C shows that the recall rates for noun and verb phrases were significantly higher (44.5% and 49.5%) than the adjective phrase (22.3%; repeated-measures ANOVA, FDR-corrected $p < .001$). The causal gist clauses had a mean recall rate of 48.5%, compared with 30.5% for non-gist clauses. The overall clause recall rate was 35.7%. The gist and non-gist clauses were categorized by the GPT model as in ***Appendix 3.5***, and verified by human annotators to yield comparable recall-rate patterns (***Appendix 3.5***). This pattern indicates different retention of gist and non-gist clauses in narratives by humans. However, we found no clear evidence that the number of gist clauses or the recall of gist clauses varied with the narrative length ($p > .05$, $R^2 = .13$, 95% CI [.00, .50]). This result of gist prioritization is consistent with findings from ***Lee and Chen (2022) and Trabasso and Van den Broek (1985)***. Figure S5A gives an example of the causal organization of a narrative, with manually identified gist clauses represented as the main trunk nodes of a tree graph and non-gist clauses as leaves without a specified ordering. The result of recall rates was consistent with gist selected from a GPT-prompt method in ***Appendix 3.5***.

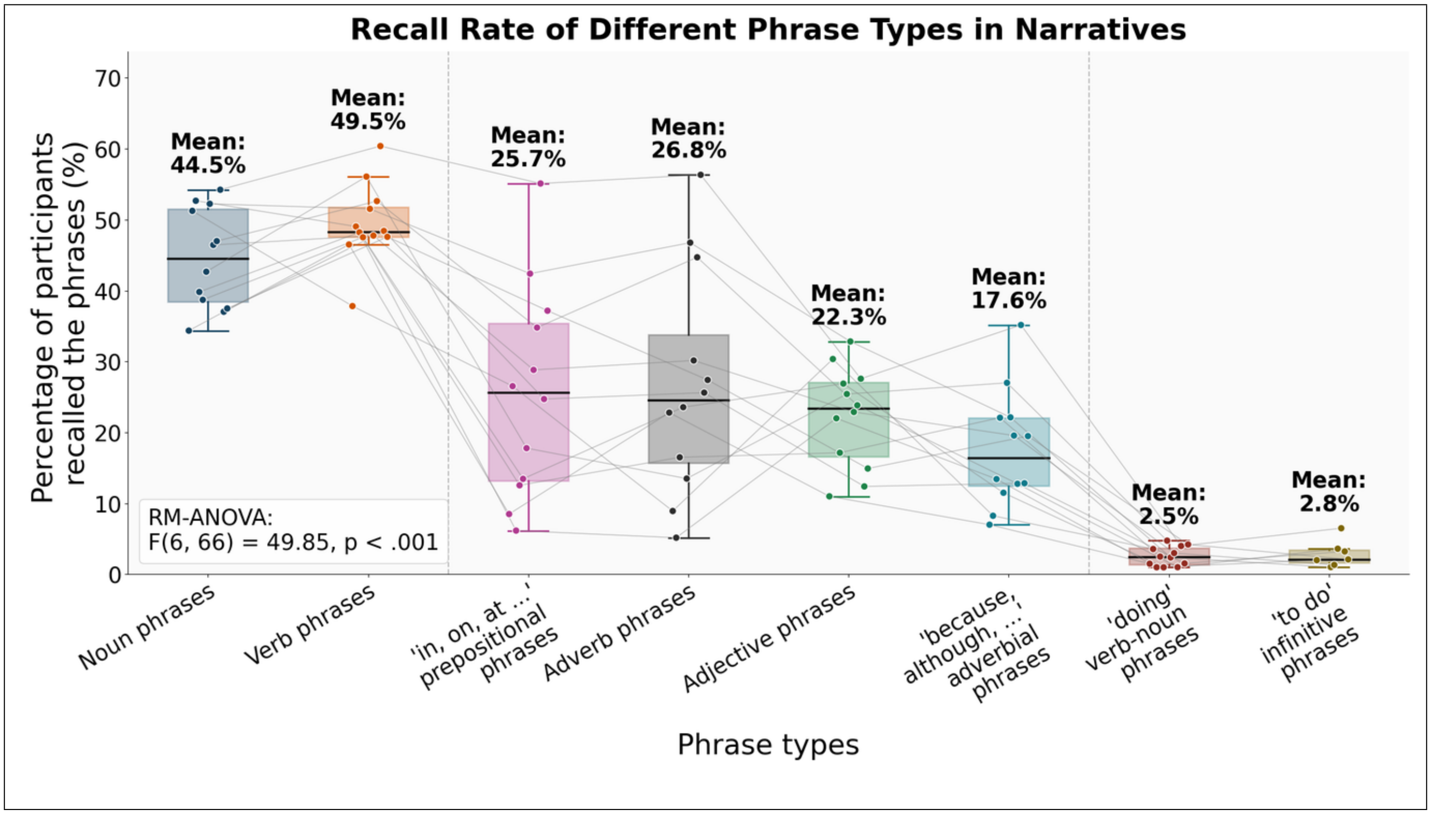


**Figure S3: Recall rates of other grammatical components in narrative memory.** (1) Noun and verb phrases are recalled at substantially higher rates ($\sim 50\%$) than other phrases (corrected $p < .001$) (2) Prepositional, adverb, adjective and adverbial phrases have recall rates of approximately 20%, which are higher than VN phrases (corrected $p < .001$). (3) Verb-noun and infinitive phrases are recalled with a rate 2.44 %, suggesting that clause structure is tightened during recall. Infinitive phrases do not appear in all narratives, and their recall rate is low in narratives where they occurred.

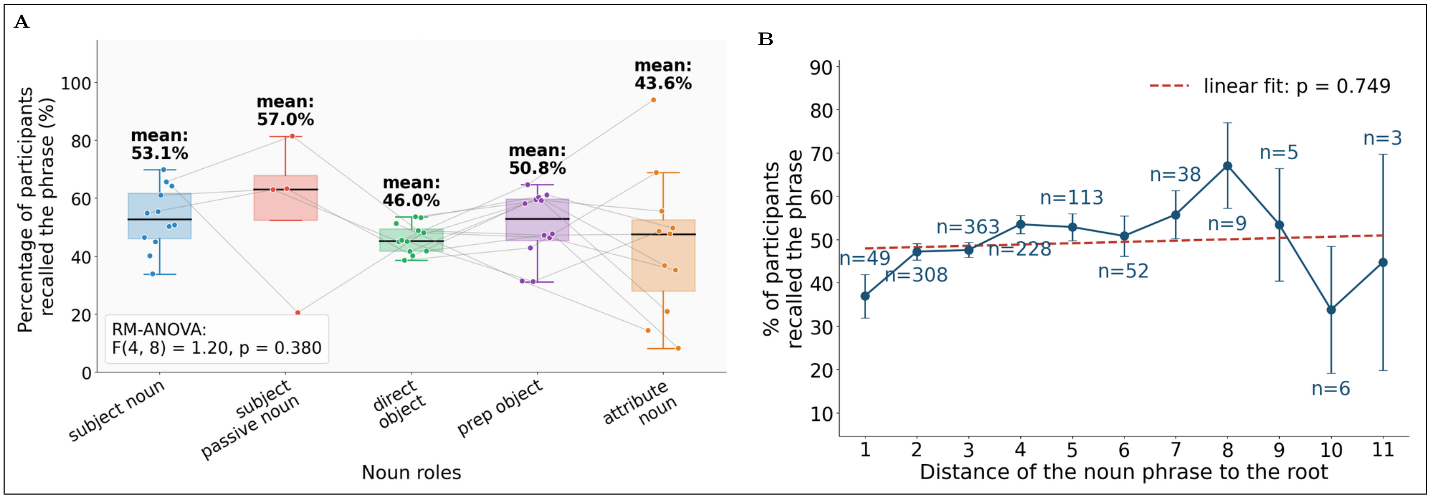


**Figure S4: Recall rates of noun-phrase subtypes.** Recall rates varied substantially across narratives, but the mean recall rates did not differ significantly among noun-phrase subtypes. (a) Recall rate by noun-phrase subtype. (b) Recall rate by syntactic distance to the dependency-tree root.

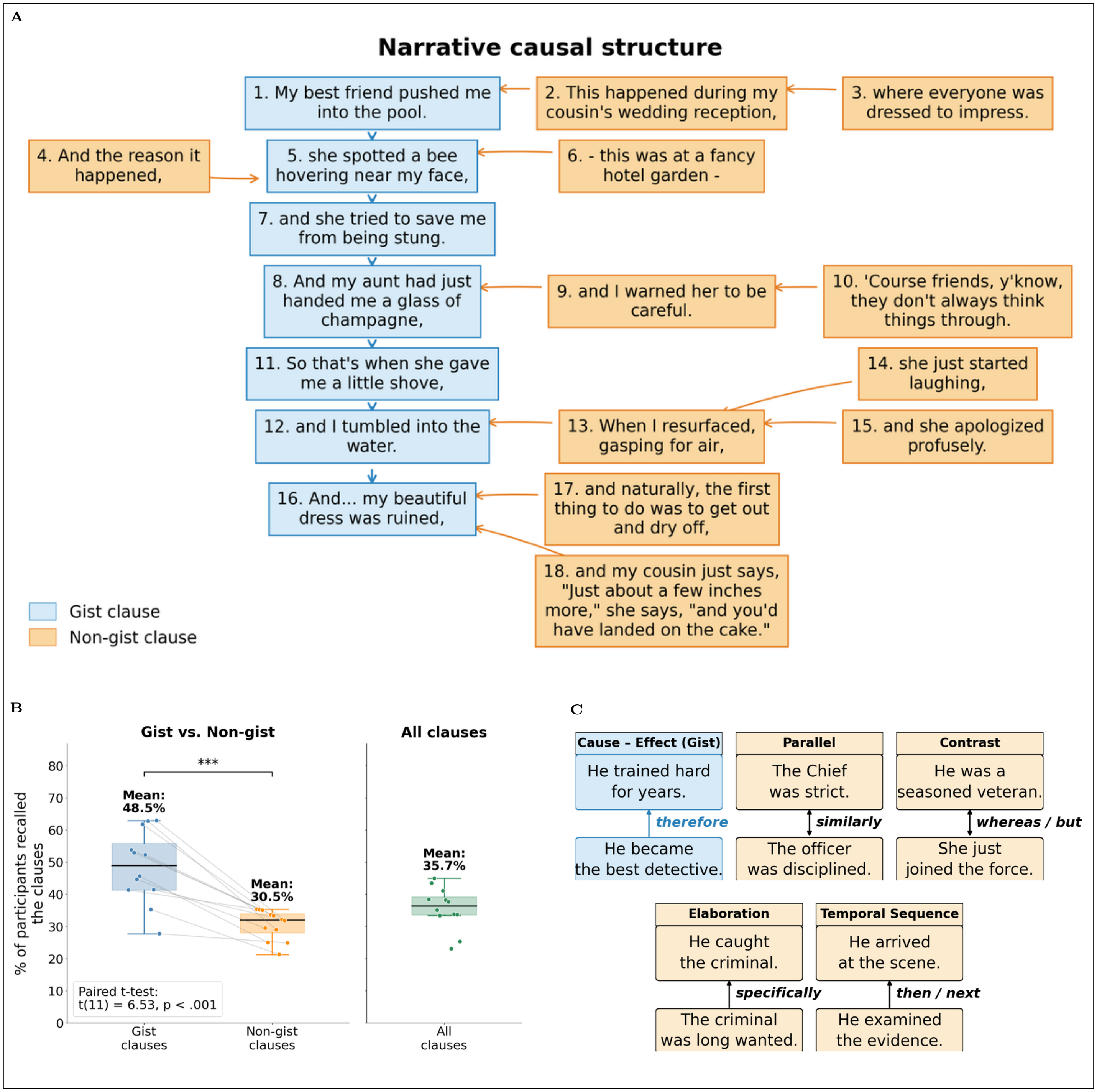



**Figure S5: Higher recall rates for gist than for non-gist clauses.** **(A)** The gist clauses are marked as the trunk of a tree graphical network, as an example from narrative 2. **(B)** The overall recall rate of gist clauses was above that of non-gist clauses. The standard errors of the recall rate of each narrative ranged from 1.45% to 3.10% for gist, and 1.26% to 3.03% for non-gist. **(C)** Typical pragmatic clause types from linguistics.

#### 2.4 Extractive Selection: Profiles of PCA-aligned Clauses

Across narratives, the mean ratio of PCA-aligned clauses with above-average recall rates to those with below-average recall rates was $2.13 : 1$. PCA-aligned clauses only showed an overlap of 23.2% with the identified gist clauses. Unlike gist clauses, PCA-aligned clauses did not necessarily encode causal structure. Instead, they often represented central semantic content that may support narrative recall, or potentially experience-related narrative details that were particularly salient to readers. The PCA-aligned clauses exhibited three general patterns.

A few narratives (i.e. Narrative 1 and 10) showed a high concentration of PCA-aligned clauses with above-average recall rates (***Figure S9A-1 and S9A-2***). Some principal-component directions captured a recognizable narrative topic. For example, the first principal component of Narrative 10 was aligned with a large number of clauses related to hunting (***Figure S9B***), but the recall rate of this specific PCA is the average of all such matched clauses. This pattern resembles semantic directions associated with word groups in the high-dimensional embedding space, such as ”food” and ”cultural elements”, previously identified using independent component analysis ***(Yamagiwa et al., 2023)***, whereas the present PCA analysis identified such directions at the clause level. However, clearly interpretable topic-related directions were observed disproportionally for only a subset of topics and narratives.

Most narratives showed a distribution similar to that of Narrative 6, with more PCA-aligned clauses above the narrative-specific mean recall rate than below it (***Figure S9A-3***). Among the below-average clauses, most had recall rates close to the narrative mean, whereas relatively few had very low recall rates. The example clauses aligned with each PCA direction were small in number but represented central ideas such as ”illness”, ”prayer”, and ”recovery” in the narratives (***Figure S9C***). Preferential retention of clauses representing these key ideas may contribute to effective compression of narrative information, corresponding to the idea that the PCA directions are effective information compression axes that capture most variance of all embeddings ***(Jolliffe & Cadima, 2016)***.

PCA alignment might not effectively identify the meaningful and prominently recall clauses in some narratives. PCA alignment identified relatively few characteristic clauses in Narratives 2 and 4 (***Figure S9A-4***). In Narrative 4, only one clause was aligned with all retained signal principal components; Narrative 2 contained two PCA-aligned clauses.

Thus, although PCA alignment captured meaningful structure in the high-dimensional semantic space, its coverage varied across narratives. The proportion of signal PCA vectors among all clauses was analyzed in ***Figure S6***. The proportion of signal PCA vectors ranged from 9% to 22% across the 12 narratives in our dataset ***(Georgiou et al., 2025)***, with a smaller proportion in longer narratives following a power law (***Figure S6B***). The recall rates of PCA-aligned clauses were not associated with proportion of PCA-aligned components or narrative length ($p > .05$, $r = .02$), but the recall rates of non-PCA-aligned clauses increased for shorter narratives (Linear regression, $p = .005$, $r = .75$). Therefore, ***Figure S6A*** shows the salience of recalling the PCA-aligned clauses was significantly larger for longer narratives from the non-PCA-aligned clauses. Future analyses could examine whether nonlinear dimensionality-reduction methods could identify additional semantic structure not captured by PCA (a linear method) for the highly-nonlinear narrative embeddings ***(Li & Jurafsky, 2015; Saxe et al., 2019)***.

#### 2.5 Chunking: Three Types of Chunks

We further investigated the multi-clause chunks. We proposed three types of chunks observed in participants’ recalls in ***Figure S7A***. We further used a GPT-based, prompt-guided method to assign the recall clause mapping to more than one narrative clause to one of the chunk types, with respect to the recall’s relation to all the narrative clauses included (***Appendix 3.8***). The assignment was checked with human annotations during prompt design (***Figure S22B***). The proportion of the three chunk types can illustrate the dominant forms of chunks.

The composition of these three types of chunks in participant recalls was shown in ***Figure S7B***. Approximately 60.4% of chunks belong to type 2, and 34.4% of chunks belong to type 3. This proportion is an approximation that might fluctuate with better GPT prompt designs (***Appendix 3.8***). We conclude that most chunks observed in recalls were from the ”breaking and recombining” integration (type 2), accompanied by a considerable amount of abstraction chunks (type 3).

#### 2.6 Chunking Heterogeneity: Empirical Data Matched with a Random Tree Model rather than a Topic-centered Tree Model

We compared empirically observed chunking size distribution built from cosine matching with predictions from a random hierarchical tree model of memory ***(Zhong et al., 2025)*** and a topic-centered tree model with the first layer of the tree formed by topic chunks generated from kmeans clustering method or GPT-based prompt topic method (***Appendix 3.11***). The two models generated chunk distributions based on recursive partitioning of narrative elements. The random

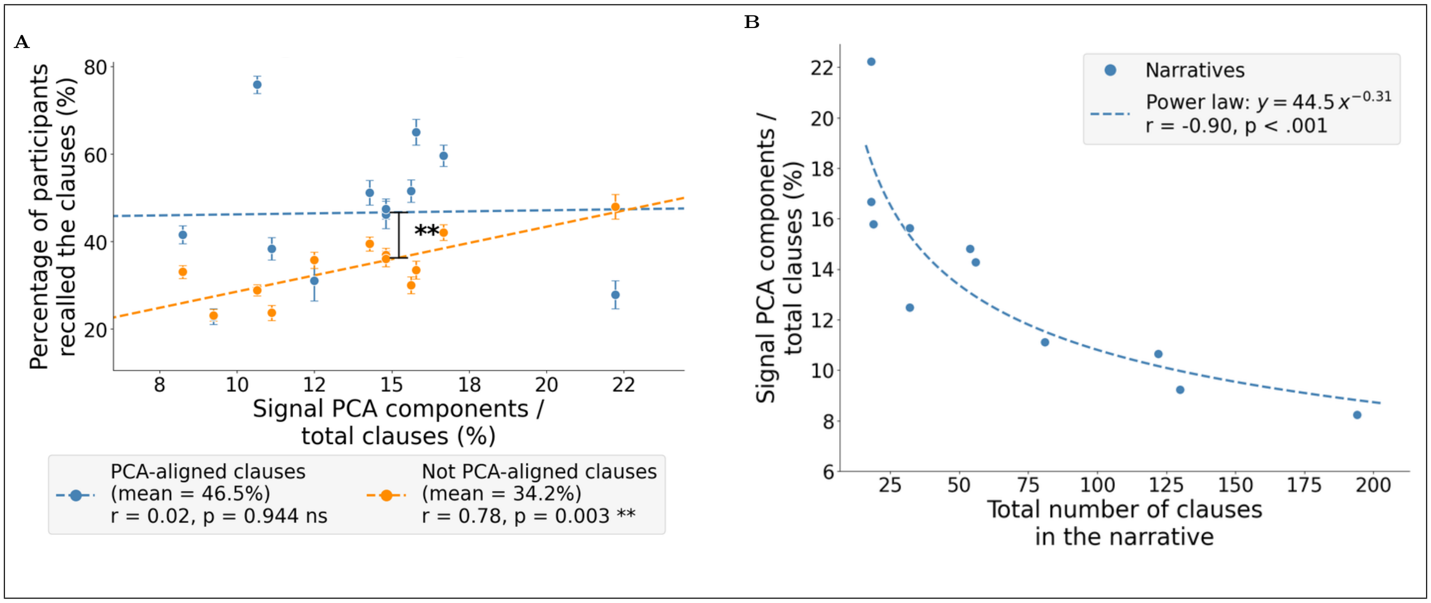


**Figure S6: PCA-aligned clause selection depends on narrative length. (A)** The difference of recall rates between PCA-aligned and non-PCA-aligned clauses reduced in shorter narratives. PCA directions effectively selected salient clauses in memory for longer narratives. **(B)** The proportion of signal-PCA-aligned clauses over all clauses followed a power decrease relation with the narrative length. Thus, short narratives had a higher proportion of PCA-aligned clauses.

tree model branches the parent nodes into four child nodes randomly, with four being the average working memory capacity to hold chunks ***(Cowan, 2001)***. The branching to a depth of four best matched with the empirical data.

The topic-centered tree model has a different layer of topic clusters (***Fig. S8A-2***). These topic centroids provide candidate higher-level units that may guide chunk formation. The topic layer is then branched randomly into individual recall units. The final layer chunk statistics, including the number of chunks, and chunk size distribution (***Appendix 3.11***), from the two tree models were compared with empirical data (***Appendix 3.8***) to evaluate whether chunks form around shared narrative topics.

Although the amount of chunking changes systematically, the precise chunk segmentation is heterogeneous. As shown in ***Figure S8***, the empirical chunk statistics in the red curve agreed with the random chunking model (black curve). The blue curve represents statistics generated by the topic-centered chunking model, which is outside the standard deviation region of the empirical data for most of the narratives. The curve shape against the empirical distribution was compared by parametric paired-samples $t$-test (mean difference = 0.23, 95% CI [0.05, 0.40], $p = .0166$, Cohen's $d = 0.81$). The number of chunks from the random tree was closer to the empirical data than the topic-centered chunking tree (parametric paired-samples $t$-test, mean difference = 9.42, 95% CI [4.35, 14.50], $p = .0018$, Cohen's $d = 1.18$). Comparisons using Akaike Information Criterion (AIC) and Bayesian Information Criterion (BIC) test showed that the topic-centered model had a higher value (1897.16 and 1969.41) than the random model (smaller is better). Kullback–Leibler (KL) divergence quantifies the difference between two probability distributions, and ***Figure S8C*** shows a larger KL divergence from the topic-chunking tree to the empirical distribution than the random tree. Therefore, the random model fit the data better.

The result indicates that the chunking might not have a global population-level structure, though individual structures can still exist. Participants showed personal preferences with different parts of each narrative. They therefore retained different events and details disproportionally within each narrative, resulting in substantial variation in chunk composition across individuals.

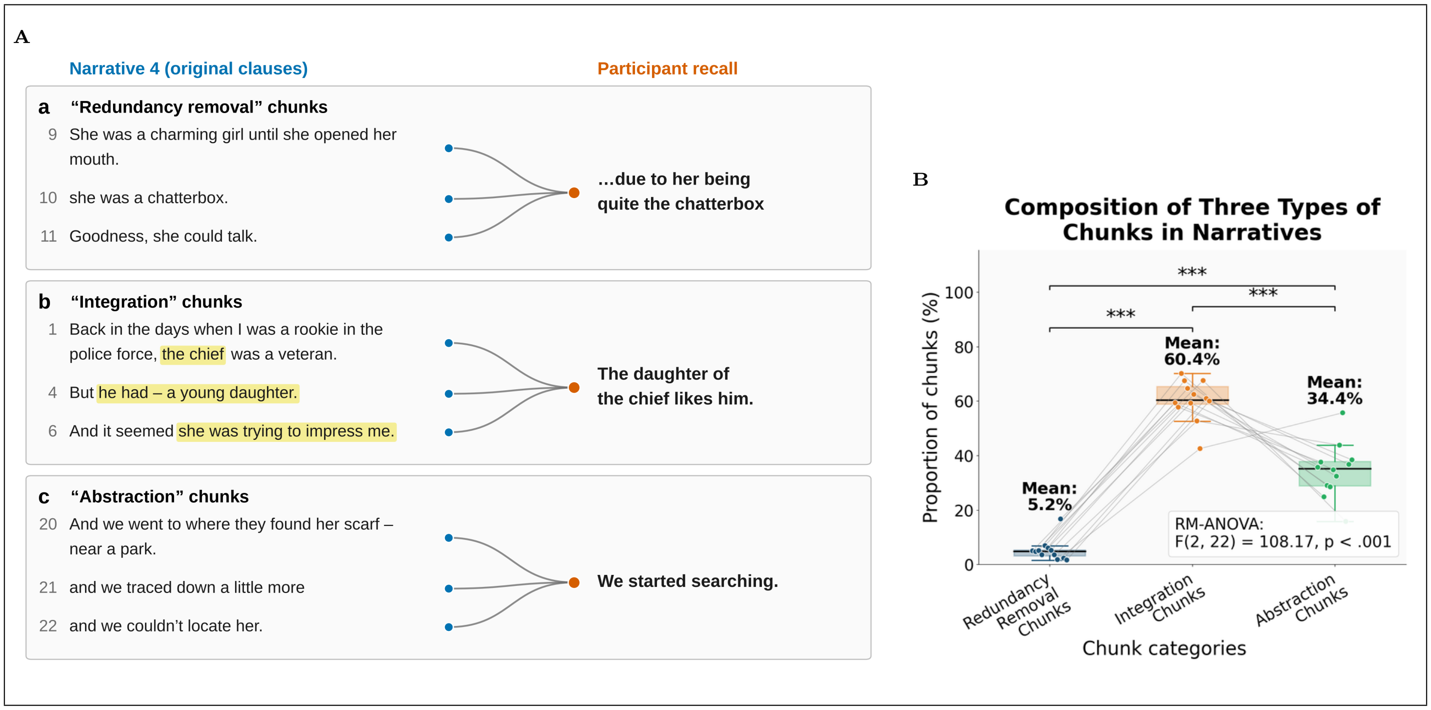



**Figure S7: Chunk types and their composition. (A)** Three types of chunks observed in participant recalls. **(B)** Type 2 ”integration chunks” account for 60% of chunks including more than one narrative clauses, and type 3 ”abstraction chunks” account for 35%. Only 5% of chunks are type 1 ”redundancy removal”. The standard errors of the proportion of each chunk type ranged from 0.005% to 0.030% for type 1, 0.02% to 0.06% for type 2, and 0.02% to 005% for type 3.

### 3 Technical Details

#### 3.1 General: Data Preprocessing and Representation

The narratives and participants’ recalls were segmented into linguistic clauses $\{c_1, c_2, c_3, ...\}$ (***Figure S10***) by the GPT-5 model and prompt as in ***Georgiou et al. (2025)***:

**Segmentation Prompt**

Provide a word-for-word segmentation of the following narrative into linguistic clauses, numbered in order of appearance in the narrative:
narrative

Each narrative and recall clause was then encoded using the pretrained transformer-based semantic sentence-embedding model “all-MiniLM-L6-v2”:

$$x_i = f(c_i), \;\; x_i \in \mathbb{R}^d \tag{5}$$

where $f$ denotes the embedding model, and $d$ denotes the dimensionality of the resulting clause embedding.

For each narrative and free recall, the clause embeddings were assembled into a matrix in which each row represented one clause $\{x_1, x_2, ...\}$:

| $Matrix\ D$ | Feature 1 | Feature 2 | ... | Feature $d$ |
| --- | --- | --- | --- | --- |
| $\mathrm{x}_1$ | $D_{11}$ | $D_{12}$ | ... | $D_{1,d}$ |
| $\mathrm{x}_2$ | $D_{21}$ | $D_{22}$ | ... | $D_{2,d}$ |
| ... | ... | ... | ... | |
| $\mathrm{x_n}$ | $D_{n1}$ | $D_{n2}$ | ... | $D_{n,d}$ |

(6)

where the embedding vector has $d = 384$ features generated by the “all-MiniLM-L6-v2” model.

#### Indirect Evidence of Heterogeneity in Chunking

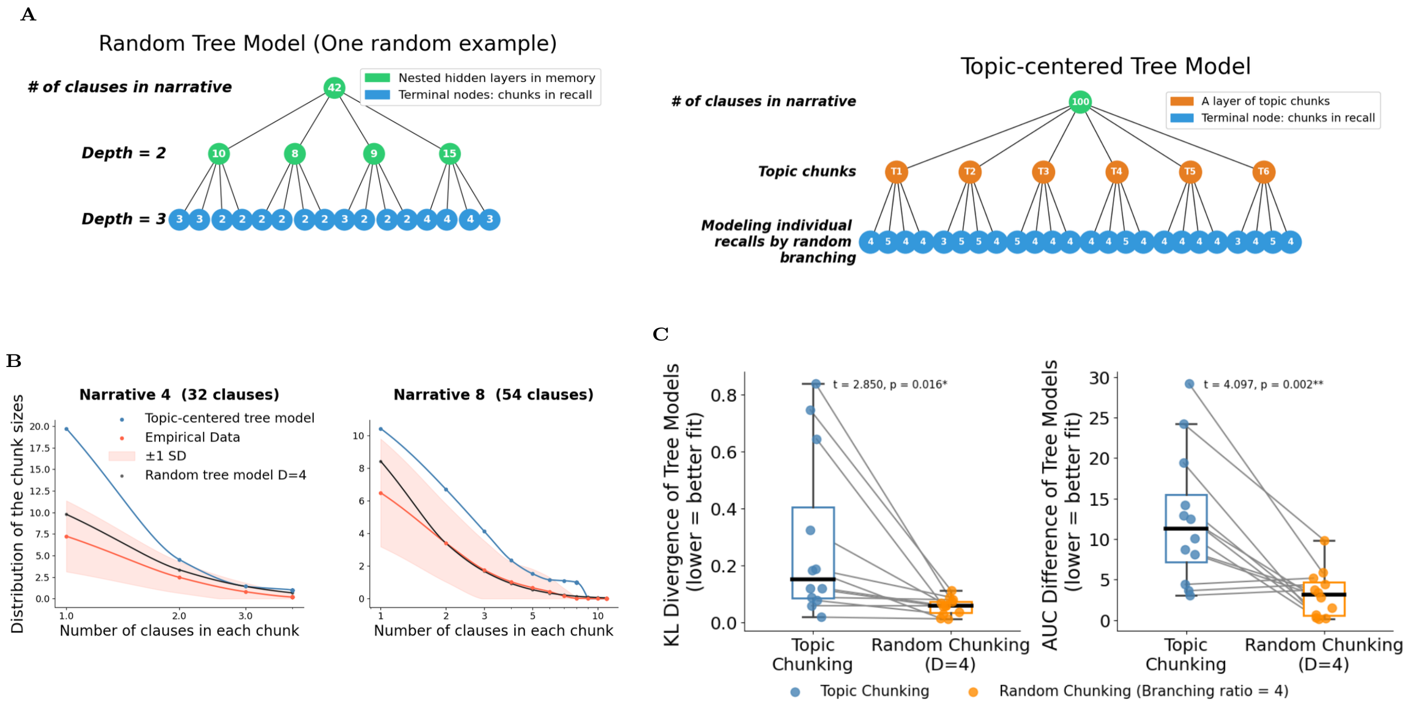


**Figure S8: (a) Two tree models to investigate how chunks are formed**. The left one is the random tree, and the right one is the topic-centered tree model. **(b) Comparison of empirical leaf distributions with predictions from the topic-centered and random chunking models.** The red line is the distribution of chunks from the empirical data. The black line is from the random chunking model. The blue line is from topic-chunking model. The random tree curve is closer to the empirical curve than the topic-chunking tree model. **(c) Characterization of the distribution curves with Kullback–Leibler (KL) divergence and number of chunks.** KL divergence was used to compare the shapes of the topic-centered chunk size distribution against the empirical curve (mean KL divergence = 0.28), and theoretical distribution from random sampling against the empirical distribution curve (mean KL divergence = 0.06). The random chunking model produced a lower mean KL divergence ($p = .02$). The topic-centered model differed from the empirical data by a mean of 12.60 chunks, whereas the random model differed by 3.18 chunks. The random chunking model was closer to the empirical value ($p=.0018$).

**A**

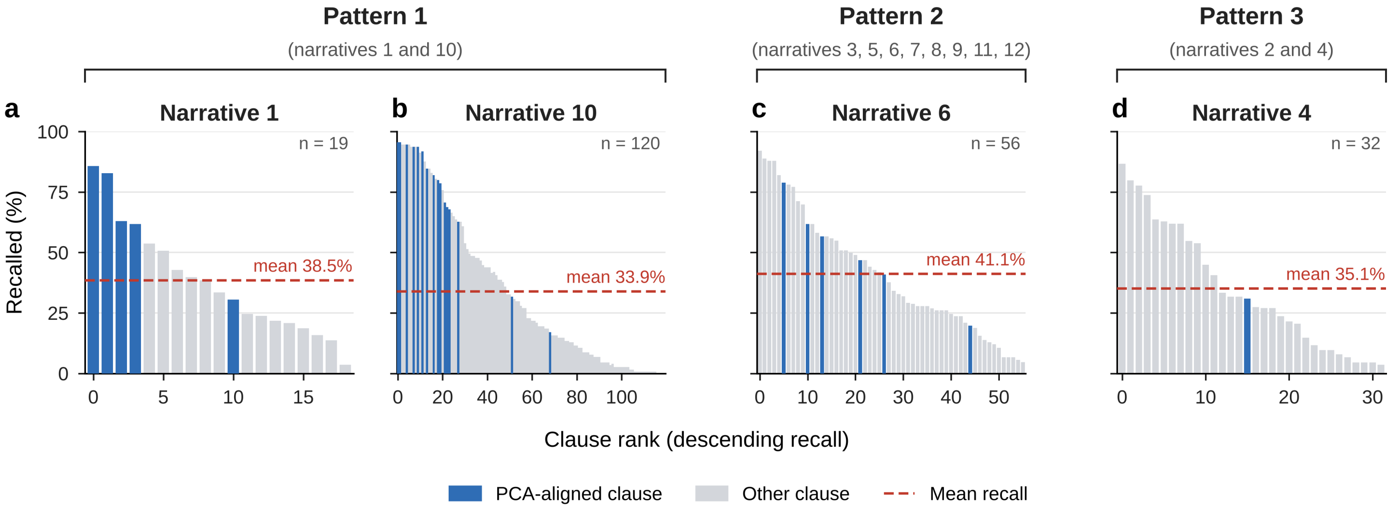


**B**

**Narrative 10**

| PC | Clause | Alignment | Clause text |
| --- | --- | --- | --- |
| 1 | 29 | 0.548 | one of them got the idea they’d like to go bear hunting up in Canada. |
| | 35 | 0.506 | I don’t care anything really much about hunting period, |
| | 36 | 0.654 | let alone bear hunting. |
| | 37 | 0.551 | Be about my luck the bear would wind up hunting me. |
| | 70 | 0.664 | if we don’t go out and hunt some bear … |
| | 73 | 0.551 | ’cause too many people know we’d gone bear hunting, |
| | 74 | 0.514 | and if we come home skunked with no bear they’re really going to give us a bad time. |
| | 122 | 0.506 | they haven’t asked me to go hunting one time since that day. |
| … | … | … | … |

**C**

**Narrative 8**

| PC | Clause | Alignment | Clause text |
| --- | --- | --- | --- |
| 1 | 3 | 0.534 | I had just started my first job at a local bookstore. |
| 2 | 5 | 0.581 | My grandpa, who had been bedridden for almost a year, was at home with my sister. |
| | 26 | 0.506 | I said, “God, I don’t know how to pray properly. |
| 4 | 42 | 0.505 | We became more grateful for the time we had together. |
| | 48 | 0.525 | We cherished every moment we had with him. |
| … | … | … | … |

**Figure S9: Profiles of PCA-aligned clauses.** (a) Distribution of aligned clauses, shown in blue, across clauses ordered by decreasing recall rate within each narrative. (1-2) The first two examples show aligned clauses concentrated among highly recall clauses. (3) The third shows a broader distribution associated with several central ideas. (4) The fourth shows a narrative in which PCA alignment identified relatively little prominently recalled information. (b) Example of clauses aligned with a principal-component direction in a large number and representing a common semantic theme. (c) Example of clauses aligned with multiple principal-component directions in a small number but representing several central ideas in a narrative.

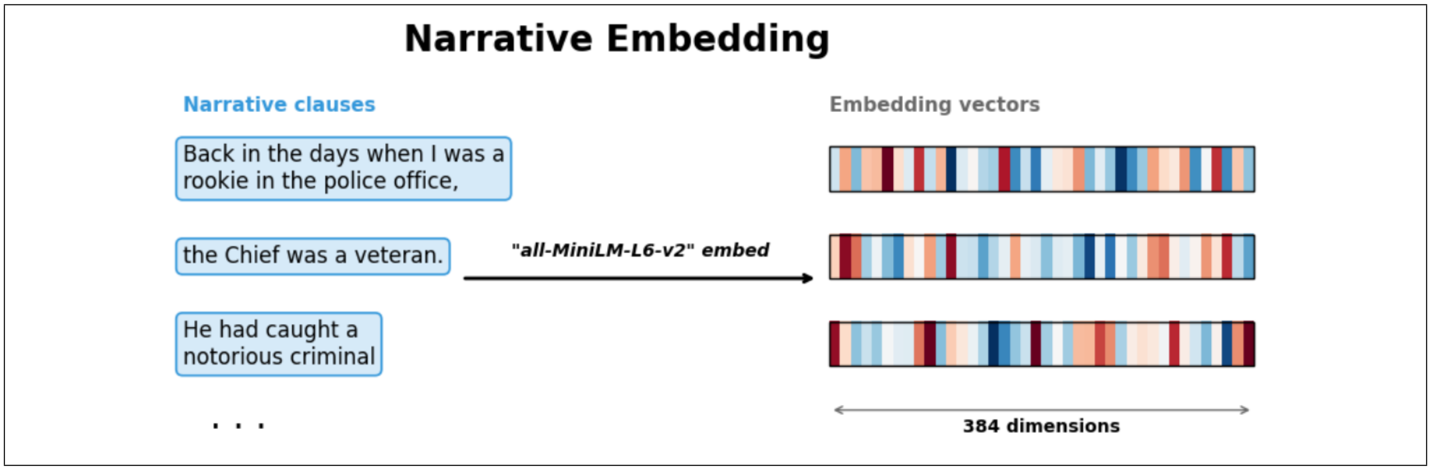


**Figure S10: Converting clauses into embedding vectors.** Each clause in a narrative was encoded as a 384-dimensional vector. The clause embeddings were then combined to form one embedding matrix for each narrative.

Semantic similarity between clause vectors was quantified using cosine similarity:

$$\cos\theta = \frac{\vec{x_i} \cdot \vec{x_j}}{||x_i||||x_j||}. \tag{7}$$

where $x_i$ and $x_j$ are two embedding vectors. $\theta$ ranges from 0° to 180°, and two clauses that are farther apart have a smaller cosine similarity value.

We then defined cosine distance as

$$d(x_i, x_j) = 1 - \cos(x_i, x_j). \tag{8}$$

Under this definition, values closer to zero indicate greater semantic similarity between the two clauses.

The semantic-matching threshold was determined by comparing embedding-based recall probabilities of narrative clauses with human- and GPT-annotated dataset reported by ***Georgiou et al. (2025)***. A cosine angle of 60°, equivalent to a cosine similarity of 0.5, produced the highest agreement with the ground-truth shown in the annotated data, therefore used throughout the study.

We further verified our key finding of chunking compression by manual annotation on the empirical chunk size in the tree model result. The conclusion does not change (***Figure S12A***), which supports the method we used here and the credibility of our conclusion. We also tested the dimensionality result using another pretrained transformer-based semantic sentence-embedding model ”all-mpnet-base-v2”. We obtained a comparable relationship ($R^2 = .91$; ***Figure S12B***).

We evaluated the sensitivity of the word-frequency result and the many-to-one chunking result by varying the matching angle across 55°, 60° and 65°. The test aimed to show the stability of the finding and that the result was not a singular peak at the chosen angle. The test result showed stability of the high-frequency word result (***Figure S30***). The recall rate increased significantly with the word frequency, though the estimated mean recall rate varied with threshold strictness.

#### 3.2 Geometry of High-dimensional Embeddings and Compression Behavior: Effective Dimensionality

Text embeddings are highly nonlinear and they have been observed to distribute on nonlinear and curved manifolds ***(Li & Jurafsky, 2015; Saxe et al., 2019; Shain & Schuler, 2024)***. The linear dimensionality cannot differentiate the human recall behavior L’ from the text length L. Therefore, we estimated the total effective dimensionality of the narrative embedding matrix by the nonlinear Grassberger–Procaccia method ***(Grassberger, 1983, 2007)***. Estimating nonlinear effective dimensionality requires a local estimator that is not restricted to a global linear subspace. The Grassberger-Procaccia (GP) method estimates dimensionality from the scaling relation between local pairwise distances and neighborhood radius.

For a narrative containing $N$ clause embeddings, the correlation sum $C(r)$ was calculated as the proportion of distinct pairs separated by a cosine distance smaller than a radius $r$:

$$C(r) = \frac{2}{N(N-1)} \sum_{i<j} \Theta(r - d_{\cos}(\mathbf{x}_i, \mathbf{x}_j)) \tag{9}$$

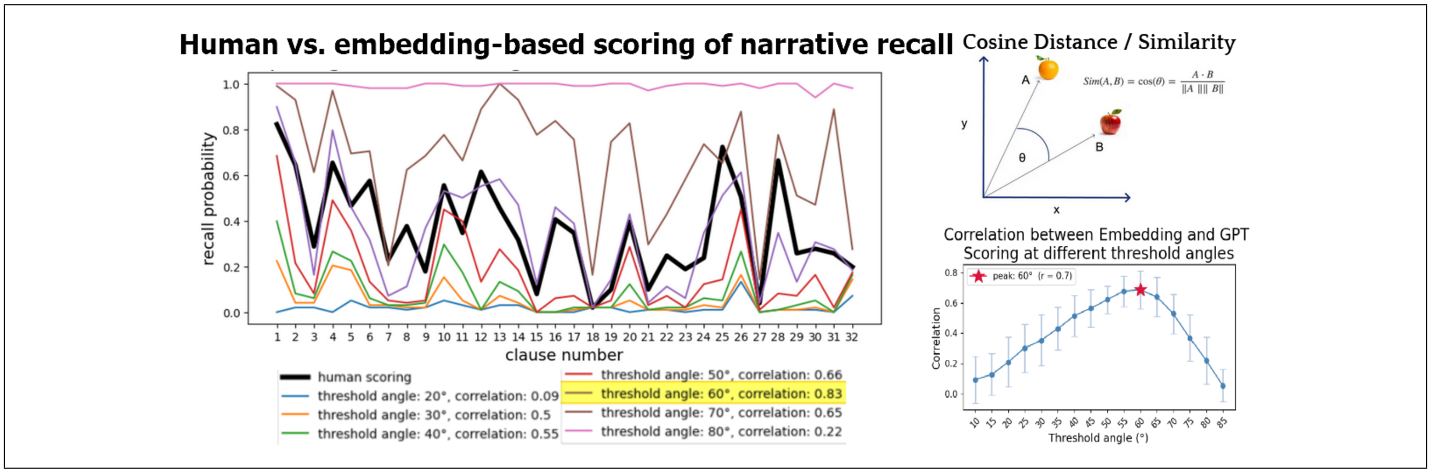


**Figure S11: Correlation of the matching probability curve between narrative and recalls by embeddings and GPT annotations.** (Left) The black line is the ground-truth scoring from GPT matched with humans in the dataset, and embedding scoring at different cosine angles are shown. (Right-up) The cosine distance between two embedding vectors in a high-dimensional space. (Right-down) The mean correlation value between embedding and ground-truth probability curve, which peaks at the angle of 60°. The choice of this similarity threshold is further verified in key results of this paper with matched annotation and pretrained transformer-based semantic sentence-embedding model.

where $\Theta(\cdot)$ is the Heaviside step function that counts point pairs of a distance within the radius r. The separation between two embeddings $x_i$ and $x_j$ is based on their cosine distance.

The method assumes that the correlation sum follows the scaling relation $C \propto r^D$ over an appropriate range of $r$, where $D$ is the correlation dimension. Therefore, $D$ was estimated from the slope of the approximately linear region of the $lnC(r)$ versus $lnr$ curve. The effective dimensionality $D$ estimated for each narrative was then normalized by its number of clauses $N$. We then examined the correlation of normalized effective dimensionality with the behavioral compression ratio and the original narrative length.

The GP method can underestimate intrinsic dimensionality when the number of observations is small ***(Levina & Bickel, 2004)***. We therefore validated the results by repeating the analysis with the maximum-likelihood estimator (MLE) proposed by ***Levina and Bickel (2004)***. The MLE analysis estimates the most probable likelihood to estimate the dimensions of the embedding points, based on the idea of embedding grouping with distance as the GP method. The MLE method is more accurate than the GP method with small sample sizes. The MLE reproduced the strong correlation between normalized nonlinear effective dimensionality and the recall compression ratio ($R^2 = 0.92$, 95% bootstrap CI [0.84, 0.99]; 10,000 bootstrap resamples; ***Figure S15***). Additionally, a leave-one-narrative-out sensitivity analysis of the GP result yielded $R^2$ values ranging from .90 to .95, indicating that the correlation was not driven by any single narrative.

#### 3.3 Extractive Selection: Salience of Word Frequency

For the word-level salience structure analysis, we segmented each narrative and recall into individual words:

$$N_w = \{w_1, w_2, w_3, ...\} \tag{10}$$

$$R_w = \{v_1, v_2, v_3, ...\} \tag{11}$$

where $N_w$ includes words in a narrative, and $R_w$ includes words in a recall. We then removed the stopwords that carry little semantic meaning using the set:

$$S = \{the, is, in, and, a, to, of, ...\} \tag{12}$$

$$N'_w = \{w_i \in N_w \mid w_i \notin S\} \tag{13}$$

$$R'_w = \{v_i \in R_w \mid v_i \notin S\} \tag{14}$$

The remaining words $N'_w$ and $R'_w$ were stemmed to reduce different grammatical forms of a word to a common representation (i.e. “trying” → “tri”, and ”tried” → ”tri”):

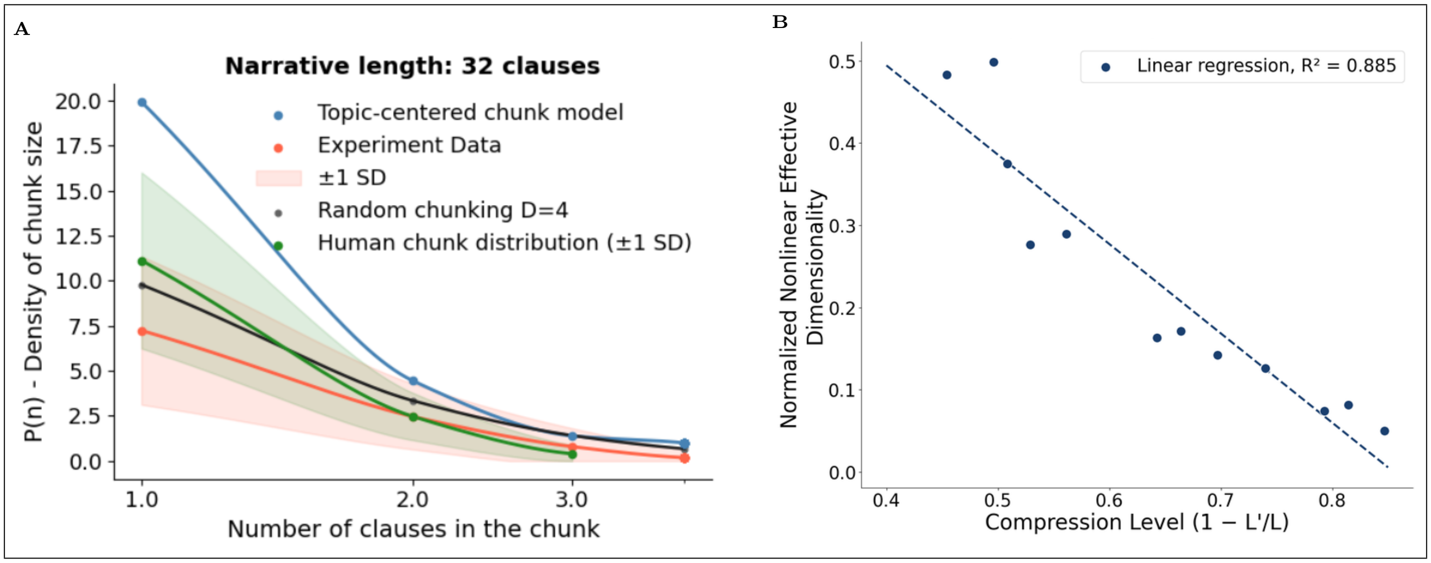


**Figure S12: Verifying the embedding methods for important results in this study.** (a) Manual annotation on chunks is close to the pretrained transformer-based semantic sentence-embedding model's chunks with threshold angle 60°. (b) Dimensionality result not requiring a matching threshold angle is reproduced with another pretrained transformer-based semantic sentence-embedding model "all-mpnet-base-v2".

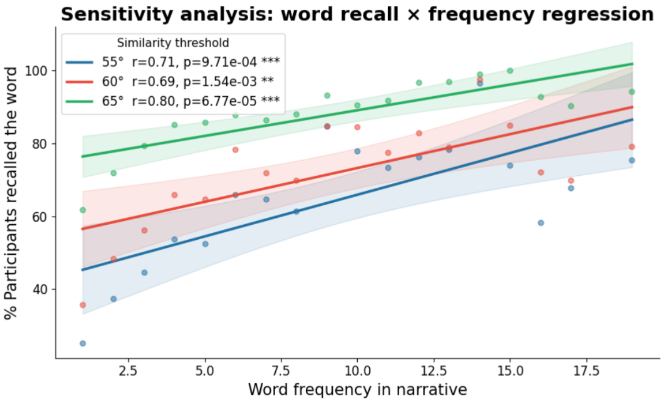


**Figure S13: Robustness test with the matching threshold angle.** The main finding remained significant when the matching threshold was varied, though the specific values changed with threshold strictness.

$$\phi : N'_w \rightarrow \tilde{N'_w} \tag{15}$$

$$\phi : R'_w \rightarrow \tilde{R'_w} \tag{16}$$

The occurrence frequency of each narrative word $F_w$ was defined as the total number of occurrences of the stemmed word in each narrative. The recall rate of the word was calculated as the percentage of participants included that word in their recall, with cosine similarity within 60°.

The word-frequency analysis pooled content words across narratives, because the frequency range tended to be small and discrete in shorter narratives. The effect of word frequency on recall rate was harder to detect with fewer points, while pooling provided a smoother estimate of recall rate as a function of word frequency. Additionally, the pretrained sentence-embedding model is designed to generate high-quality sentence-level embeddings, and the quality of its representations of individual words has not been fully established. The semantic matching threshold calibrated at the clause level (***Appendix 3.3***) may not be the optimal for word-level matching, and further human annotations are needed to establish ground truth and determine an appropriate threshold for lexical-level matching. Therefore, the estimated word recall rates could be further improved in accuracy.

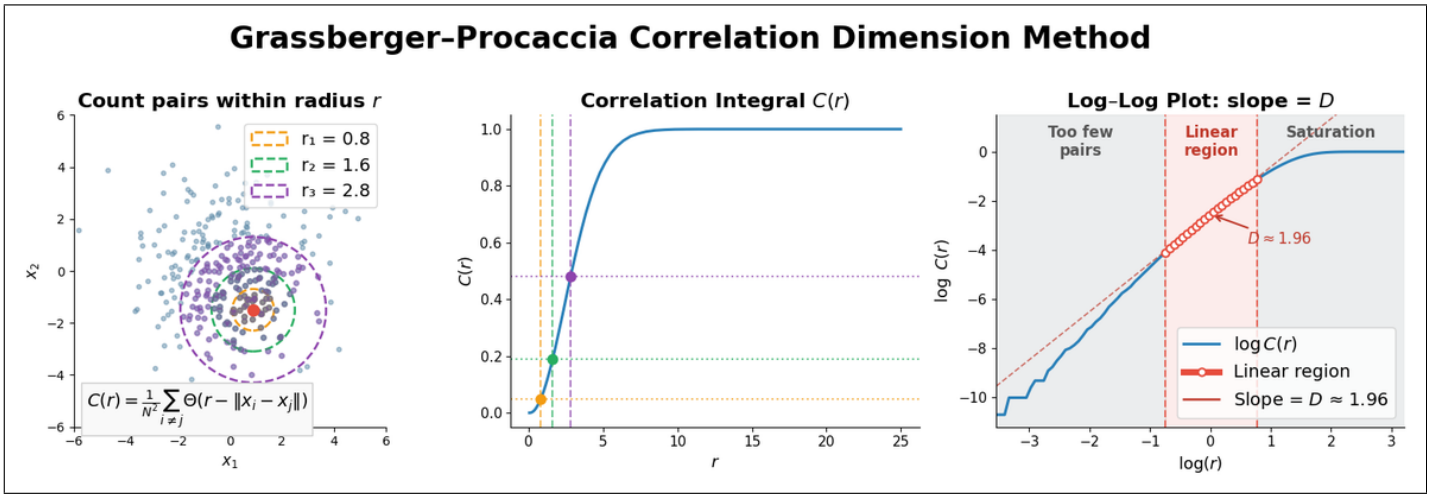


**Figure S14: Nonlinear effective dimensionality method.** The Grassberger–Procaccia method evaluates a range of radii in the embedding space to calculate the proportion of point pairs separated by a distance smaller than each radius. The proportion of such pairs, $C(r)$, increases with radius $r$. The slope of the approximately linear region of the $log(C)$ versus $log(r)$ curve estimates the nonlinear effective dimensionality. The estimated dimensionality was normalized by the number of clauses in each narrative.

#### 3.4 Extractive Selection: Salience of Syntactic Phrases

For the clause-level salience structure analysis, regular expressions were used to match sequences of part-of-speech (POS) tags (i.e. noun, verb, etc) in narrative or recalls. Matched patterns were extracted from the text as a type of defined phrases.

The grammatical categories can indicate the general syntactic functions of the phrases within a clause. We analyzed their relative recall rate $P(Ph_r|Ph_n)$, where a grammatical phrase is reproduced in the retelling ($Ph_r$) given that it appeared in the original narrative ($Ph_n$). In calculating the recall rate, semantic similar phrases were removed and phrases were compared only with phrases from the same grammatical category.

We extracted the grammatical phrases from the text by the following phrase definitions:

$$NP(noun\ phrases) : \{< DT >? < CD >? < JJ > * < NN.* > +\}$$

$$VP(verb\ phrases) : \{< VB.* >< RP >?\}$$

$$JP(adjective\ phrases) : \{< RB.* > * < JJ.* > +\}$$

$$PP(prepositional\ phrases) : \{< IN >< DT >? < JJ.* > * < NN.* >\}$$

$$ADP(adverb\ phrases) : \{< RB.* > * < JJ.* >? < RB.* >\}$$

$$AD\_clause(adverbial\ phrases, "because, although, ...") : \{< IN|WRB >< .* > *\}$$

$$VN(verb-noun\ phrases, "doing") : \{< VBG >< DT >? < JJ.* > * < NN.* > +\}$$

$$I\_clause(infinitive\ phrases, "to\ do") : \{< TO >< VB >< DT >? < NN.* > +\}$$

For the POS content symbols, DT refers to the determiner (such as "the", "a", "this", etc), CD refers to a number, JJ is the adjective, NN is the noun, VB is the verb, RP is a particle combining with verbs (such as "up", "off", "out", etc), and RB means the adverb.

The symbols ?, *, and + are quantifiers of each element when they follow the <> for an element. ? means zero or one of the element before it. * means zero or more of the elements. + means one or more of the elements.

When the content symbols are seen inside the <> following a dot, it means extension of the element to more categories. For instance, <VB.*> means any tag types starting with letters "VB", which includes VBD as past-tense verbs (e.g. ran), VBG as present participles (e.g. running), etc. <NN.*> includes extensions of <NN> such as NNS - any plural forms of nouns (e.g. dogs), NNP - singular proper noun (e.g. John, London), etc. <RB.*> counts comparative (e.g. faster) and superlative (e.g. fastest) adverbs.

Specifically, the noun element <NN> was not included in the regular expression of VP and JP to avoid an inflated recall rate through the additional matching of nouns.

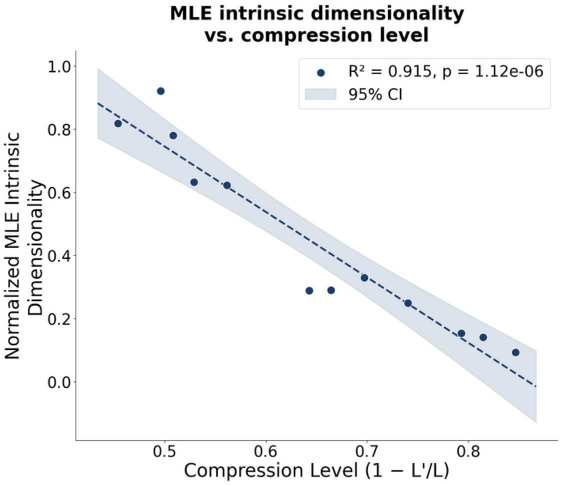


**Figure S15: Validation using maximum-likelihood estimation of intrinsic dimensionality.** Because the Grassberger–Procaccia estimator can underestimate dimensionality for small samples, we repeated the analysis using MLE. The MLE analysis reproduced the strong correlation between normalized intrinsic dimensionality and the recall compression ratio, as from the bootstrapped Grassberg-Procaccia method.

#### 3.5 Extractive Selection: Salience of Pragmatic Clause Relations

We identified gist clauses based on the causal structure of each narrative. Following ***Mandler and Johnson (1977)***'s analysis of folk tales, we defined gist as the clauses forming the backbone of a story, with structurally essential content that advance the plot. They are essential clauses for progression of the narrative, whose removal would create a logical gap in subsequent content. Based on these criteria, we manually selected the causal clauses (gists) independently before verifying the results with GPT-based annotations. The two methods produced comparable results (***Figure S19***).

The overall recall rate of the gist and non-gist clauses were compared in narratives of different lengths.

##### 3.5.1 Large Language Model Prompt-based Gist Identification

We submitted the following prompt ”Gist” to the GPT-5 API to identify the gist clauses in each narrative.

**Gist**

*********** Instruction *********************
For each of the numbered information pieces below from a whole narrative, select out the segments that tell the gist of the narrative.

The gist segments are indispensable logic links in the narrative, and necessary for the progression of the narrative.

Without the gist segments, the following narrative content will have a logic gap to make sense.

State the number of those segments and the content afterwards.

**************** Find gist from the narrative below: **********************
This is the original text:
{narrative}

It can be broken down into the following independent pieces of information:
{segmentation}

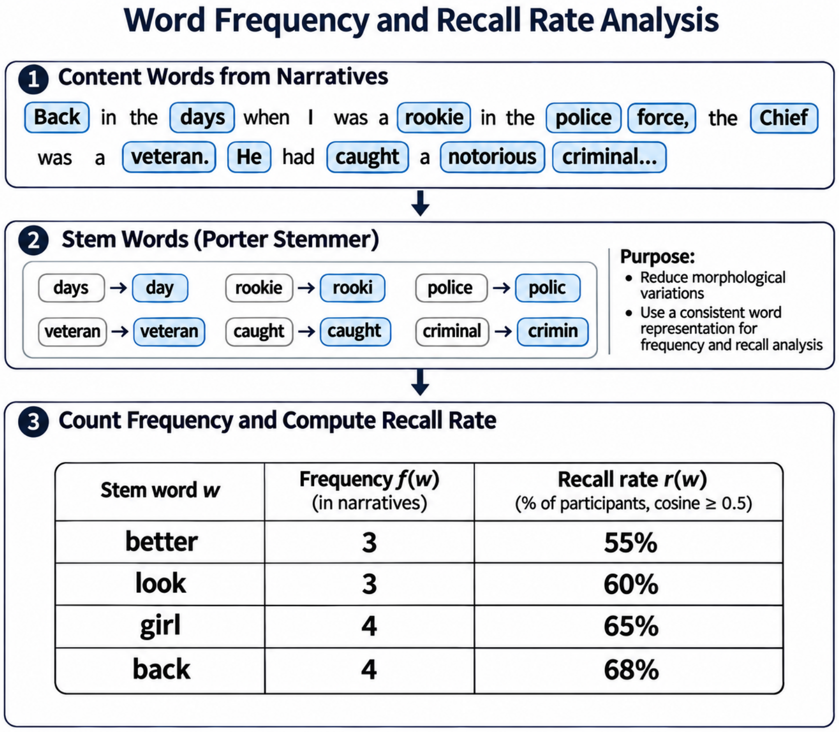


| Stem word $w$ | Frequency $f(w)$ (in narratives) | Recall rate $r(w)$ (% of participants, cosine ≥ 0.5) |
| --- | --- | --- |
| better | 3 | 55% |
| look | 3 | 60% |
| girl | 4 | 65% |
| back | 4 | 68% |

**Figure S16: Method of calculating word frequency and recall rate.** The narrative text is segmented into individual words, with stopwords removed. The remaining words were stemmed and counted for their frequencies of occurrences in each narrative. The recall rate of each group was calculated as the percentage of participants included the word in their recalls.

##### 3.5.2 Agreement between Manual and GPT-based Gist Annotations

The average recall rate of the gist clauses was not significantly different between the manual and GPT methods (Fig S19), with paired-samples $t$-test ($p > .05$, mean difference = -4.02%, 95% CI [-9.51%, 1.47%]). The correlation between the two datasets was $r = .75$, $p = .0077$, and Cohen's $\kappa = 0.46$. The specific gist clauses identified in each narrative might differ between the two methods, but the overall recall-rate trends were consistent. An example of the difference between manual and GPT-identified gist clauses is given in the table (Fig S20).

##### 3.5.3 Pragmatic Clause Types

The gist clauses are categorized as the ”cause-effect” sentence type in this study. The same GPT-based method was used to classify other non-gist clauses according to the pragmatic sentence types shown in ***Figure S5***. They are categories by the following GPT-based prompt ”Pragmatic Clause Types”. The ”parallel” category was excluded from the recall-rate analysis because its recall rate is closely related to the type of another clause it forms a parallel relation with.

**Pragmatic Clause Types**

*********** Instruction *********************
For each of the numbered information pieces of the list below, consider their sentence relation with their neighboring sentences.

Put each of the listed clause segment into categories of ”parallel”, ”contrast/concession - although,yet”, ”elaboration”, ”temporal procession”.

State the number of those segments and corresponding sentence relation type.

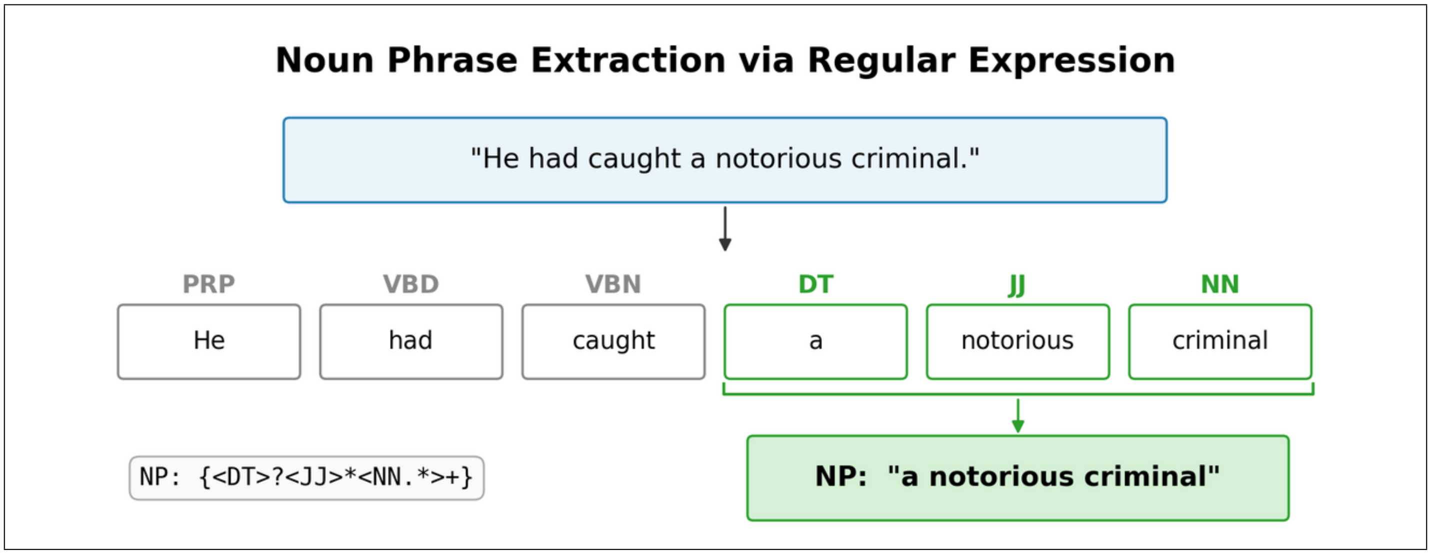



**Figure S17: Extracting grammatical phrases using regular expressions.** Each word in a narrative clause was assigned a part-of-speech (POS) tag. Sequences of POS tags were then matched against regular expressions defining different grammatical phrase types. The corresponding word sequences were extracted from the narrative clauses. The recall rates of the phrases was calculated by the percentage of participants who expressed semantically similar content using the same phrase type in their recalls.

```
**************** Find gist from the narrative below: **********************
This is the original text:
{narrative}

The following independent clauses are to be categorized:
{non-gist clauses in a list}
```

#### 3.6 Extractive Selection: PCA-aligned Clauses in semantic space

Principal component analysis (PCA) identifies orthogonal directions that capture decreasing amounts of variance in a dataset. The analysis procedure starts from the covariance matrix $\Sigma$ built from a narrative's embedding matrix D (Appendix 3.1). For a narrative matrix of $d = 384$ features, each column vector of the embedding matrix was centered by subtracting their mean value $\bar{D}$:

$$\tilde{\mathbf{D}}_i = \mathbf{D}_i - \bar{\mathbf{D}} \tag{17}$$

The covariance matrix was calculated from the centered embedding matrix $\tilde{D} \in \mathbb{R}^{N \times d}$:

$$\Sigma = \frac{1}{N-1} \tilde{D}^{\mathsf{T}} \tilde{D}. \tag{18}$$

where $N$ is the total number of clauses, and the covariance matrix $\Sigma \in \mathbb{R}^{d \times d}$ in dimension. The eigenvalues and corresponding eigenvectors of the covariance matrix were obtained by solving:

$$\mathbf{\Sigma} \mathbf{v}_k = \lambda_k \mathbf{v}_k. \tag{19}$$

The eigenvectors $\{v_1, v_2, v_3, ...\}$, ordered by their corresponding eigenvalues $\lambda_1 \geq \lambda_2 \geq \lambda_3 \geq ... \geq \lambda_d$, define the principal-component directions. Each eigenvalue quantifies the variance explained along its corresponding eigenvector.

Principal-component directions were retained using a Gaussian reference threshold (***Figure S21***). For each narrative, we generated twenty noise data matrices $Z^{(b)} \in \mathbb{R}^{N \times d}$, where $N$ is the number of narrative clauses and $d = 384$ is the embedding dimension. Entries in each column were drawn from a zero-mean Gaussian distribution with standard deviation matched to the corresponding column of the narrative embedding matrix. Each noise matrix was centered and converted to a covariance matrix using the same procedure as in Equation 18:

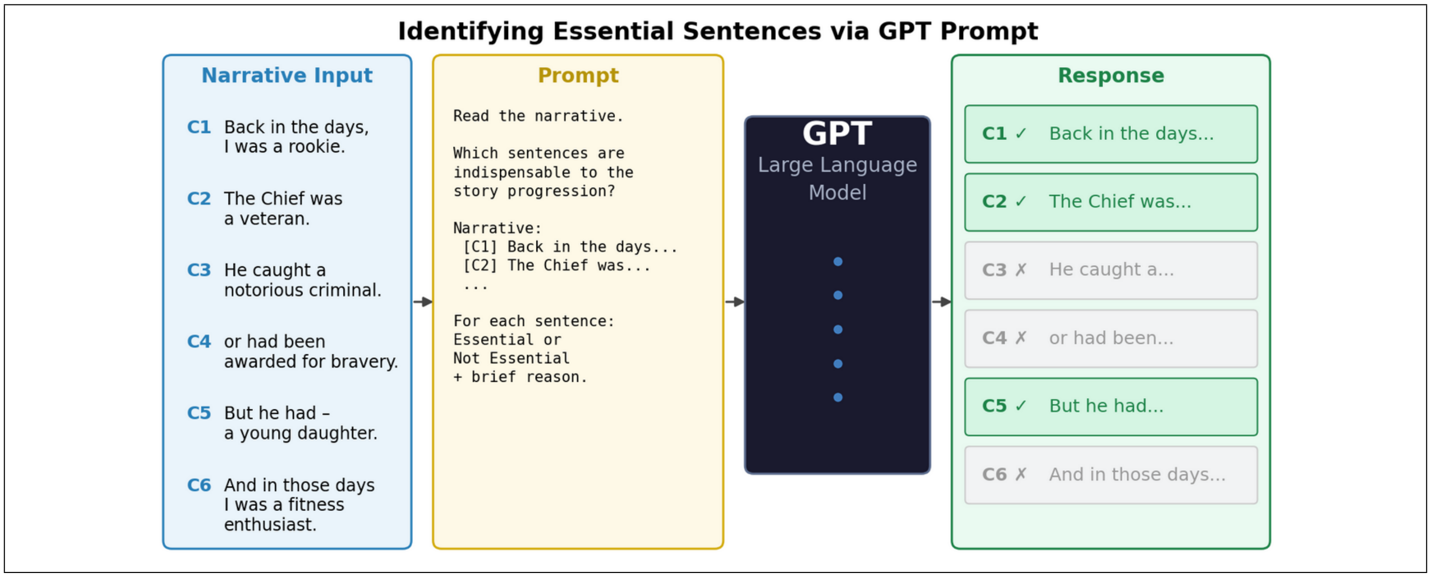


**Figure S18: GPT-based identification of gist clauses.** The narrative clauses and annotation prompt were submitted to the GPT-5 model. The clauses identified as gist were then returned to the analysis script.

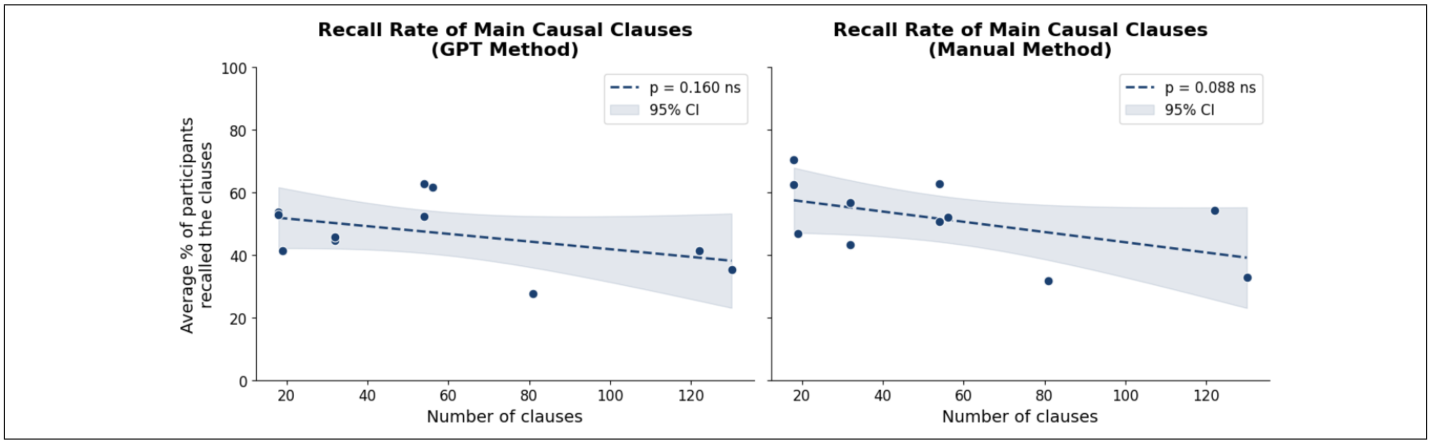


**Figure S19: Comparison of gist-clause recall rates obtained using manual and GPT-based annotations**. The mean recall rates of GPT-identified and manually identified gist clauses were 47.20% and 51.22%, respectively. The difference was not statistically significant in a paired-samples $t$-test ($p > .05$).

$$\frac{(\widetilde{Z}^{(b)})^\top \widetilde{Z}^{(b)}}{N-1}. \tag{20}$$

We calculated the largest eigenvalue of each noise covariance matrix and used their mean as the threshold:

$$\frac{1}{20}\sum_{b=1}^{20} \lambda_{\max}\left(\Sigma_{\text{noise}}^{(b)}\right). \tag{21}$$

Narrative principal components satisfying $\lambda_k > \lambda_{\text{noise}}$ were retained as signal principal components. We identified meaning to those signal principal components by matching clauses from narrative with the eigenvector directions ***(Winner et al., 2023)***. Clauses with an angular separation of at most 60° with the signal eigenvectors were identified (***Figure S21***).

$$|\cos(\mathbf{x}_i, \mathbf{v}_k)| \geq 0.5 \tag{22}$$

where the signal eigenvector $v_k$ and its negative direction were both used to match with clauses $x_i$.

The recall rate of the PCA-aligned clauses was then calculated and compared with the overall clause recall rate for the same narrative.

**Gist Clause Comparison: Manual vs GPT. (Narrative 4)**

Agreed gist (green) | GPT only (pink)

| # | Clause Text | Manual | GPT |
|---|---|---|---|
| 1 | Back in the days when I was a rookie in the police force, the Chief was a veteran. | ✓ | ✓ |
| 2 | He had caught a notorious criminal – | | |
| 3 | or had been awarded for bravery. | | |
| 4 | But he had – a young daughter. | ✓ | ✓ |
| 5 | And in those days I was a fitness enthusiast. | | |
| 6 | And it seemed she was trying to impress me. | | ✓ |
| 7 | I never observed it. | | |
| 8 | Truth is I wasn't very fond of her because she was – | | |
| 9 | She was a charming girl until she opened her mouth. | | |
| 10 | She was a chatterbox. | | |
| 11 | Goodness, she could talk. | | |
| 12 | Then she left a message one day saying she was going to run away because he was always scolding her about me. | ✓ | ✓ |
| 13 | He arrived at my apartment. | ✓ | ✓ |
| 14 | Big intimidating look on his face. | | |
| 15 | I managed to calm him down. | ✓ | ✓ |
| 16 | and proposed "Well we'll search for her | | |
| 17 | and if we can't locate her well you can – do whatever you think is right." | | |
| 18 | I was strategizing. | | |
| 19 | So he accepted my offer. | ✓ | ✓ |
| 20 | And we went to where they found her scarf – near a park. | ✓ | ✓ |
| 21 | and we traced down a little more | | |
| 22 | and we couldn't locate her. | | |
| 23 | And returned | | |
| 24 | – it was a police station – | | |
| 25 | she was sitting on a chair with a book in her hands. | | ✓ |
| 26 | She hadn't run away. | ✓ | ✓ |
| 27 | But – nevertheless – that resolved the issue for that day. | | |
| 28 | But that evening the deputy, Frank Mitchell, said "You better transfer and leave<br>because that old man never forgets anything once he gets it into his mind." | ✓ | ✓ |
| 29 | And I did. | | |
| 30 | I transferred. | ✓ | ✓ |
| 31 | and left. | | |
| 32 | That was the end of my rookie year. | | |

**Figure S20: Comparison of manually and GPT-identified gist clauses.** Green rows indicate clauses classified as gist by both methods, whereas pink rows indicate clauses classified as gist only by the GPT-based method.

#### 3.7 Chunking: Quantifying Chunk Size

A refined method to obtain the mapping relation between a recall clause and multiple narrative clauses than previous studies ***(Georgiou et al., 2025; Zhong et al., 2025)*** is by the following prompt with GPT-5 model:

**Chunking Prompt**

********* Instruction: ************

1. For each of the numbered clause given in the alternative version of the story, state the corresponding clauses from the narrative that are summarized and integrated together into each alternative clause.
2. When finding the narrative clauses integrated and summarized into one alternative clause, consider the whole narrative text and context meaning.
3. For narrative clauses related, but not explicitly paraphrased or summarized or implied in the alternative clause, do not list them as matched.
4. Each narrative clause can be used more than once to map with different alternative clauses.
5. If the alternative clause cannot be mapped to any narrative clause, return a dictionary item with a 'None' value.

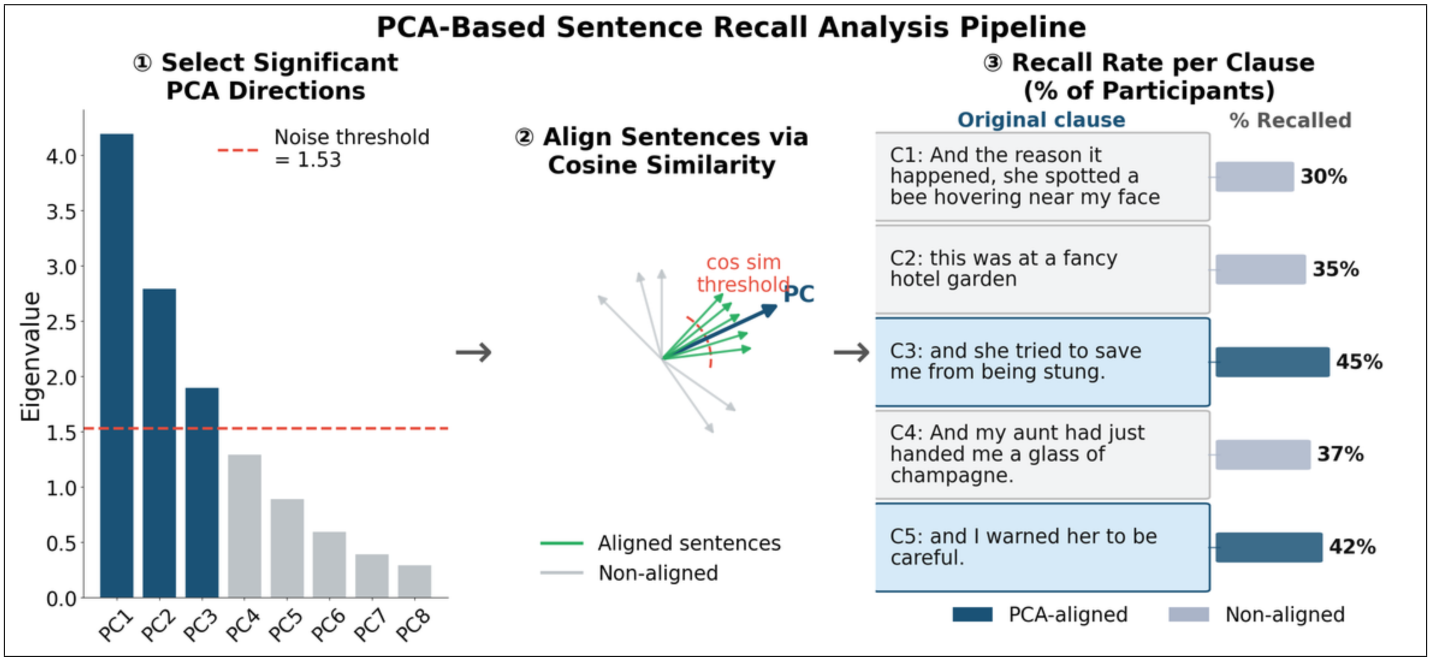


**Figure S21: PCA-aligned clauses analysis.** Principal-component directions with eigenvalues above the estimated noise threshold were retained as signal directions. Clauses aligned with at least one signal direction were identified using cosine similarity, and their recall rates were compared with the overall clause recall rate.

6. Write the alternative clause index as a key in a dictionary, and all the indices of the clauses in the narrative covered by it as values in the dictionary.

************************************
This is the original text:
{narrative}

It can be broken down into the following independent pieces of information:
{narrative segmentation}

Here is an alternative version of the original text where some of the above pieces of information may be missing:
{recall}

The resulting chunk size agrees with human annotation (***Figure S22A***) using five randomly selected participant recalls from each of three narratives representing short, medium, and long lengths. The mapping relation of multiple clauses in each chunked recall clause was also compared between human annotations and the GPT results. The human–GPT mapping disagreement scores were 0.28, 0.12, and 0.43 for the short, medium, and long validation narratives, respectively. These scores are unnormalized Jaccard dissimilarities averaged over all recall chunks and five participants, with zero indicating identical matched clause sets. (***Appendix: 3.9***). Agreement was incomplete and varied across these three narratives, with the largest discrepancy in the longest narrative. These results indicate that uncertainty in clause mapping may contribute to the estimated between-participant heterogeneity and its association with narrative length.

The key issue in designing the above prompt is to avoid putting some narrative clauses with only a related phrase (i.e. ”the church”) together in a chunk partially and without considering the context meaning of each of them. This happens by using cosine similarity to match clause embeddings and coarse-grained chunking prompts, and will generate artifacts of larger chunk sizes. The chunk sizes in this study were calculated based on the GPT-generated bipartite relations.

#### 3.8 Chunking: Quantifying Abstraction Level of Chunks

The level of abstraction in chunks is categorized in three types. The first level (score = 0) is to choose one out of several very similar clauses in the recall. This is a redundancy removal process, and the recall clause is a restatement of the repeated content. The second level (score = 1) is to break down multiple original clauses and recombine their meaning into one clause. The third level (score = 2) is to abstract the combined clauses in the second level to a higher-level and more general statement.

The scoring is continuously between 0 and 2, done by GPT-5 model with the following prompt:

**Abstraction-level Prompt**

********************Instructions******************************
You will be given pairs of: a recall clause from a memory experiment, and the narrative clauses it was matched to. The recall clause covers the meaning of all the corresponding narrative clauses.

For each pair, rate how the recall clause relates to its covered narrative clauses, on a continuous scale from 0 to 2:
- 0 = Redundancy removal: the covered narrative clauses are parallel, near-duplicate, or highly similar statements, and the recall clause is simply a restatement of that repeated content (no real combination of distinct information).
- 1 = Integration: the covered narrative clauses contain distinct pieces of information, and the recall clause break the original clauses down and recombine them together into one statement, while staying at the same level of detail/specificity as the originals.
- 2 = Abstraction: the recall clause goes beyond simply combining the covered narrative clauses – it re-expresses their content as a higher-level, more general or abstract representation (a summary concept) rather than restating their specific details.

Also, distinguish incomplete recall with important piece of information lost, and abstraction of the full meaning into a higher representation. The incomplete recall should not be given a score of 2, but be recognized as a partial integration with a score between 0-1.

The score can be any continuous value between 0 and 2 (not just the integers 0, 1, 2) to reflect intermediate cases.

Return only a valid Python dictionary mapping each recall clause’s number to its score, e.g. ”1”: 0.5, ”2”: 1.8. Do not include explanations, headings, or Markdown code fences.

************** Narrative, broken down into numbered clauses: ******************
{{NARRATIVE SEGMENTATION}}

************** Recall, broken down into numbered clauses: ******************
{{RECALL SEGMENTATION}}

**********************Pairs to score: ************************
{{PAIRS}}

The scoring of abstraction level agrees with human annotation (***Figure S22B***), using five randomly selected participant recalls from each of three narratives representing short, medium, and long lengths. Although uncertainty in abstraction scoring remains for longer narratives, the difference observed does not affect the classification of chunks into the three types. The difference with human annotation does shift chunk type levels, and further validation of applying this method to other narrative memory study can be done. One key issue in designing the prompt is to avoid recognizing a partially recall clause as an abstraction of the ideas, especially in recalls of poor qualities. We stated this explicitly in the prompt for the AI model to differentiate the scenario. This prompt can be made more accurate to directly categorize each participant chunks into the three categories as discrete values.

#### 3.9 Chunking Heterogeneity: Heterogeneity Measurement of Chunks

The heterogeneity of chunks formed among participants are compared in the small scale (any pair of clauses) and in the large scale (the whole chunk). The pairwise comparison is done with any unique pair of clauses in the narrative that appears at least once in a chunk of at least one participant (***Figure S23A***). For all the other participants recalled both clauses, we measure the percentage of them putting the two clauses in the same chunk or not in the same chunk. The pairwise agreement percentage is averaged over all such clause pairs.

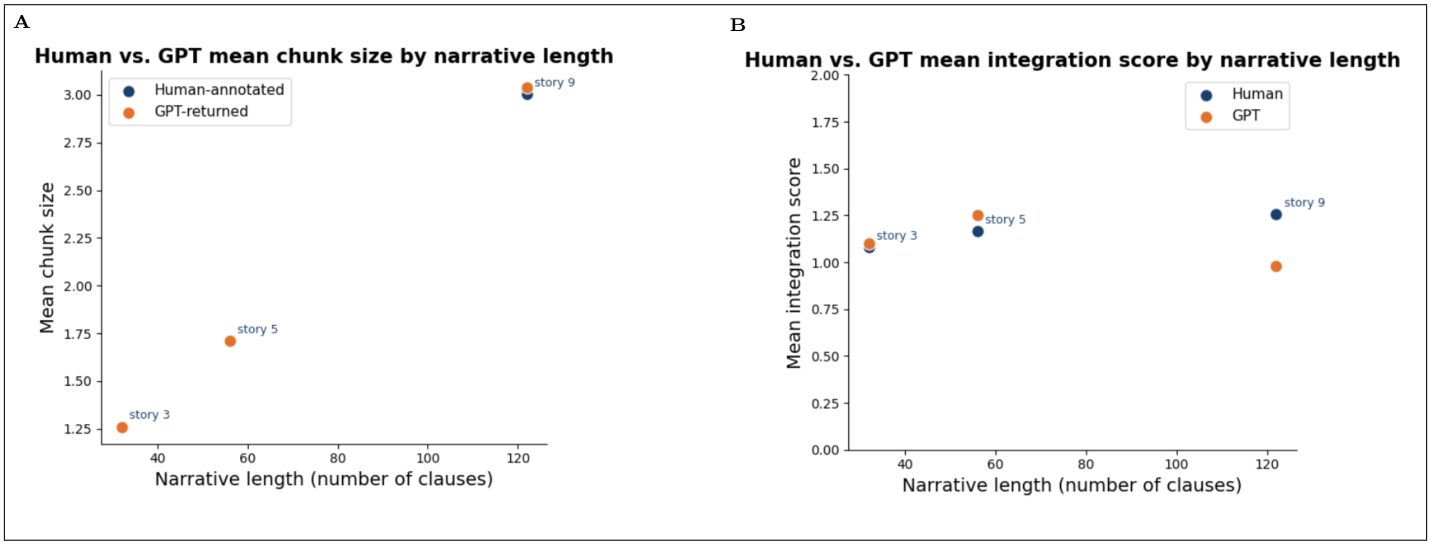



**Figure S22: Annotation on the GPT-based method of chunking and abstraction scoring.** (a) The mean chunk size matches between GPT-5 model and human annotation. (b) The abstraction score varies between GPT-5 and human annotation in longer narratives, but the values are in the similar range with respect to 0-2 scoring.

$$H_{ij}^{pair} = \min(p_{ij}, 1 - p_{ij}) \tag{23}$$

where $p_{ij}$ is the probability of a pair of clauses to appear in the same chunk among all participants, and $1 - p_{ij}$ is the probability of a pair of clauses to appear in two different chunks among all participants. Participants either agree to put the two clauses in the same chunk, or agree to put them in different chunks in this binary probability. The smaller of the two probabilities represents the minority proportion thus the disagreement, which ranges from 0 to 50%. For example, when $p_{ij} = 0.4$, 40% participants agree to put a pair of clauses in the same chunk, and 60% disagree. The consensus from participants is to not put in the same chunk (60%), so the heterogeneity value is 40%. This value can never be larger than 50% for this binary alternative feature. 50% means the highest heterogeneity that a half participants agree to put the pairwise clauses in a chunk, and the other half agrees to put them in different chunks.

We built a random baseline for pairwise heterogeneity measurement that allows the observed heterogeneity to be evaluated relative to the number of participants contributing to each clause pair. For each narrative clause pair, we preserved the number of participants who recalled both clauses and independently randomized whether the two clauses were assigned to the same chunk using a Bernoulli distribution, with p = 0.5 to simulate even assignment of the clause pairs to the same or different chunks. This procedure was repeated 1,000 times to generate a null distribution of pairwise chunking heterogeneity. The resulting random-assignment baseline is presented in ***Figure S24A***. The pairwise heterogeneity value $H_{ij}^{pair}$ was normalized by the corresponding narrative-specific random baseline to obtain a normalized measure expressed as a percentage.

The whole-chunk comparison is done with chunks from all participants that include a single specific narrative clause $n_k$. The matched whole chunks from any two participants are compared by the Jaccard equation:

$$H_{ij,k}^{whole} = 1 - \frac{P_{i,k} \cap P_{j,k}}{P_{i,k} \cup P_{j,k}} \tag{24}$$

where $P_i$ and $P_j$ are the chunks from participant i and j, which include one shared narrative clause $n_k$. The Jaccard heterogeneity was averaged over all such participant pairs. Then, all the heterogeneity values from each $n_k$ narrative clause were averaged to give the whole-chunk heterogeneity.

We also built a random baseline for the whole-chunk heterogeneity that controls for the effect of number of participants and participant-specific chunk sizes. We randomly assigned all the recall clause from the participant to fill in the rest of space in the whole chunk with the anchor clause. We calculated the Jaccard heterogeneity of such chunks between any pair of participants involved, and repeated this 1000 times. The resulting random-assignment baseline is presented in ***Figure S24B***. The whole-chunk heterogeneity value $H_{ij,k}^{whole}$ was normalized by the corresponding narrative-specific random baseline to obtain a normalized measure expressed as a percentage.

After obtaining the normalized pairwise and whole-chunk heterogeneity for each narrative, we studied how the heterogeneity changes with story length. Additionally, we studied the distribution of the heterogeneity values in each narrative

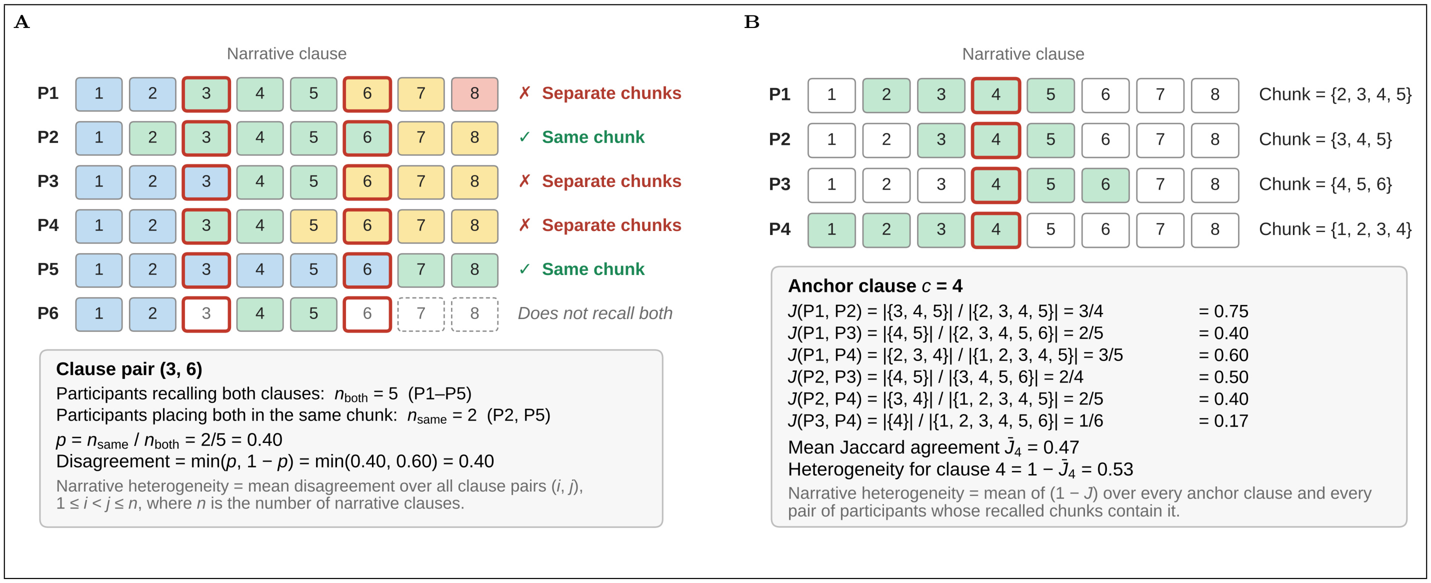


**Figure S23: The chunk heterogeneity measurements at the small and large scale.**(a) Pairwise heterogeneity: whether participants differ in putting a pair of clauses in the same chunk or not in the same chunk. (b) Whole-chunk heterogeneity: degrees of differences between chunks that both include a specific clause from two participants' recalls.

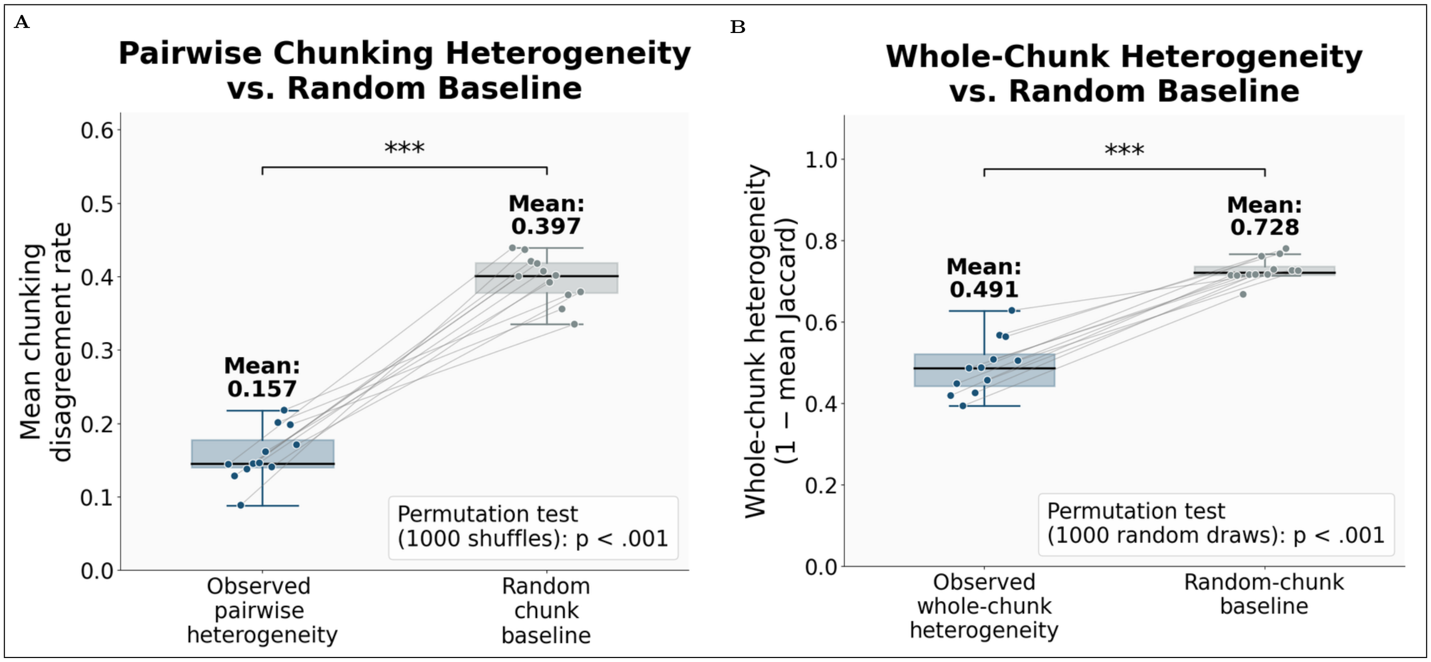


**Figure S24: Random baseline of each heterogeneity value.** **(A)** random baseline of pairwise heterogeneity based on the specific number of clause pairs and participants compared in each narrative. **(B)** random baseline of whole-chunk heterogeneity based on the specific number of participants compared and the participant's chunk size including the anchor chunk.

**A**

| | | | Number of bins | | | | | |
|---|---|---|---|---|---|---|---|---|
| **Story** | ***n* pairs** | **Unbinned** | **5** | **8** | **10** | **15** | **20** | **30** |
| Story 1 | 88 | $0.043^{*}$ | 0.571 | 0.417 | 0.386 | 0.315 | 0.365 | 0.230 |
| Story 2 | 105 | 0.526 | 0.451 | 0.397 | 0.741 | 0.473 | 0.712 | 0.666 |
| Story 3 | 105 | 0.559 | 0.153 | $0.013^{*}$ | $0.033^{*}$ | $0.031^{*}$ | 0.089 | 0.145 |
| Story 4 | 120 | $0.021^{*}$ | 0.132 | 0.057 | $0.028^{*}$ | 0.171 | $0.027^{*}$ | 0.095 |
| Story 5 | 181 | $0.049^{*}$ | $0.036^{*}$ | 0.599 | 0.579 | 0.650 | 0.994 | 0.817 |
| Story 6 | 349 | $0.016^{*}$ | $0.015^{*}$ | $0.006^{**}$ | $0.041^{*}$ | $0.003^{**}$ | $0.024^{*}$ | $0.042^{*}$ |
| Story 7 | 239 | 0.117 | 0.072 | 0.403 | $0.007^{**}$ | $0.023^{*}$ | $0.038^{*}$ | $0.040^{*}$ |
| Story 8 | 248 | $6.5 \times 10^{-4***}$ | $3.5 \times 10^{-6***}$ | $2.4 \times 10^{-5***}$ | $1.7 \times 10^{-6***}$ | $1.0 \times 10^{-4***}$ | $2.3 \times 10^{-7***}$ | $0.001^{**}$ |
| Story 9 | 929 | $0.048^{*}$ | 0.577 | 0.470 | $0.033^{*}$ | 0.119 | $0.020^{*}$ | 0.067 |
| Story 10 | 772 | $9.8 \times 10^{-6***}$ | $0.011^{*}$ | $0.001^{**}$ | $3.7 \times 10^{-4***}$ | $2.0 \times 10^{-5***}$ | $0.003^{**}$ | $9.0 \times 10^{-4***}$ |
| Story 11 | 609 | 0.217 | 0.713 | $0.032^{*}$ | 0.528 | 0.317 | 0.122 | 0.308 |
| Story 12 | 428 | $1.6 \times 10^{-4***}$ | 0.055 | $0.032^{*}$ | $0.010^{*}$ | $0.004^{**}$ | $0.003^{**}$ | $0.023^{*}$ |
| **Pooled** | **4,173** | $5.0 \times 10^{-13***}$ | $9.5 \times 10^{-4***}$ | $1.5 \times 10^{-7***}$ | $3.4 \times 10^{-4***}$ | $\mathbf{0.005}^{**}$ | $1.3 \times 10^{-4***}$ | $\mathbf{0.002}^{**}$ |

* $p < .05$  ** $p < .01$  *** $p < .001$

**B**

| | | | Number of bins | | | | | |
|---|---|---|---|---|---|---|---|---|
| **Story** | ***n* points** | **Unbinned** | **5** | **8** | **10** | **15** | **20** | **30** |
| Story 1 | 19 | $0.017^{*}$ | 0.076 | 0.079 | $0.001^{**}$ | $0.039^{*}$ | $0.017^{*}$ | $0.017^{*}$ |
| Story 2 | 18 | 0.152 | 0.467 | 0.427 | 0.135 | 0.173 | 0.152 | 0.152 |
| Story 3 | 18 | 0.053 | $0.014^{*}$ | $0.016^{*}$ | 0.056 | 0.166 | 0.053 | 0.053 |
| Story 4 | 32 | 0.430 | 0.677 | 0.283 | 0.298 | 0.290 | 0.496 | 0.367 |
| Story 5 | 32 | $0.003^{**}$ | 0.091 | 0.051 | $0.034^{*}$ | $0.043^{*}$ | $0.039^{*}$ | $0.018^{*}$ |
| Story 6 | 56 | $0.024^{*}$ | 0.199 | 0.228 | 0.146 | 0.138 | 0.062 | 0.071 |
| Story 7 | 54 | $8.2 \times 10^{-4***}$ | 0.287 | 0.098 | 0.070 | $0.015^{*}$ | $0.009^{**}$ | $0.006^{**}$ |
| Story 8 | 54 | 0.210 | 0.277 | 0.392 | 0.421 | 0.210 | 0.269 | 0.225 |
| Story 9 | 123 | 0.698 | 0.790 | 0.616 | 0.627 | 0.868 | 0.855 | 0.715 |
| Story 10 | 122 | $0.019^{*}$ | 0.697 | 0.309 | 0.284 | 0.191 | 0.193 | 0.162 |
| Story 11 | 153 | 0.144 | 0.376 | 0.271 | 0.075 | 0.402 | 0.183 | 0.368 |
| Story 12 | 81 | $0.005^{**}$ | 0.120 | 0.116 | $0.017^{*}$ | 0.068 | $0.017^{*}$ | $0.027^{*}$ |
| **Pooled** | **762** | $3.7 \times 10^{-7***}$ | **0.267** | **0.064** | $\mathbf{0.020}^{*}$ | $\mathbf{0.014}^{*}$ | $\mathbf{0.003}^{**}$ | $\mathbf{0.002}^{**}$ |

* $p < .05$  ** $p < .01$  *** $p < .001$

**Figure S25: Sensitivity test on how the data are binned in the heterogeneity distributions.** (a) For the pairwise heterogeneity distribution with clause similarity, unbinned data showed eight out of twelve narratives with an increasing trend of heterogeneity with more similar clause pairs. All pooled together results showed a significant increment with pairwise similarity. (b) For the whole-chunk heterogeneity distribution with the relative location of the clause in the narrative, unbinned data showed six out of twelve narratives with a concave heterogeneity with clause location. This trend was observed in pooled data with bin size of at least ten.

with pairwise clause similarity and location of the shared clause in the whole chunk. For the pairwise heterogeneity, we examined how the heterogeneity of each pair of clauses changes with the cosine similarity between the two clauses. The similarity value is continuous from -1 to 1, so the values were divided into ten bins to identify the change trend of heterogeneity with them.

For the whole-chunk heterogeneity, we studied how the heterogeneity changes with the position of the shared anchor clause in the narrative. The location of the anchor clause was the relative location to all clauses in each narrative, with a value from 0 to 1. We put the continuous location values into ten bins to compare among narratives.

A sensitivity test on the results (***Figure 3***) with different bin sizes or raw data with no bins have been done to confirm the robustness of the findings (***Figure S25***).

#### 3.10 Chunking Heterogeneity: Narrative Topic Clustering for the Topic-centered Tree Model

We obtained narrative topics by the k-means clustering algorithm with cosine similarity for text grouping. The number of clusters, $M$, was determined before fitting the k-means clustering model.

For a specified number of topics $M$, the k-means algorithm randomly generated $M$ centroids and the data points from a narrative were assigned to the nearest centroid. Iteratively, the centroid $\mu_i$ was updated with all data points in each cluster by:

$$\mu_i = \frac{1}{|G_i|} \sum_{g \in G_i} g \tag{25}$$

where each $G_i$ denotes a cluster containing the clause embeddings $g$.

The clause embeddings were reassigned to the updated centroids. This iterative procedure continued until convergence, producing the final clustering pattern of narrative clauses for the specific $M$:

$$G = \{G_1, G_2, G_3, ..., G_M\} \tag{26}$$

where $G$ is the clustering pattern, and each $G_i$ contains the clauses assigned to one topic. The number of clauses in each $G_i$ was used to build a topic layer in the tree model. The topic layer was further divided into a child layer by the same random branching in Figure S29 to represent variability across individual recalls. The resulting child-layer chunk-size distribution, $P_k$, was compared with the random-tree simulation and empirical distributions.

We found the optimal topic number $M$ by evaluating all possible M values in each narrative (from 1 to the max number of clauses). The centroid vectors of each clustering set were used to calculate a linear effective dimensionality by the participation ratio:

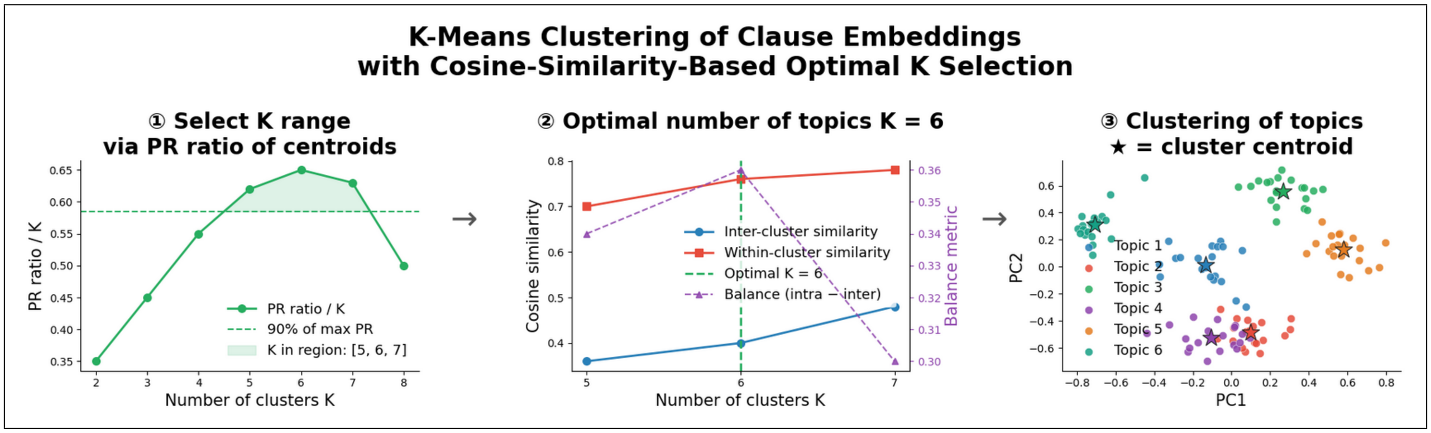



**Figure S26: Semantic metrics to find topics in narratives.** Two semantic metrics are used together to find the optimal number of topics to use in the k-means clustering method. The participation ratio quantifies the effective dimensionality of the clusters based on their centroids. The within-cluster coherence and between-cluster similarity make the topics as distinguishable as possible.

$$V = \begin{bmatrix} \mu_1 \\ \mu_2 \\ \vdots \\ \mu_M \end{bmatrix} \in \mathbb{R}^{M \times d}. \tag{27}$$

$$U = \frac{1}{M} \sum_{m=1}^{M} (\mu_m - \bar{\mu})(\mu_m - \bar{\mu})^\top \tag{28}$$

$$PR = \frac{(\mathrm{Tr}(\mathbf{U}))^2}{\mathrm{Tr}(\mathbf{U}^2)} = \frac{\left(\sum_{i=1}^{d} \lambda_i\right)^2}{\sum_{i=1}^{d} \lambda_i^2} \tag{29}$$

where $\mu_m$ are the centroids of the clustering pattern with a specific M. $V$ is the centroid matrix, and $U$ is the covariance matrix of $V$. Participation ratio (PR) was calculated from the eigenvalues of the centroid covariance matrix, quantifying the effective number of independent semantic dimensions based on each clustering pattern. The M values producing more than 90% of the max PR dimensionality across all possible M were selected for the next step.

$$M_1 = \left\{ M : \mathrm{PR}(M) \geq 0.9 \max_{M'} \mathrm{PR}(M') \right\} \tag{30}$$

We used a semantic metric to balance within-group coherence and between-cluster similarity of the topic clusters to find the optimal $M$ among $M_1$. The ideal topic clustering has each cluster capture clauses of coherent meaning, and the difference between clusters is large to make the topic clusters distinct. The between-cluster similarity between two cluster groups $\bar{S}_{G_i,G_j}$ is defined as the mean cosine similarity across all unique pairs of clauses embeddings in each cluster:

$$\bar{S}_{G_i,G_j} = \frac{\sum_{g_i \in G_i, g_j \in G_j} cos(g_i, g_j)}{|G_i||G_j|} \tag{31}$$

where $g_i$ is an embedding in group $G_i$, and $g_j$ is an embedding from a different cluster $G_j$. $|G_i|$ and $|G_j|$ are the number of clauses in each cluster. The larger the distance between two clusters, the smaller this value $\bar{S}_{G(M)}$. We want the topic clusters to be as distinct as possible so a lower mean similarity $\bar{S}$ across any cluster pairs is preferred.

Within-cluster coherence $\bar{C}_{G_i}$ is defined as cosine similarity between any unique clause pairs within a cluster:

$$\bar{C}_{G_i} = \frac{\sum_{(g_i, g_i') \in G_i} cos(g_i, g_i')}{|G_i|(|G_i| - 1)/2} \tag{32}$$

where the sum is taken over all unique pairs of clause embeddings within cluster $G_i$. We expect clauses within one cluster to be close in semantic meaning, so a larger mean similarity $\bar{C}$ from all clusters is preferred.

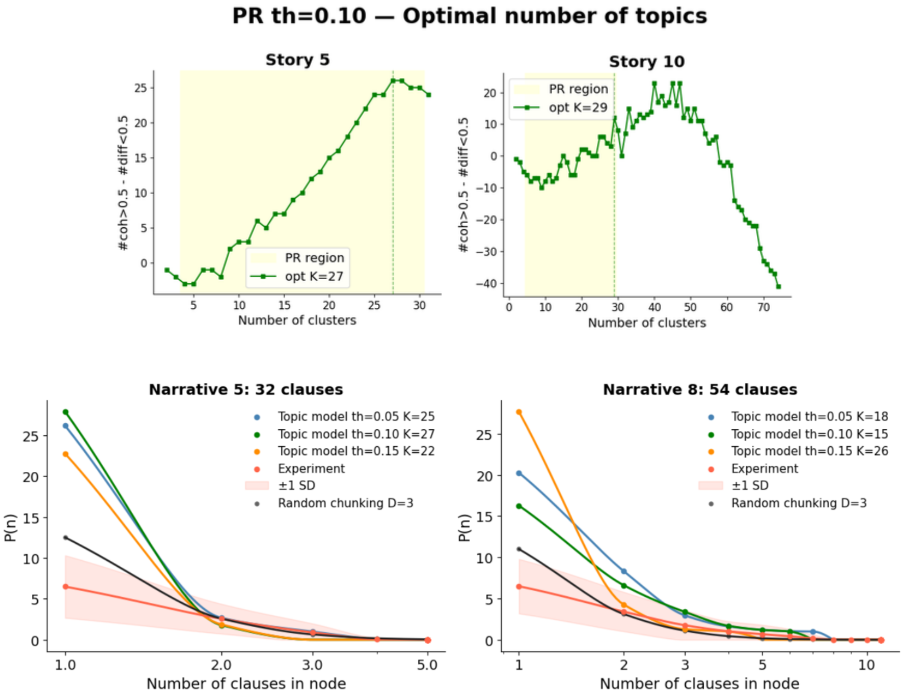



**Figure S27: Sensitivity test of the participation ratio threshold in the topic finding method.** (1) The optimal number of topic clusters with PR threshold 10%. The highlighted region shows all M values within 10% of the $PR_{max}$ in x axis. (2) The result of topics obtained from different PR thresholds compared with theory and the empirical data in the tree model.

$\bar{S}$ and $\bar{C}$ depend on the chosen number of clusters $M$. The trade-off between the two semantic quantities gives the best $M$ and topic clustering used in this study. The within-cluster coherence and between-cluster similarity are competing and we can define an optimization function for $M_1$ within the 90% of the maximum PR ratio:

$$T(M) = \alpha N(C_G > 0.5) - (1 - \alpha) N(S_G > 0.5), \quad M \in M_1 \tag{33}$$

$$M^* = \underset{M \in \mathcal{M}_1}{\arg\max}\, T(M) \tag{34}$$

where the target function $T$ balances the number of topic clusters with $> 0.5$ coherence and penalizes the number of topic pairs with $> 0.5$ similarity. $\alpha$ is a coefficient to adjust the weight between the two parameters, and we used $\alpha = 0.5$.

The PR metric and semantic metrics together constrained the optimal number of topics $M$. Generally, the semantic metrics prefer a larger $M$ (Fig. S27-1). Therefore, the threshold of choosing $M_1$ from PR ratio is crucial. We tested the sensitivity of the results to the participation-ratio threshold across 5%, 10% and 15% (Fig. S27). The topic-centered model using all three PR thresholds produced a worse fit than the random tree model, and the original finding was robust across the three thresholds. Both AIC and BIC indicated that the random model provided a better fit to the empirical data.

A limitation of this method is that the context of each clause was not considered in the embedding. Clauses with similar meanings but different functions within the narrative were grouped together (***Figure S28***). This is a coarse-grained topic segmentation, but using an alternative AI-prompt-based topic-segmentation method did not change our conclusion that chunk formation is heterogeneous. Other methods such as non-negative matrix factorization or sparse autoencoders aiming to find the effective representations in the semantic space might show similar limitations. We did not exhaustively evaluate all possible values of $\alpha$ in the trade-off relation of T. Future applications could examine the sensitivity of topic identification to this parameter. Transformer-based k-means clustering algorithm could be developed to include the context of the whole narrative based on a reality of k-means clustering algorithm with the transformer architecture (Park et al., 2026).

| Topic | Clauses |
| --- | --- |
| **1** | Well, I was at work one day<br>I had been working for a few hours<br>and it was getting late.<br>a bit lightheaded,<br>I started to feel a strange tightness<br>and leaned against a nearby wall for a bit,<br>and didn’t know what to do.<br>and was checking to see if I was alright.<br>The manager started walking towards me<br>I started to drop to the ground,<br>and caught me just before my legs gave out.<br>He took me to the staff room<br>and what happened.<br>and told me to rest for a bit<br>After a few minutes,<br>the pressure in my chest slowly eased up<br>and make sure to properly rest |
| **2** | but the pressure only got stronger.<br>but it really could have been much worse, |
| **3** | but luckily the manager got to me in time<br>but I escaped from the situation |
| **4** | He asked me questions about what was wrong<br>He got me a glass of cold water |
| **5** | And I could feel my heart pounding in my chest.<br>and I could feel sweat dripping down my forehead<br>and I could feel my world going dark. |
| **6** | I had been feeling a bit strange,<br>I was really scared<br>and I started to feel better.<br>It turned out I had been having a panic attack, |

| Topic | Clauses |
| --- | --- |
| **7** | and called out to me<br>and sat me down in a chair. |
| **8** | and pressure in my chest.<br>and my arms. |
| **9** | but chalked it up to hunger<br>and not having eaten yet that day.<br>It was never a fun experience,<br>and eat to avoid further episodes. |
| **10** | but I just couldn’t catch my breath.<br>but I couldn’t find my voice. |
| **11** | It was the manager,<br>with the help of the quick action of the manager. |
| **12** | and it taught me to check in with myself |
| **13** | and I was doing my usual job<br>I stopped what I was doing |
| **14** | – working on the warehouse floor,<br>But then, as I was walking around the warehouse<br>Suddenly I heard a voice coming from across the warehouse. |
| **15** | stocking boxes<br>and organizing merchandise.<br>returning items to their proper places,<br>Next thing I know, I started seeing spots<br>who had seen me<br>– it seems someone had noticed me |
| **16** | I tried to take some deep breaths,<br>I tried to yell back that something was wrong, |

**Figure S28: Topics identified in Narrative 6 using k-means semantic clustering.** Narrative clauses were grouped into clusters based on their individual semantic meanings, without incorporating the broader context of the narrative. The resulting topics represent a particular level of granularity, by prioritizing independent semantic dimensions estimated using the participation ratio. Topic divisions can range from coarse-grained to fine-grained representations. In comparison, GPT-prompt-based topic identification produced broader, more coarse-grained topics than the k-means semantic clustering method.

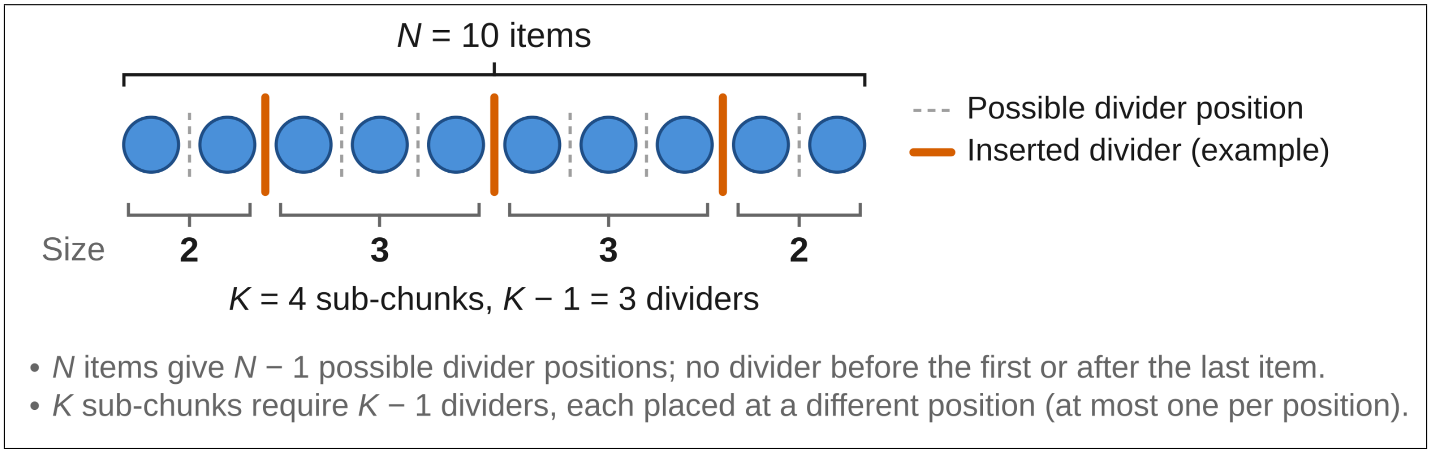


**Figure S29: Random branching algorithm of the tree model.** In this example, the parent chunk contains ten clauses, and the four child chunks are produced by randomly inserting three dividers among the clauses. Repeating this procedure across hundreds of simulations generates the distribution statistics of chunk sizes.

#### 3.11 Chunking Heterogeneity: Comparing a Topic-centered Tree Model with the Random Chunking Tree Model

In the tree model, the total number of clauses $N$ in the root node was divided into $K$ child chunks ($K = 4$). Each child chunk was further divided into $K$ chunks to form the third layer in a nested hierarchical structure. The tree depth $D$ was chosen to provide the best match between the leaf-layer chunk distribution and the empirical statistics. D = 4 for the random tree model used in this study.

Each branching step was modeled as an ”indistinguishable items into distinguishable boxes” combinatorial process. The clauses were put into distinguishable sequential chunks, thereby preserving their possible temporal sequence. The total number of possible branchings from one parent node is very large:

$$
\begin{aligned}
\binom{N_i + K - 1}{K - 1} &= \frac{(N_i + K - 1)!}{(K - 1)!\, N_i!} \\
&= \frac{(N_i + 3)(N_i + 2)(N_i + 1)}{6}, \qquad K = 4
\end{aligned}
\tag{35}
$$

where $N_i$ is the number of clauses in one chunk at the parent layer. Because of the large number of possibilities, simulations were used to sample individual partitions and estimate the resulting statistical distribution for comparison with the empirical data. Simulation of the branching was done by randomly placing $K - 1$ (K = 4) division bars among the clauses to form $K$ non-empty sub-chunks (Fig. S29).

Across repeated simulations, we calculated the mean chunk-size distribution $P_k$ and mean number of non-empty chunks $C$, as defined in Appendix 3.8, and compared them with the corresponding empirical quantities. The comparison between the fitted simulated and empirical chunk-size distributions $P_k$ as smooth curves was done with Kullback–Leibler divergence:

$$
D_{KL}(P_S||P_E) = \int p_s(x) log \frac{p_s(x)}{p_e(x)} dx \tag{36}
$$

where $D_{KL}$ indicates how close two distributions are. $P_E$ is the normalized empirical chunk distribution and $P_S$ is the simulated chunk distribution. A smaller $D_{KL}$ means a better fit from the tree model with the empirical distribution.

### 4 Supplementary Materials

The naturalistic narrative materials are provided below, with Narratives 4 and 6 presented earlier in ***Appendix 1***.

**Narrative 1 - Boy Scout**

Yeah, I was in the boy scouts at the time. And we was doing the 50-yard dash, racing, but we was at the pier, marked off and so we was doing the 50-yard dash. There was about 8 or 9 of us, you know, going down, coming back. And going down the third time, I caught cramps and I started yelling ”Help!”, but the fellows didn’t believe me, you know. They thought I was just trying to catch up, because I was going on or slowing down. So all of them kept going. They leave me. And so I started going down. Scoutmaster was up there. He was watching me. But he didn’t pay me no attention either. And for no reason at all there was another guy, who had just walked up that minute... He just jumped over and grabbed me.

**Narrative 2 - Schissel_v1: Pool**

My best friend pushed me into the pool. This happened during my cousin’s wedding reception, where everyone was dressed to impress. And the reason it happened, she spotted a bee hovering near my face, - this was at a fancy hotel garden - and she tried to save me from being stung. And my aunt had just handed me a glass of champagne, and I warned her to be careful. ’Course friends, y’know, they don’t always think things through. So that’s when she gave me a little shove, and I tumbled into the water. When I resurfaced, gasping for air, she just started laughing, and she apologized profusely. And... my beautiful dress was ruined, and naturally, the first thing to do was to get out and dry off, and my cousin just says, ”Just about a few inches more,” she says, ”and you’d have landed on the cake.”

**Narrative 3 - Schissel_v2: Lake**

My best friend pushed me into the lake. This happened during our annual summer camping trip and we were enjoying a peaceful afternoon. The reason it all began, she spotted a frog near the water’s edge or - this was at our favorite spot in the woods - and she dared me to catch it. I had just sat down to eat my sandwich and I told her I wasn’t interested. ’Course friends, y’know, they don’t always take no for an answer. So that’s when she snuck up behind me and gave me a little nudge. When I emerged from the water, there was a frog on the shore, she just scooped it up and handed it to me. And . . .; I couldn’t help but laugh – uncontrollably. And naturally, the first thing to do was to get revenge, and I said, ”Just you wait,” I said, ”you’ll get yours soon enough.”

**Narrative 5 - Triplett_v2: Catlady**

In the neighborhood I grew up in, Mrs. Baker was the resident cat lady. She had adopted at least twenty – or had given them homes. But she had – a young grandson and back then I was quite the tomboy. And apparently, he was trying to befriend me. I never caught on. Truth is I didn’t take to him much because he had – He was a charming lad until you saw his manners. He had poor manners. Goodness gracious he had poor manners. Then he left a note one day saying he was going to run away because she was always nagging about me. She came to my treehouse. Big old tabby cat in tow. I talked her down and said “Well we’ll go find him and if we can’t locate him, you can – go ahead and call the police if you need to.” I was strategizing. So she took my advice. And we went to where they found his baseball cap – near the old mill and we trailed a bit more and we didn’t find a trace. And returned – it was a treehouse club – he was sitting on a branch with a comic book in his hand. He hadn’t run away. But – however – that resolved it for that day. But that evening the local sheriff, Officer Dawson said “You better lay low and stay out of sight because that woman never forgets anything once she gets it into her mind.” And I did. I laid low and stayed out of sight. That was the second time.

**Narrative 7 - Hester_v1: Park**

Let me share a narrative from when I was twenty-one years old. I was living in a small apartment near the city center. I had just started my first job. And uh I was working as a graphic designer. My father, who was recovering from a surgery, hadn’t been out in – in uh – well I’d say about eight months. He had to use a wheelchair to get around. The only person there with him during the day was a kind neighbor, a lady in her sixties. My younger sister was away at college – so it was just my dad and the neighbor lady at home during the day. One day, I got this strong feeling while I was at work. It told me: ”If you go to the nearby park during your lunch break and pray for your father’s recovery, he’ll start to improve.” I looked around my office. I didn’t see anyone nearby. So, I went to the park during my break and found a quiet spot there. That feeling came back again. I looked around once more. I still didn’t see anyone nearby but I decided to take a chance. I wasn’t too far from my office, maybe a ten-minute walk. I found a bench to sit on and closed my eyes – uh – uh – that feeling came back once more. I just took a deep breath. I was sitting under a big oak tree now. I looked up at the branches above me. Nobody was around. And uh I said to myself, well now, I had been taught that prayers can make a difference. And that it doesn’t hurt to try. I knew I wasn’t perfect, but I wanted to help my dad. I’d admit that to anyone. But I was willing to give it a try. I looked around one more time and then I closed my eyes and said a quiet prayer. I whispered, ”God, I don’t know if you’re listening. But I ask you to please help my father recover. So he can regain his independence and enjoy life again.” I opened my eyes and went back to work. Suddenly, I received a text message from my father. It said, ”I just took a few steps with my walker.” I – I couldn’t believe it. It felt like a sign that my prayer had been heard. I rushed home after work and saw my father standing in the living room with the help of his walker. He hadn’t been able to do that in months without assistance. And there he was, taking small steps. That was the turning point in his recovery. He continued to improve and regained most of his mobility within a year. It’s been, what, six or seven years since then? My father is now able to walk without any assistance. He’s living life to the fullest, even in his seventies.

##### Narrative 8 - Hester_v2: Church

Let me share a story from when I was twenty-two years old, just fresh out of college. I was staying in a small town about five miles from here. I had just started my first job at a local bookstore. It was a quiet afternoon, and I was alone in the store. My grandpa, who had been bedridden for almost a year, was at home with my sister. She had to care for him daily, as he couldn’t move around on his own. There were only two of us siblings, my sister and me. My parents had gone out of town for the weekend. As I was shelving books, I suddenly heard a voice inside my head. It said, ”If you go to the old church down the street and light a candle for your grandpa, he will get better.” I looked around the bookstore, but no one was there. I continued with my work, trying to ignore the voice. It spoke to me again, repeating the same message. I looked around once more, but still found no one. I decided to take a break and walk to the church. I was only a short distance away, maybe a quarter-mile. As I approached the church, I hesitated for a moment. I was not a particularly religious person. I remembered my grandma always saying that prayers from a sincere heart could bring miracles. On the other hand, she also said that prayers without faith were useless. I admitted to myself that I was far from being a saint. I had my share of mistakes and misdeeds. I thought about my grandpa and how much he meant to our family. Finally, I went inside the church and found a candle. I knelt down in front of the altar. I said, ”God, I don’t know how to pray properly. But I am asking you with all my heart to heal my grandpa. Please help him regain his strength and guide us in taking care of him.” After saying my prayer, I returned to the bookstore. I resumed my work, shelving books. Suddenly, I felt a strong urge to go home. It was as if something was pulling me towards the house. I didn’t hear any voice this time. It was just an overwhelming feeling that I needed to go. I locked up the store and rushed home. To my surprise, I found my grandpa sitting in the living room, talking to my sister. He hadn’t been able to leave his bed for months without assistance. My sister told me that he had suddenly felt a surge of energy and was able to stand up and walk. That day marked the beginning of his recovery. He gradually regained his strength and independence. It was a turning point in our lives. We became more grateful for the time we had together. I often thought back to that day in the church. I wondered if my prayer had anything to do with my grandpa’s recovery. I couldn’t be sure, but it definitely changed my perspective on faith and the power of prayer. My grandpa lived for many more years after that incident. He celebrated his ninetieth birthday surrounded by family and friends. We cherished every moment we had with him. That experience happened almost twenty years ago. It remains a vivid memory in my mind. My grandpa passed away a few years later, but his spirit lives on in our hearts. Sometimes, when I’m feeling lost or uncertain, I think back to that day. I remember the power of faith and the miracles it can bring. And I am reminded that we are never truly alone, even when it seems like we are.

**Narrative 9 - Stein**

We moved down to Third and uh Wharton. We had gotten moved but it was like – you remember I told you my father drank but it was still day and after he had gotten in and put the furniture where it was supposed to go my mother left to go to market to get some food to bring into the house. And my father went to take the horses – take the team of horses back. But he didn’t come home. He – uh – I stopped somewhere on – I dunno but he – that’s where – how he – why he wasn’t in the house. And of course I was left there with the kids. Well no sooner did my mother get out of the house – my father went first – then – oh it was such an awful crash came through the window. And I – and I looked and it was a big stone. And then of course they – they – well they stoned the house. And I had sense enough to get the kids into the stairway so that they wouldn’t get hurt by flyin’ gla- glass. And I said to them “Now you stay there. Don’t move ’cause nothing will reach you here. And I’m gonna go and see if I can find mom” – (We call our mother mom.) And they were crying and carryin’ on. I was scared to death I really was frightened out of my wits. And I didn’t know what to do but I remember saying a prayer as I went out the front door because I didn’t know what was gonna hit me when I went out that door. And I ran – I was ten years old at the time this happened – I ran to Fourth street because I knew my mother wa- They had push carts in those days on Fourth street. And it was a Jewish neighborhood and they – they stayed open until – until all hours. Because they would you know however much money they could get they wanted. So uh that’s where she was going to do her shopping. And I finally found my mother. I did find her. And while I was trying to tell her what had happened a policeman went by. And my voice was such that you could hardly make out what I was saying. I was so nervous and – and – my voice was shaking so and he wanted to find out what ha- what was wrong with me. And then when he understood what the situation was he turned to my mother and says “This is a bad neighborhood. It’s Irish.” And he said “Th- they’re known to do things like that Better move out of there.” My mother said “I just moved in how am I gonna move out?” He says “I dunno.” He says “But they don’t want any black people in there.” An’ he didn’t say black ’cause they didn’t use black then. But “they don’t want anybody in there.” So uh she said “Well you’re the law. You’re supposed to protect us.” He says “I can’t do anything with it.” He was Irish himself. “I can’t do anything about it.” So my mother said um “Where is the uh precinct you work from?” And he told her. I forgot now. I was right there with her but I’ve forgotten where he told her. So uh she said “Well if you can’t do anything to help me I’ll go see who – if I can’t find someone else to help me.” Well in those days black people were so cowed by circumstances an’ uniforms an’ – an’ – an’ white people you know they uh many times didn’t assert themselves. But thankfully my mother was not one of those kind. And uh she – well I always thought of her as an educated person which she was because she was the only one I knew who had completed high school. She went to Lackawanna uh high school. And uh this was – let me see what year was this happening – well it must have been nineteen twenty-five so you can see what – what the times were. And we went – she took me and we went to the police station. And they also had police wagons with horses attached to them. Believe it or not in those days. [break in the recording] So my mother said to the captain “What are you going to do about it?” And he says “Well lady there’s nothing we can do about it.” And she says “You mean to tell me that I have to live under those circumstances and there’s nothing that you can do about it?” She says – he says “Well uh uh the only thing I can tell you to do is to move.” He says “Because” – uh he said to me “Did you see anyone?” And I said “No.” He says “Well how can – how can you” – to my mother – “how can you do anything if you don’t know who – who to put the blame on?” An’ he says “I’m sure there was more than uh than one person.” So my mother said “Well I don’t know what I’m going to do.” She says “But one thing I know I’m not going to do is move. Because I have no money to move with.” They took all we had to to pay the rent. In that house you had to pay uh in advance. And she said “If they didn’t want me there they should not have rented the house to me. Now the real estate agent should be accountable.” So anyhow she said to him “Well I know one thing you can do.” And he says “What’s that?” She says “You can take me home.” He said “Take you home?” She said “Yes in the police patrol.” So – I-I guess they figured “Let’s get this lady out of here because she’s talking loud and long.” And they had never come up with anybody like that. So they put us in the police patrol and they took us home. We weren’t far from from – from where it was – maybe Fifth street – from where we had moved. And uh – course with the horses and the police patrol and the clang – they had a bell that clanged. Clang clang clang – you know they told you about the trolley that went “Clang.” Well this police patrol that bell they had it went “Clang clang clang.” And um all the neighbors came running out to see what was happening. And of course they saw the man came around the back – I can r- see it right now – from where he was sitting up front there where the horses came around and opened the door in the back. And they had a long door in the back where you had to come down steps to get out the back of the – of this police patrol. Well we got out of that police patrol – Before the patrol ever left my mother turned and faced all those people that were standing around and she says “Why you’re doing this to me I don’t know.” She says “I know that I am different from you color wise but in every other respect I’m just the same as you are and all I’m trying to do is provide a home for my family.” She told them that they had rented the house she told them how much money she had paid she had told them that was all the money she had. And they had paid that rent for a month. She knew she was going to be there for the month. She did not know beyond the month. Whether they’d have enough mother – money to pay it for the next month. But she knew they were going to be there for for the month. She said “It is winter time and it is cold. And I cannot afford to be buying windows.” “Now” she said “Whoever threw the stones I don’t know. But you can all see what has happened. And now I’m telling you that we’re going to be here for a month. So you might just as well make up your mind to that. If you don’t want me here then you people get together and give me enough money to move somewhere else. because I do not have it.” Well of course you know they didn’t do that. They probably didn’t have any money either. So in the meantime – not in the meantime but during during the period of time that we were there my father became sick. And the neighbors were as nice as anybody could ever have been. When there was trouble they responded just like anyone else. But that was our welcoming to the neighborhood. And it was terrible and it certainly was frightening for me.

##### Narrative 10 - Bear

This is a story about three of my friends that I met in 1949 when I started college. Actually I met them before that, we became friends after we all... went to school at the same place. Previous to that during high school we’d all been high school athletes at different schools, and so we were acquainted. But then after graduation when we all enrolled in school, we found that the four of us were all now attending the same school, and we became quite good friends. I was the kid from the farm, the other three guys all lived in the city. So being big macho men that we all were, they used to like to come out to the farm and hunt, and they’d come out, and help me do chores and things like that. Then we’d go rabbit hunting and squirrel hunting and things of that nature. I never really enjoyed hunting. Uh ... being born and raised on the farm I was used to the outdoors, wasn’t all that exciting to me. But these guys got a big kick out of it, so I’d go along just to be one of the group. Things went on, we did this for several years, they were always coming out to the farm, and hunting. After we’d been acquainted for several years, one of them got the idea they’d like to go bear hunting up in Canada. Now that didn’t really appeal to me, but I’d always been one of the group, and I couldn’t find any real reason not to go, so I left them talk me into it, wasn’t too hepped up on this at all. I don’t care anything really much about hunting period, let alone bear hunting. Be about my luck the bear would wind up hunting me. But as I said, I left them talk me into it. So we took an airplane out of Fort Wayne, and we flew way up into Canada some place, and we landed on a lake, and then we rented canoes, and paddled for another ... day and a half it seemed to me, ’till we got way up in the north woods. Then after we ... went as far as we could in the canoes, then we had to backpack for another ... five hundred miles I thought, ’till we got to this cabin that they had rented way up there in the north woods. And after I got there, I was even more apprehensive than I had been even before we started, ’cause I didn’t really need any part of that. That was pretty spooky looking territory, let me tell you. So we got up there, and got set up in the cabin, and ... got our groceries stored and everything. And after we got to discussing it those guys weren’t any more hot about going out in those woods and looking for a bear than I was. We sat around there for three or four days, played cards, and ate, and slept, and we just couldn’t ... no one was in the mood to go out and hunt bear ’cause that’s just a plain old spooky looking place. We never ventured outside at night, we stayed right there in the old cabin. Well after we’d been there for three or four days, we got to talking it over, and somebody said ’Hey, if we don’t go out and hunt some bear ... we’ve got to find a bear to take back home with us, or we’re really going to get a bad time from the rest of the people, cause too many people know we’d gone bear hunting, and if we come home skunked with no bear they’re really going to give us a bad time.’ Soo ... no one wanted to go out, so we all decided that we’d cut the cards. Whoever got the high card ... would go out and get a bear, and the rest of them would skin him butcher him and pack him back down, so we could take him home with us. So you know who YOU KNOW WHO got the high card, the guy that didn’t even want to be there in the first place. But I had agreed to play the game ... So ... I took the old gun, and I go out bear hunting. I didn’t like this at all. I’m walking out there in the woods for hours it seems like, and I just wasn’t seeing any bears or anything, and finally I heard a noise, and I turned around, and there was the biggest old bear I’d ever seen in my life, I’d never even seen a PICTURE of one THAT big. I whipped up the gun, and pulled the trigger, and nothing happened. I’d forgot to LOAD that turkey. Well he had ... he just had no desires to have me in his territory, and he made for me. Well there was nothing for me to do but run, and I turned around, I ran as hard as I could go, and I thought I used to be pretty fast, but that old bear, man he was gaining, he was just right on my heels ... And when I got within sight of that cabin I started yelling ’OPEN THE DOOR, OPEN THE DOOR!’ Man I was whipping down there just as hard as I could go, and that old bear right on my tail, and they opened the door, and I got right to the cabin door, I made a quick turn to the left, and that old bear went right on in. I just reached back, and pulled the door shut, and said ’THERE HE IS FELLOWS, YOU SKIN HIM, I’LL GO GET ANOTHER ONE!’ Now all this happened thirty years ago, and all my buddies agreed ... that I lived up to my commitment. But can you BELIEVE, they haven’t asked me to go hunting one time since that day.

##### Narrative 11 - Costa

My daughter died. It’ll be twenty-eight years this month. The thirtieth of this month, yeah. She died at Methodist Hospital. She had an operation for appendicitis. It was late Saturday afternoon when they operated, very late. Sunday morning, my oldest daughter, Victoria, went to the hospital to see how she was. She was still under ether. Back then, they used a lot of ether. There was a chair there. They were just starting to get people out of bed, you know. So, Victoria saw the chair, and she said to the nurse, “What’s this chair doing here?” The nurse said, “Well, we’ve got to get her out of bed.” She said, “What are you talking about? She’s still under ether.” “She’s too sick.” But the nurse said, “Well, that’s the doctor’s orders.” So, they went to get her out of bed, and she passed out, and they had to put her back in bed. See, here, she never – I don’t know if they knew or what, but I blame them for the blood clot she got, taking her out of bed. So, when she was walking around to come home after ten days, I was waiting for the call from the hospital. I didn’t have a phone then. The lady from the store who had a phone called me, “Mrs. Costa,” at aquarter to five at night. “Mrs. Costa, they just called you from the hospital. Go Pick Marie up. She’s discharged.” I had all the clothes laid out on the table. And Rita was – I was cooking, I said, “Rita, finish the cooking.” Daddy will be home soon.” He was working down in the yard. I said, “And put a big pot of coffee on,” because she had been wishing for coffee. And you know, every morning, that first cup of coffee, I offered it to her. When I get up in the morning, the first cup is hers. Since she’s gone, I never forget that. So I said, “Put a pot of coffee on, and send for some cake from the bakery.” I’m going to get Marie; they called me.” “All right, mother, go ahead,” she said, “I’ll finish up.” And I went myself. You know, I had the coat on my arm. She was operated on in March – No, April! So that was the thirtieth. She was operated – ten days before, so that would be the twentieth. The twentieth of April, right? It was kind of chilly. Oh, and I had everything in a bag, and I had the coat on my arm and her dress hanging on my arm. She saw me from the windows, from Wolf Street. She said, “My mother’s just coming.” She was with the girls, saying goodbye to everyone – you know how it is. They told me on the phone, it would be ten dollars more for her board. And to make sure I brought her girdle to put on. I said, “All right, I’ll be right over.” And I went. But when I got there, the nurse said to me, “Sit down, Mrs. Costa, sit here for a while.” So I sat down, and I was praying for another lady in the hospital that had an operation for her gall bladder. She lived near my sister, and she had ten children. They had said she was in very bad shape. I prayed, “Oh dear God, don’t take that mother away from her children.” I was praying for her, you know. Then a little nurse’s aide went to the closet and got some blankets. I started getting the chills, and I was thinking about it, when the aide said to the nurse, “Oh, she’s going into a cold sweat now.” The nurse hung up the phone and came to me. She said, “Mrs. Costa, has your daughter ever had a fainting spell?” “Oh my God!” I said, “Don’t tell me you’re running for my daughter!” “Yes,” she said, “come on in.” So, I went into the room. And my daughter was on the bed with her bedroom slippers and her housecoat on. And the beads of sweat – honest to God, not to exaggerate, they were that big. It came – just poured from her – I said, “What did you do, kill my daughter? You killed her! You killed her!” That’s what I kept yelling. And the doctor rushed in, see, they were trying to get the doctor, you know. She was a lady doctor. Dr. Schwartz actually did the operation, but she was his assistant, Dr. Montique. She was a lady doctor. So, she came in and she said – I said, “You killed my daughter – what did you do to her?” She said, “We don’t know what happened, Mrs. Costa.” She took me away from the bed. The nurse said to me, “Talk to her.” I said, “Talk to her? My daughter’s dying, what am I supposed to tell her?” And I was screaming. My hair was all pulled out. I went hysterical, you know what I mean? She was only eighteen years old. Beautiful girl, you can see from her picture. And just as I turned my back, my daughter passed away. She was getting ready to go home. I had the clothes and everything ready. My husband was waiting for her. He came home, went upstairs to shave and wash, then sat on the step, waiting. “When is the mother coming?” The hospital kept calling. The people in the office didn’t know what had happened yet. They kept calling the store, trying to reach us. They asked, “When is the mother coming to pick up Marie? She’s discharged.” And Rita said “That’s strange, the mother went to the hospital. She should be there.” So they came back to the hospital to look for us. Rita said, “Gee, that’s strange,” she said, “Mother must’ve gotten really worked up about Marie.” You know, I’ve always had a bad heart. “Mother must’ve gotten so upset about Marie, she probably made herself sick,” Rita thought. So she came over with my son-in-law, in the car. And I was in the main hallway, at the office. I was all pulled apart. One doctor wanted to give me a shot. I said, “Get out of here, I’ll kick you,” I said. “You killed my daughter, now you want to kill me?” Another nurse came over. See, they all knew me. I had three operations in no time, not even a year. And I knew all the nurses. “Mrs. Costa, please, take –” “Get out!” I said, “Don’t you dare come near me.” I was so hysterical. I was banging my head against the wall and everything. They had to grab me. Then they brought me to the office, see. When Rita came in and saw me like that, she asked, “Mother, what happened?” I said, “We lost Marie. Marie died.” Well, that’s this one. This is a picture of Rita. She went down like lightning. Dropped to the floor, and that’s a marble floor. She went down like lightning. And the back of her leg, it felt just like a pole. Hard like a pole, the back of her leg. And that girl is suffering. Thirty – no, twenty-eight years since her sister died? When she gets that pain, it’s like she has phlebitis from it. She suffers – seven, eight, nine weeks at a time. She can’t walk, she goes through such pain since then. And how did they figure how Marie died? The girl who was walking with Marie, told the doctor that Marie was saying goodbye to Arlene. And all Marie said to that girl was, “Oh, I’ve got a pain in my leg and I can’t see.” And then Marie collapsed. Later, they said it was a blood clot. I said, “Don’t you dare touch my daughter. I’ll burn this hospital down! I don’t care who’s in it.” I said, “Don’t you dare touch my daughter. You want to find out what she died from.” But if you touch my daughter, I’ll kill you.” I wouldn’t let them touch her. So when I got home – they took me home. I was screaming in the car. I couldn’t get out, you know, I couldn’t – I was screaming! Everybody came out, coming out of their doors because they could hear the screams. My husband was sitting on the step. He asked, “What’s the matter? What happened to you?” Well, my hair was all pulled, and my face – I was a mess. I didn’t know what I had done to myself. I said, “Mike, we lost Marie. Marie died.” It was just a shock. My husband had a heart attack. Yes, he had a heart attack. Then my son, Michael, yeah. That night. Right there, my Michael came, and my Michael collapsed. He had a heart attack too, no kidding. It was all – my two sisters were here, waiting until about half-past four. They waited because they knew she was coming home that day, waiting for the call. My younger sister had brought an orange for Marie, and I had never seen an orange like it. It was a big orange, like that. She said, “Mary, look, when they call you, when you pick Marie up, let us know, and we’ll come over.” I said, “All right.” So, I got home and called everybody, told them what happened. I called my brother-in-law. He was an undertaker. My sister’s husband – he’s passed away now too. God rest his soul. Maybe you know him... So they were waiting for my call, you know, but instead, I sent my son James, he was little then. I said, “Go tell Aunt Millie and Aunt Jenny.” They had cleaned the pavement, and done the cement work, and they were cleaning the pavement. They said, “Here comes little Jamie,” and now they said, “Maybe he’s come to tell us Marie’s home.” But when he got there, the poor kid’s eyes were all red. They said, “James, what’s the matter, honey? Why are you crying?” “Aunt Jenny, Aunt Millie, Marie died,” he said. Well, my sisters and my mother, you know, they were all alive. It was a shock to everybody. That was a shock that – The neighborhood – Annie at the store always says, “Mrs. Costa,” every time I go in there, she reminds me, “I just picture Marie standing at that step, looking over here.” She used to stand at that step. She was a real quiet girl, pleasant, didn’t talk much, but she was so good, I can’t even tell you. That’s all. So that’s what happened.

##### Narrative 12 - Do Something

About a month ago see we were going to a church league softball game... They’d had the games all scheduled for the diamond at Homestead High School. You know where that’s at? Well we’re going up Twenty-four, and getting ready to turn there, at Ranch Eggs, and I was slowing down, got my turn signal on, and as I was slowing down, there’s this guy sitting over here to the right, coming on to Twenty-four. Looked like he’s about in his middle fifties. And he starts creeping out onto Twenty-four and he’s blocking off the lane, and he’s heading for the same spot that I’m going. You know how you sit there and wait for the traffic to get by? Right there in the median? This guy starts, pulls out in the lane, I thought ”you jerk”... but I hurried up and got in there ahead of him. And he sits there and waits on. Mean he’s got Twenty-four blocked. He’s sitting there right in the middle of the highway. Got it blocked. So we went on across as soon as traffic cleared, and we’re headed up there towards that diamond, and it’s about ... maybe mile, two miles... north of Twenty-four on Aboite Center, and this guy’s following us see, as we’re going up there this little hill right there. At Ranch Eggs. We’re going up this hill, and this guy’s right on my tail. And Lisa was with me, and she said ”That guy is right on your tail!” I looked in the mirror and sure enough he’s right up there practically bumper to bumper, and I’m trying to keep an eye on him, make sure he doesn’t slam into me or anything. He starts weaving back and forth, couldn’t keep it in one lane. Really ...bad news. And all the time this is going on... I’m thinking how drunk driving is the number one killer of kids and all this business. How it’s everybody’s responsibility. So I was trying to make up my mind what to do.

I was pretty sure he was drunk... at least he appeared that way... so I figured that when we get up to this stop sign I'm going to go back and find out what his problem is, 'cause I'm thinking he's drunk, and I know I oughta do something about it, but at the same time if he's sick, like maybe he's having a heart attack or something, you know. You gotta do something. I'd really feel bad if I read the papers the next day that the guy, some guy died with a heart attack and there I was thinking he was drunk. And I didn't really want to get involved to be honest with you. But I had made up my mind that I was going to, so we pulled up to the stop at this sign, and right across the road stopped a sheriff's car. So I motion for him to come over, and they whip across the road, and I got out the car, walked over there, and said to this deputy. This guy behind me is either sick or he's drunk, but he's got a problem. He can't keep his car on one side of the road And I said ”He's got a definite problem..” So they started down there. And as soon as he sees me get out of the car and walk over there to the police car, the guy stops way far away from the intersection. He stops, and he throws his car into reverse, and starts backing up. When the cops went down there to check him out, he starts backing up going backwards down that road. Pretty soon they catch up with him, and he starts forward again, and they make a U-turn in the road and start following him, and he's just driving real slow and careful. Ha ha it's pretty comical... I don't know if they ever stopped him or not.

Among the twelve narratives investigated in this study, three pairs of narratives share underlying narrative templates (schissel-v1-pool and schissel-v2-lake, triplett-v1-rookie and triplett-v2-catlady, and hester-v1-park and hester-v2-church). They were constructed to control the influence of shared narrative structure to understand narrative memory in ***Georgiou et al. (2025)***. For most participants in the dataset, they completed one free-recall task based on one narrative without exposure to other narratives sharing the same underlying template. Future studies using the dataset ***(Georgiou et al., 2025)*** could select one narrative from each template-sharing pair for a better control for their influence.

Sensitivity analyses on the main results in the study were done by removing one narrative from each pair. These analyses focused on six key findings: semantic distance of clauses in narrative and recalls, salience of PCA-aligned clauses, nonsignificant recall rate of the temporal non-gist with the gist, chunk size, proportion of extraction-only and chunked recall clauses, and increased chunking heterogeneity with narrative length. We did not conduct additional sensitivity analyses on several other findings because they either exhibited small variability and consistent trends across narratives or showed consistency with previous findings in the field. Such results include the the dimensionality characterization of compression phenomenon, recall rate of noun and verb phrases, salience of gist over non-gist clauses. The sensitivity analysis results are presented below.

#### 4.1 Sensitivity Analyses

Narrative 3, 5 and 7 were removed from the dataset in the following sensitivity test. ***Figure S30*** demonstrates the robustness of the findings regarding the semantic distance of clauses in narrative and recalls ***Figure S30A***, nonsignificant recall rate of the temporal non-gist with the gist ***Figure S30C***, chunk size ***Figure S30E***, proportion of extraction-only and chunked recall clauses ***Figure S30F***, and increased chunking heterogeneity with narrative length ***Figure S30D***. The salience of PCA-aligned clauses in ***Figure S30B*** was not statistically significant. However, the trend remained consistent with the main-text findings, with a higher recall rate of 44.5% for the aligned clauses compared with 33.0% for the not aligned clauses. The difference in results may be attributed to the three narratives that contributed substantially to the overall statistical effect. This suggests that the preferential retention of PCA-aligned clauses is sensitive to specific narratives and that the ability of PCA alignment to identify salient clauses varies across narratives, consistent with the variability observed in ***Supplementary Result 2.4***.

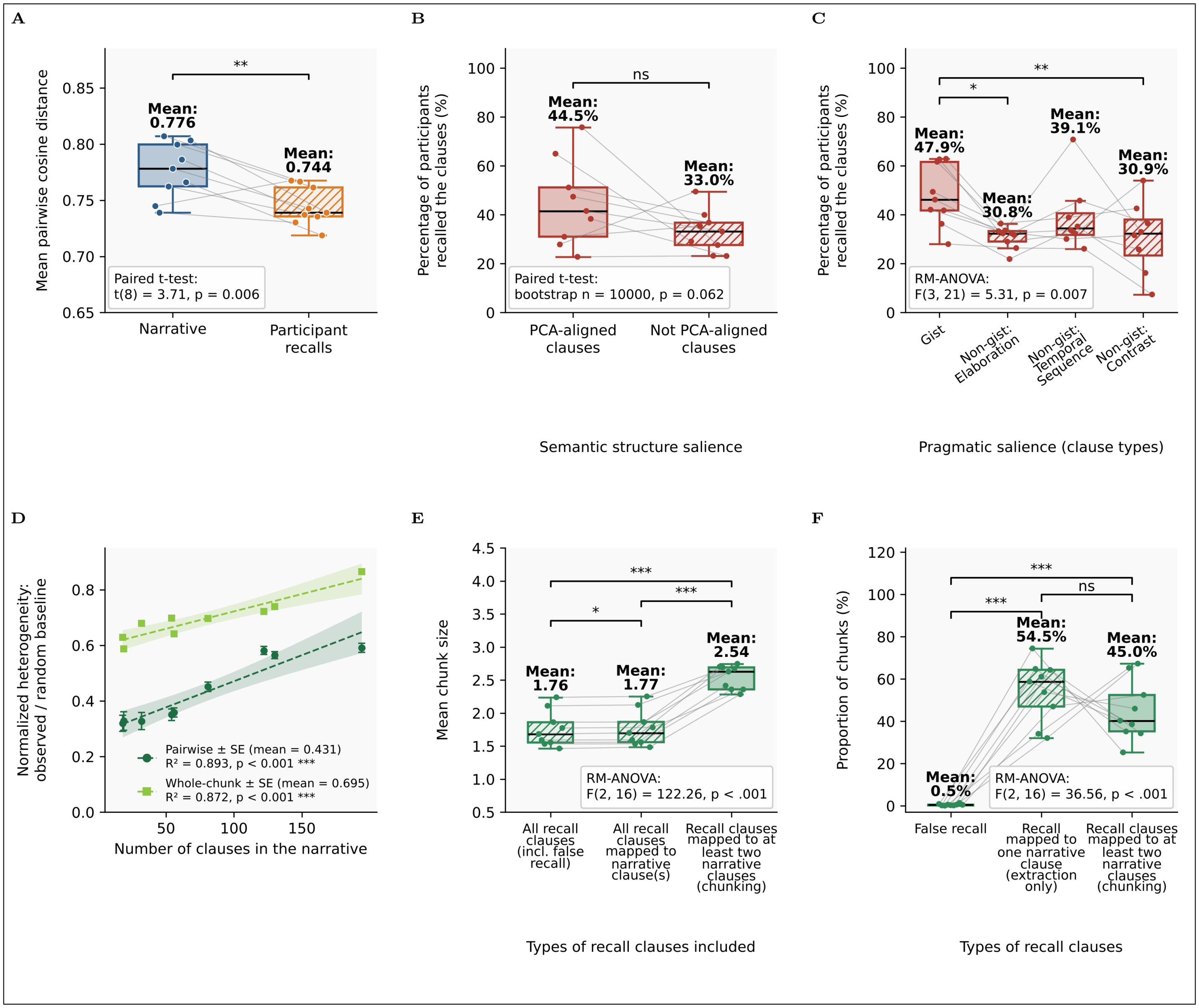


**Figure S30: Sensitivity test for six major results in the study.** Five of the six results remained statistically significant, consistent with the main-text findings. One result did not retain statistical significance, but still show the trend.
